# Deep learning enables resolution-enhanced protein MAS NMR

**DOI:** 10.64898/2026.12.15.774220

**Authors:** Federico Napoli, Agnes Eck, Nadav Bojan Sellam, Guido Pintacuda, Alex M. Bronstein, Ben P. Tatman, Paul Schanda

## Abstract

The success of Nuclear Magnetic Resonance (NMR) spectroscopy for studying molecular structure, dynamics and interactions hinges on the ability to resolve the signals of individual atoms. In Magic-Angle Spinning (MAS) protein NMR, ^1^H detection improves sensitivity over the traditional ^13^C detection, but the broad ^1^H linewidths represent a significant challenge for resolution. Very high MAS frequencies (*≥*100 kHz) enhance resolution, but can only be performed with very small sample amounts, which leads to a large sensitivity penalty. In this work, we demonstrate that a Convolutional Neural Network (CNN) is able to generate high-resolution spectra, reminiscent of those acquired at very high MAS frequency, from spectra collected at two lower MAS frequencies, which can be achieved with larger sample amounts and, thus, high sensitivity. Experimentally determined MAS-dependencies of linewidths shed light on different contributions to linewidths, and serves as a basis for training the CNN. Applications to several protonated and deuterated proteins up to 39 kDa in monomer size show large gains in sensitivity and spectral resolution and delineate the applicability of the approach.

## Introduction

Biomolecular Nuclear Magnetic Resonance (NMR) spectroscopy affords detailed site-specific insights into the local structure and dynamics of biomolecules at hundreds of individual atomic positions. This approach elucidates critical phenomena such as protein–ligand interactions and the dynamic interconversion between conformational states. Magic-Angle Spinning (MAS) solid-state NMR presents intrinsic advantages over solution-state NMR ^1^: unlike in solution, where spectral linewidths increase with molecular size due to slower tumbling, MAS NMR linewidths remain independent of molecular dimensions. This characteristic enables the investigation of large biomolecular assemblies that are intractable in solution. Furthermore, the absence of overall molecular tumbling in the solid state enhances the ability to probe intramolecular dynamics. ^2^ The continuous advancement of MAS NMR methodologies – spanning sample preparation, experimental techniques, and computational analyses – has been pivotal in realizing this potential.

NMR experiments involving macromolecules typically encounter two primary challenges: spectral resolution and detection sensitivity. Experiments tailored for optimal sensitivity typically observe the nuclei with the highest gyromagnetic ratio, which explains why the majority of solution-state biomolecular NMR experiments rely on ^1^H detection. However, in MAS NMR, the large gyromagnetic ratio of ^1^H nuclei also broadens their resonances, thereby limiting the applicability of ^1^H-detected MAS NMR experiments. Consequently, methods that improve ^1^H resolution are essential for advancing the field.

Strategies for reducing ^1^H linewidths in MAS NMR include (i) protein deuteration – which chemically attenuates strong dipolar couplings to ^1^H spins – and (ii) the use of very fast MAS spinning. These approaches are frequently combined ^3–5^. While increasing the MAS frequency reduces ^1^H linewidths, even the highest currently achievable MAS frequencies (e.g., approximately 160 kHz with a commercial Bruker 0.4 mm probe ^6,7^) remain insufficient to eliminate the line broadening that comes from the presence of dipolar couplings. For instance, ^1^H linewidths at amide sites in protonated proteins (55-120 Hz ^7^) are substantially broader than those observed for small-to-medium-sized proteins in solution. It is estimated that, even in deuterated samples, MAS frequencies of at least 200-300 kHz would be required to attain the “natural” linewidth, i.e., the width dictated solely by sample inhomogeneity and local dynamics ^7–9^. Increasing the MAS frequency introduces a critical practical limitation: faster spinning necessitates smaller rotors, which drastically reduces sample volume and sensitivity. For instance, compared to a 1.9 mm rotor (42 kHz maximum MAS frequency), 1.3 mm (67 kHz), 0.7 mm (111 kHz), and 0.4 mm (160 kHz) rotors accommodate approximately 4×, 17×, and 85 ×less sample, respectively ^4,7^. The reduced sample volume in a 0.4 mm rotor, relative to a 1.3 mm rotor, translates to one order-of-magnitude increase in measurement time ^7^. This trade-off between ^1^H resolution and sensitivity poses a major obstacle for studying large biomolecules, where sensitivity is already limited. Helium-driven 0.38 mm rotors ^10^ reach considerably higher MAS frequency, but come with additional technical challenges and costs.

Given that current approaches only partly overcome this ^1^H linewidth problem, post-acquisition computational approaches offer promising avenues for high-resolution ^1^H MAS NMR. One direction is to explicitly measure coherence life times in an independent experiment and subsequently use this information to sharpen the lines by a deconvolution approach. ^11,12^ A different direction is to leverage Machine Learning (ML) methods. Notable applications of ML in magnetic resonance include the analysis of EPR DEER data ^13^, reconstruction of non-uniformly sampled spectra ^14^, spectral peak detection ^15,16^, NMR crystallography ^17^, and of course chemical-shift prediction ^18–20^ (reviewed in ^21^). Deep neural networks have been shown powerful for converting complex inputs, such as NMR spectra complicated by coupling multiplets, to high-resolution outputs devoid of those complex structures. The performance of neural networks for processing NMR data improves when multiple spectra are provided which may vary by a parameter that encodes additional spin-system information. In this way, even complex spectra that are almost uninterpretable for a human may be perfectly suitable as inputs for ML algorithms. ^22–24^ The MAS-frequency dependence of linewidths is such a case, where a parametric dependency of lineshapes can be exploited for ML-assisted resolution enhancement. Although predicting linewidths from first principles remains challenging ^9^, empirically determined MAS-dependencies of linewidths can be used to train neural networks that predict spectra in which the MAS-dependent part is largely reduced, thereby approaching effectively “infinite” MAS frequency. This idea has been elegantly demonstrated by the Emsley group and applied to organic solids, first in 1D ^1^H spectra ^25,26^, and later in ^1^H–^1^H correlation spectroscopy ^27^, but not to more complex and larger (bio-)molecules.

Here, we introduce an approach that uses two or more spectra acquired at different MAS frequencies with a Convolutional Neural Network (CNN) for enhancing resolution and sensitivity in protein MAS NMR spectra. Grounded in detailed experimental measurements of ^1^H and ^15^N linewidths as a function of MAS frequency for several proteins, we established realistic distributions of MAS-dependent linewidths. Site-specific differences of these slopes across the protein show that both dipolar-coupling networks and dynamics contribute to the linewidths in different parts of the protein. Based on these MAS dependencies, we trained CNNs for the reconstruction of ^1^H-^15^N spectra of deuterated and protonated proteins. The lineshapes of our target spectra consider a realistic approximation of expected behavior for linewidths at very fast spinning, with the goal to avoid processing artifacts encountered with apodisation-based “over-processing”. Rather than aiming for infinite resolution, our network is trained to reduce linewidths while preserving information stored within lineshapes otherwise distorted by e.g. application of apodization functions. The network turns a pair of spectra at either intermediate (38.5-55.6 kHz) or intermediate-to-high (55.6-100 kHz) MAS frequencies into a spectrum corresponding to very high (experimentally currently not achievable) MAS frequency. Our method provides a way to access higher resolution without the need for the very high MAS frequency that can only be achieved with smaller rotors and the sensitivity penalty. We investigated the potential and limitations, as well as the usefulness of more than two spectra with applications to a range of proteins from 8 to 39 kDa.

## Results

### Compiling a comprehensive set of experimental MAS-dependent linewidths

The total linewidth of a MAS NMR signal, Δ^*tot*^, is composed of two parts: a contribution that arises from sample heterogeneity and disorder (inhomogeneous linewidth, Δ^*inhom*^), and a part that stems from spin interactions with its molecular environment (homogeneous linewidth Δ^*hom*^; see section S1 in the Supporting Information for a more detailed discussion and Figure S1 that shows the contributions of dynamics). While the former does not depend on the sample-spinning frequency, interactions resulting in homogeneous line broadening are scaled down by MAS. Approaches using ever higher MAS frequency, as well as the ML-based method presented in this manuscript, attempt to minimize linewidths by exploiting this MAS dependency. Although Δ^*hom*^ is the result of the molecular structure and dynamics, predicting linewidths from first principles remains challenging. ^9^ The hypothesis underlying this work is that the MAS-dependency of linewidths can be learned in order to generate spectra that are largely devoid of the line broadening resulting from incomplete averaging. Training a neural network for this task requires the availability of large training datasets of MAS-dependent spectra. As it is practically impossible to record MAS-dependent spectra for hundreds or thousands of proteins, generating such spectra synthetically is a useful and commonly employed route in magnetic resonance. ^13–16,21,28^ To be applicable to MAS-dependent spectra, it is crucial to obtain a realistic model of the MAS dependency. Previous studies have reported values of Δ^*hom*^ (^1^H^N^) at various MAS frequencies but values for Δ^*tot*^ are sparse ^4,6,7,29,30^. We aimed to establish a more systematic dataset of Δ^*hom*^ (^1^H^N^, ^15^N) and Δ^*tot*^ as a function of the MAS frequency, using three proteins – both in protonated and deuterated forms – in H_2_O-based buffer: *Homo sapiens* ubiquitin (8.6 kDa) in crystalline form, *Ignicoccus islandicus* malate dehydrogenase (MalDH, 4 ×33.5 kDa) in sedimented form, and *Pyrococcus horikoshii* TET2 (12× 39 kDa), precipitated using 2-methyl-2,4-pentanediol. We recorded two-dimensional cross-polarization (CP) based ^1^H-^15^N spectra from 20 kHz to 100 kHz and quantified linewidths Δ^*tot*^ at various MAS frequencies (Figure 1a,b).

**Fig. 1.**
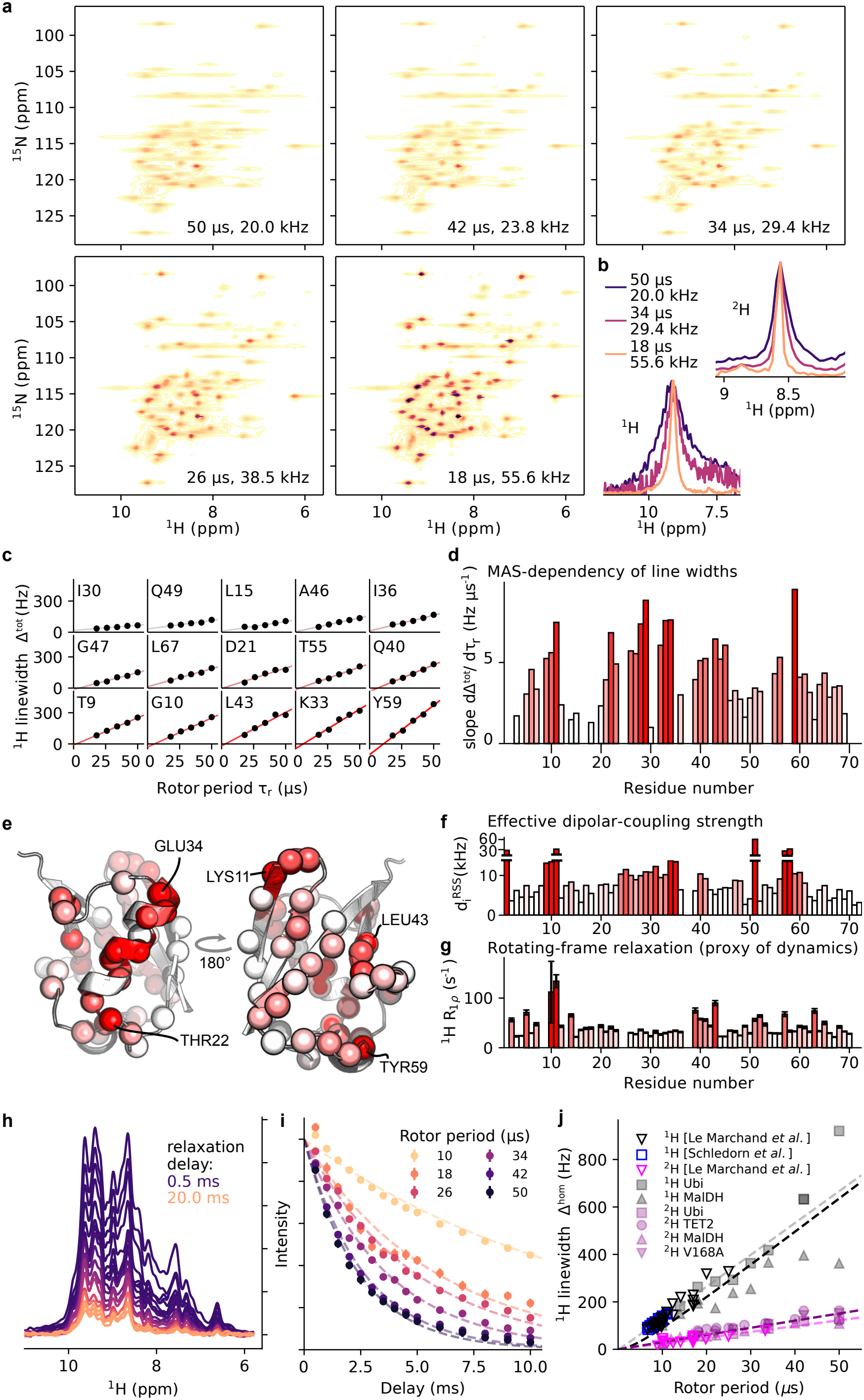
Establishing MAS-dependency of linewidths in deuterated and protonated proteins. (a) ^1^H-^15^N CP spectra of crystalline deuterated ubiquitin at 20.0-55.6 kHz MAS. Spectrum intensities are normalized by the experimental time. Linearly spaced contour levels are plotted identically through the series. (b) One-dimensional ^1^H traces of peaks from spectra of deuterated (top, panel a) and protonated (bottom, Figure S15) ubiquitin. To highlight the differences in linewidths, peaks are scaled to the same maximal height. (c) Total ^1^H linewidths (Δ^*tot*^) for selected residues in ubiquitin as a function of the rotor period, extracted from ^1^H-^15^N CP spectra (panel a), in order of increasing slope. (d) Slopes of linewidths, dΔ^*tot*^*/*d*τ*_*r*_, for amide sites in ubiquitin, color-coded by the value of the slope. (e) Plot of the slopes dΔ^*tot*^*/*d*τ*_*r*_ from panel d on the structure. (f) Effective strength of ^1^H-^1^H dipolar couplings per amide site. (g) ^1^H *R*_1*ρ*_ relaxation rate constants ^31^. See Figure S2 for details and additional data. (h) Example of a bulk ^1^H *T*_2_’ relaxation measurement as a 1D series. (i) ^1^H *T*_2_’ relaxation decays as a function of the MAS rotor period. (j) Homogeneous linewidths data, from literature (Le Marchand *et al*. ^4^, Schledorn *et al*. ^30^) and from this study, against MAS rotor periods, for deuterated (magenta, purple) and protonated (black, blue, grey) proteins. The collected data set comprises linewidth data of the following proteins: microcrystalline GB1, microcrystalline SOD, AP205 coat protein, outer-membrane AlkL in a lipid bilayer, microcrystalline ubiquitin ^4,29,32–36^, Cp149 viral capsid in its assembly, Rpo4/7 complex, HET-s amyloid fibrils ^30^, TET2 in a MPD-precipitated form, MalDH in sedimented form, a V168A mutant of MalDH in a sedimented form. Fitted is Equation 1, and fitted parameters are found in Table S2.

A first interesting conclusion from these data is that the slopes of the ^1^H linewidths (Δ^*tot*^) as a function of the rotor period (*τ*_*r*_ = 1*/ν*_*r*_) display a spread of about one order of magnitude across the amide sites (Figure 1c,d). Residues with similar behavior appear to cluster in the structure (Figure 1e), and the comparison of these slopes to ^1^H and ^15^N transverse relaxation data and structure-derived parameters points to two reasons for stronger MAS dependency: residues with more MAS-dependent linewidths either have a more dense network of dipolar couplings, or are located in a part of the structure that undergoes dynamics on hundreds of ns to tens of µs time scales (Figure 1f,g; see section S2 for a more detailed discussion, and Figure S2 for comparisons to additional observables of dynamics). The spread of slopes found experimentally within one protein needs to be considered when generating realistic synthetic spectra.

We additionally quantified homogeneous linewidths Δ^*hom*^ from measurements of the apparent coherence decay time constant (^1^H and ^15^N 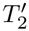; see Figure 1h,i and Supplementary Figures S3-S8 for the individual data sets, and the Methods section for details). Together with other data reported previously ^4,29,30,32–36^, this dataset of 11 proteins shows a similar MAS-dependency of homogeneous linewidths (Figure 1j). This similarity is remarkable, given that the proteins have various sample states (crystalline, sedimented, naturally forming large assemblies or fibrils, proteins in lipid vesicles), and were measured by different laboratories and hardware. Collectively, these measurements established a firm ground for building a pipeline to generate realistic MAS-dependent spectra, as required for training a deep neural network, with parameters rooted in observations on multiple proteins.

### Modeling the MAS dependencies of linewidths to generate synthetic spectra

To implement the generation of MAS-dependent spectra, assumptions on the functional dependency are required (discussed elsewhere ^4,37^). In the following, we briefly outline the main principles underlying our model; a more comprehensive view of our approach is presented in section S1 in the Supporting Information. We assume that the lineshapes arise due to three factors:

i. heterogeneity, such as sample heterogeneity, anisotropic bulk magnetic susceptibility ^38^ and *B*_0_ field inhomogeneity, which give rise to a MAS independent lineshape, commonly modeled as Gaussian;
ii. molecular dynamics which, depending on the timescale of motion, may give rise to a MAS independent, or inverse quadratic dependent, Lorentzian lineshape;
iii. anisotropic interactions averaged by MAS, with a Lorentzian lineshape with inverse linear and quadratic terms.

The total lineshape is then a convolution of these, being a Voigt lineshape. We modeled the functional form of the MAS-dependent lineshapes to capture these three contributions, as detailed in the Supporting Information (see Equation S2). The model captures the MAS dependency with a linear and a quadratic term (see Equation S1), and the inhomogeneous contribution as a Gaussian linewidth that remains even at very high MAS frequency. The resulting equation

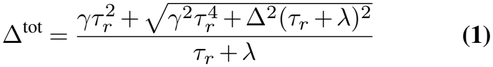

comprises three parameters: *λ*, determining the point at which the MAS dependency goes from being inverse linear to inverse quadratic; *γ*, determining the “amount” of MAS-dependent broadening; and Δ, relating to the linewidth at very high MAS frequency; the latter comprises inhomogeneity and dynamics (see section S1 for more details). The effects of varying *γ, λ* and Δ are presented in Figure 2a.

**Fig. 2.**
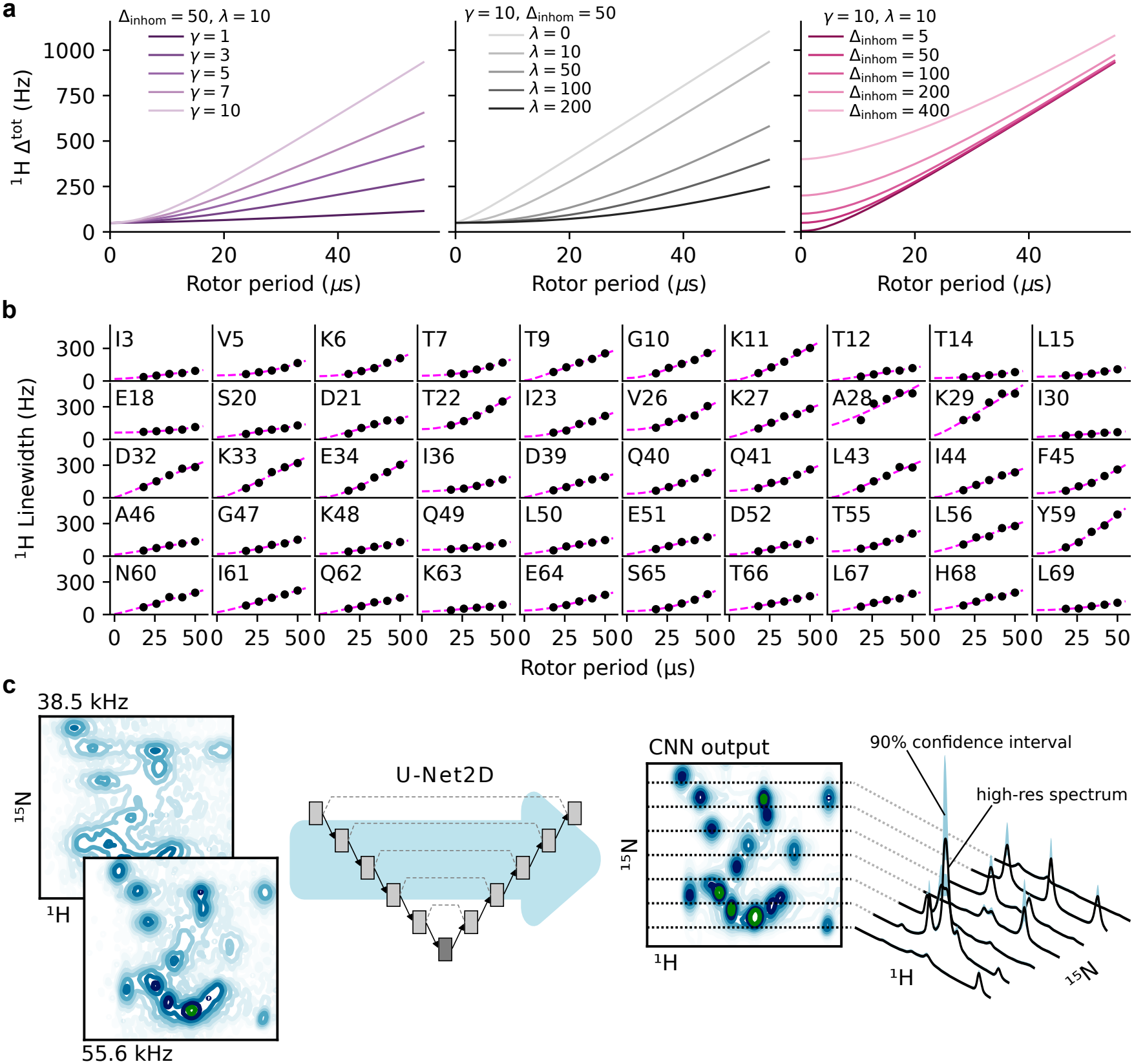
Modeling the MAS dependency with *γ, λ* and Δ. (a) Effects of varying *γ* (left), *λ* (center) and Δ (right) on the MAS dependency of ^1^H linewidths (Equation 1). (b) Fits of Equation 1 to the MAS-dependent linewiths of fifty residues from deuterated ubiquitin (spectra are shown in Figure 1a). (c) Usage of the CNN: two experimental spectra recorded at different MAS (e.g., 38.5 and 55.6 kHz) are provided as inputs. The network outputs a high resolution spectrum, together with upper- and lower-bound maps which define a nominal 90% pixelwise prediction interval.

We fitted Equation 1 to the MAS-dependent ^1^H and ^15^N linewidths across five proteins (deuterated MalDH_V168A_, ubiquitin, and TET2; protonated MalDH and ubiquitin) to obtain the distributions of *λ, γ* and Δ values. As discussed in more detail in section S3 and Figures S9 and S10, we found that particularly *λ* and *γ* are partially correlated, and that there is also a slight correlation between linewidths of ^1^H and ^15^N. Thus, we determined joint distributions from which parameters for the spectra generation were drawn (see section S3 for details).

The homogeneous linewidths Δ^hom^ are expected to show the same MAS dependency as the Δ^*tot*^ (without the inhomogeneous contribution); reassuringly, this is the case: when fitting Equation 1 with Δ set to zero (Figure 1j and Table S2), the obtained parameters *γ* and *λ* are in good agreement with those obtained from the fits of Δ^tot^ (Figure 2b; note that Δ^hom^ was determined only for the bulk of the amides).

We generated synthetic spectra at different MAS frequencies, using for each peak a MAS-dependent lineshape (comprising Gaussian and Lorentzian contributions), including artifacts such as *T*_1_-noise, residual water signal, and Gaussian background noise, as described in the Methods and Supporting Information.

### Design of the convolutional neural network for reconstructing spectra from MAS-dependencies

The machine-learning architecture we chose is a two-dimensional U-Net ^39^, a convolutional neural network designed for image segmentation and commonly used in medical imaging and computer vision. It consists of a contracting path (encoder) that compresses the spectrum and extracts features, followed by an expanding path (decoder) that up-samples and produces a segmentation map. A key feature is that it comprises “skip connections” between encoder and decoder layers. These connections preserve high-resolution spatial information from the encoder and pass it directly to the decoder, which improves segmentation accuracy. We trained several networks, each using a pair of input spectra at different MAS frequencies (see Table 1). We name these different models CLARE (Computational Learning Assisted Resolution Enhancement). The trained network produces a reconstructed high-resolution spectrum as well as two spectra corresponding to the upper and lower bounds of intensity which define a nominal 90% pixelwise prediction interval of the spectrum (Figure 2c, and Methods section). It is noteworthy that while the range of parameters to generate the MAS dependencies was inspired by the experimental study of MAS dependencies (*vide supra*), the CNN has never “seen” any experimental spectrum; moreover, when determining the parameter distributions, data from some proteins that were then used as test cases (TET2, MalDH) were held out (see Methods). No structural knowledge is used at any stage.

**Table 1.** List of CLARE models trained in this work. The networks for protonated and deuterated samples differ in the MAS dependency parameters that were used to generate the spectra, where the parameters are from the joint six-dimensional distributions discussed in section S3 and Figure S9. For each set of synthetic spectra used during training, a random set of 60 to 250 peak positions (based on BMRB statistics) is chosen in the ^1^H, ^15^N frequency space. For each peak in the input spectra, an MAS-dependent linewidth is determined using values of *γ, λ* and Δ drawn from the joint distributions (section S3 and Figures S9 and S10). The input spectra are complemented by a target spectrum, which corresponds to *τ*_*r*_ =0.

|  |  | MAS frequency [kHz] |  |  |  |  |  |  |  |  |
|  |  | 20.0 | 23.8 | 29.4 | 38.5 | 55.6 | 62.5 | 71.4 | 83.3 | 100.0 |
|  |  | rotor period *τ<sub>r</sub>* [µs] |  |  |  |  |  |  |  |  |
| CNN name | Labeling | 50 | 42 | 34 | 26 | 18 | 16 | 14 | 12 | 10 |
|---|---|---|---|---|---|---|---|---|---|---|
| CLARE_D_20-55kHz | Deuterated | • | • | • | • | • |  |  |  |  |
| CLARE_D_38+55kHz | Deuterated |  |  |  | • | • |  |  |  |  |
| CLARE_H_20-55kHz | Protonated | • | • | • | • | • |  |  |  |  |
| CLARE_H_38+55kHz | Protonated |  |  |  | • | • |  |  |  |  |
| CLARE_H_55-100kHz | Protonated |  |  |  |  | • | • | • | • | • |
| CLARE_H_55+100kHz | Protonated |  |  |  |  | • |  |  |  | • |
| CLARE_H_83+100kHz | Protonated |  |  |  |  |  |  |  | • | • |

### Performance of the ML model for deuterated proteins

We investigated the capabilities of the approach with experimental spectra of crystalline ubiquitin (8 kDa), sedimented malate dehydrogenase (33 kDa) and nanocrystalline tetrahedral aminopeptidase TET2 (39 kDa), focusing first on deuterated samples. Figure 3 shows the case of deuterated TET2, a significant challenge for resolution, with its 353 residues per monomer (some solvent-inaccessible sites are not observable ^40,41^). As expected, the improvements of linewidths from the CNN-reconstructed spectrum are particularly large in the ^1^H dimension, where the average linewidths for the analyzed peaks decrease from 50.7± 16.7 Hz at the highest measured MAS frequency (55.6 kHz) to 34.1 ±9.8 Hz (Figure 3). Similar improvements were observed for ubiquitin, where linewidths reduced from 59.6 ±17.2 Hz to 36.3 ±8.6 Hz (Figure S11). Aggregated linewidths for ^1^H and ^15^N for the network inputs and outputs across proteins are collected in Tables S3 and S4.

**Fig. 3.**
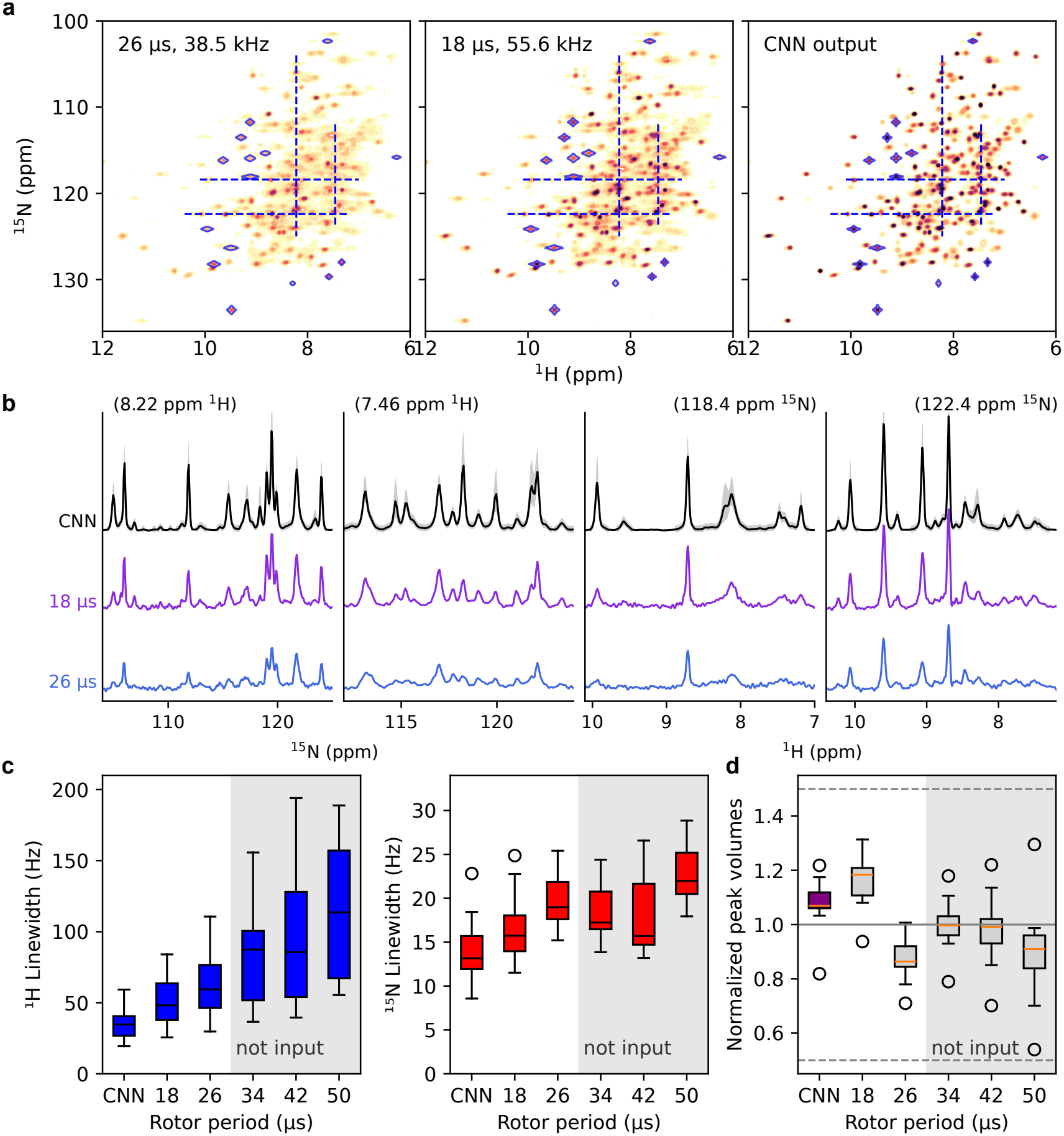
Application to the deuterated 12*×* 39 kDa large TET2 shows that the network achieves substantial resolution improvement while maintaining realistic peak volumes. (a) ^1^H-^15^N CP spectra of deuterated TET2 at 38.5 and 55.6 kHz MAS (inputs) and the CNN output. Spectrum intensities are normalized by the experimental time. Intensity of the CNN output is scaled by the longest experimental acquisition time. Contour levels are plotted identically through the series. Volumes and linewidths were extracted for peaks highlighted in blue. (b) ^1^H and ^15^N one-dimensional traces corresponding to the blue dashed slices from panel a. (c) Distribution of the ^1^H (blue, left) and ^15^N (red, right) linewidths of peaks from spectra measured at 20, 23.8, 29.4, 38.5 and 55.6 kHz, as well as from the CNN output. (d) Distribution of the peak volumes at 20, 23.8, 29.4, 38.5 and 55.6 kHz, as well as from the CNN output. Peak volumes of the CNN output spectra fall within the experimental fluctuation caused by differences in CP efficiencies. Volumes were normalized per peak, based on the average through the experimental series. In panels (c,d) the box extends from the first to the third quartile. A line is reported for the median. Whiskers extend to the farthest linewidths within 1.5 times the inter-quartile range. Fliers outside these ranges are shown as circles.

Peak integrals often contain important information, and the ability to correctly reproduce them is therefore an important property of any reconstruction method. We first investigated how well the peak integrals are conserved in the experimental spectra from 20 to 55.6 kHz: for the three proteins tested, we found that the integrals are conserved to within ca. 20% in the spectra recorded from 20 kHz to 55.6 kHz MAS frequency (TET2: 13.8 ±5.4%; ubiquitin: 16.7± 3.9%; MalDH: 19.9± 3.3%). The observed variability between these experiments is expected, because the transfer efficiencies of the CP steps are not equal at different MAS frequencies ^42^. Reassuringly, the integral obtained from the CNN-reconstructed spectrum is in good agreement with the peak integrals in the experimental spectra (Figures 3d, S11a, S12e).

To further evaluate the network performance, we compared a reconstructed spectrum of deuterated ubiquitin (from experimental inputs at 38.5 and 55.6 kHz) with the one obtained at 100 kHz MAS in a 0.7 mm rotor (Figure S11b-d). The peak positions in the CNN-reconstructed and the 100 kHz spectra are in excellent agreement, and, most importantly, the CNN-reconstructed spectrum has sharper linewidths, in addition to higher sensitivity deriving from the larger rotor (1.3 mm) used for the inputs.

In an additional test case, the deuterated 33.5 kDa protein MalDH (V168A mutant), the CNN-reconstructed spectrum shows similar improvements, with ^1^H linewidths decreasing from 76.7± 25.3 Hz at 55.6 kHz to 46.1 ±9.5 Hz (Figure S12). We sought to establish how well the peak positions in the reconstructed spectrum match ground truth. Given that 2D spectra of such large proteins tend to be crowded, we used the resolving power of the C*α* frequency in a 3D hCANH correlation spectrum to identify the amide peak positions. The comparison of these peak positions with the CNN-reconstructed spectrum shows overall good agreement (Figure S12b), although in the most crowded regions there is still considerable overlap that the CNN was not able to resolve.

A fourth test case was the deuterated dimeric *S. aureus* SodM protein harboring a Mn^3+^ center. We recorded experiments at 55.6 kHz and 38.5 kHz, for 2 hours each, spending minimal time (30 minutes in total) for changing the MAS frequency and temperature of the cooling gas and a rapid CP optimisation, before launching the second experiment, demonstrating that this 2-spectra acquisition does not need extensive optimisation of each experiment. Additionally, we recorded a 3D hCANH experiment, which is the most straightforward way to observe and resolve the expected peaks. Figure 4 shows a zoom onto several crowded regions of the hNH spectrum, processed with the CLARE_D_38+55kHz network, compared to the input spectrum (without apodisation function) and a projection through a 3D hCANH spectrum. The CNN-predicted spectrum shows strongly reduced linewidths compared to the input, allowing to more clearly identify and resolve signals that are distinct in the 3D experiment but heavily overlapped and/or very weak in the input spectrum. Naturally, the CNN-processed spectrum does not provide the resolution gain that the additional C^*α*^ dimension provides in the most crowded region, but the latter requires ^13^C labeling and longer experimental time.

**Fig. 4.**
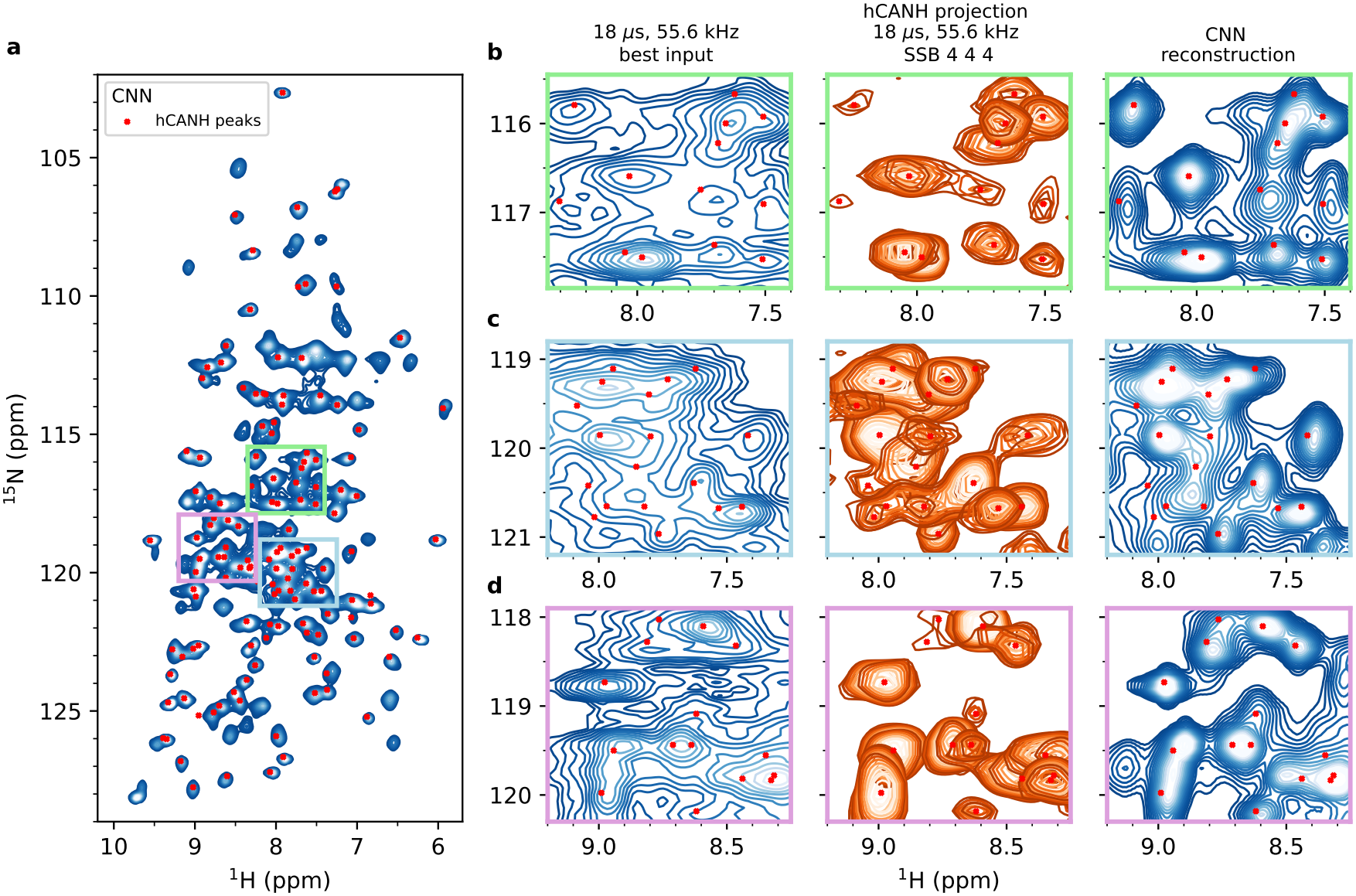
Application of the CLARE_D_38+55kHz model to deuterated *S. aureus* SodM (Mn^3+^) and comparison to peaks picked from a 3D hCANH. (a) Model reconstruction. (b-d) Zoomed-in views of three crowded regions, each shown for three different spectra: (left to right) the best input (55.6 kHz), the hCANH projection (55.6 kHz, processed with QSINE apodisation function (SSB=4 in all three dimensions)), and the model reconstruction. Input and reconstruction are plotted with the same contour levels. As the hCANH is a projection of a 3D spectrum, it had to be plotted with different contour levels. Red markers indicate peaks picked from the 3D hCANH spectrum. A full overview of all three spectra as well as comparison to processing with different apodisation functions is shown in Figure S13.

Collectively, the application to four deuterated proteins shows that our CNN with spectra at 38.5 and 55.6 kHz produces spectra of superior quality than 100 kHz spectra, while retaining peak positions and integrals accurately.

### Resolution enhancement for fully protonated proteins from *<*56 kHz MAS, and the limits of the approach

We next investigated the performance of the network to reconstruct spectra of protonated proteins. These are considerably more challenging, because the linewidths are hundreds of Hz at 55.6 kHz and below (Figure S14, S15, and Table S3). Visual inspection of the spectra at 38.5 kHz hardly allows distinguishing peaks, even in the small protein ubiquitin (Figure S15). This raises the question if the intermediate-MAS spectra actually contribute useful information. To investigate this question we explored different cases of protonated proteins to identify the limits of the approach.

Figure 5 shows the performance of our CNN with spectra recorded at 38.5 and 55.6 kHz for the 33.5 kDa protein MalDH (panel a) and the 8 kDa ubiquitin (panel b); displayed are the experimental spectra at the highest MAS frequency used for the reconstruction (55.6 kHz), the reconstructed spectrum, and the 100 kHz spectra of these proteins (not used for the reconstruction). The CNN-reconstructed spectra display substantial resolution enhancements. Proton linewidths drop from 186.4 ±37.2 Hz and 236.7± 53.5 Hz at 55.6 kHz MAS to 59.6 ±13.3 Hz and 92.1 ±18.4 Hz in the CNN spectra of MalDH and ubiquitin, respectively (Figures S14b, S15b). The one-dimensional slices at three different ^1^H and ^15^N coordinates demonstrate how the output of the CNN is superior to the 100 kHz spectrum in terms of resolution (Figure 5a,b).

**Fig. 5.**
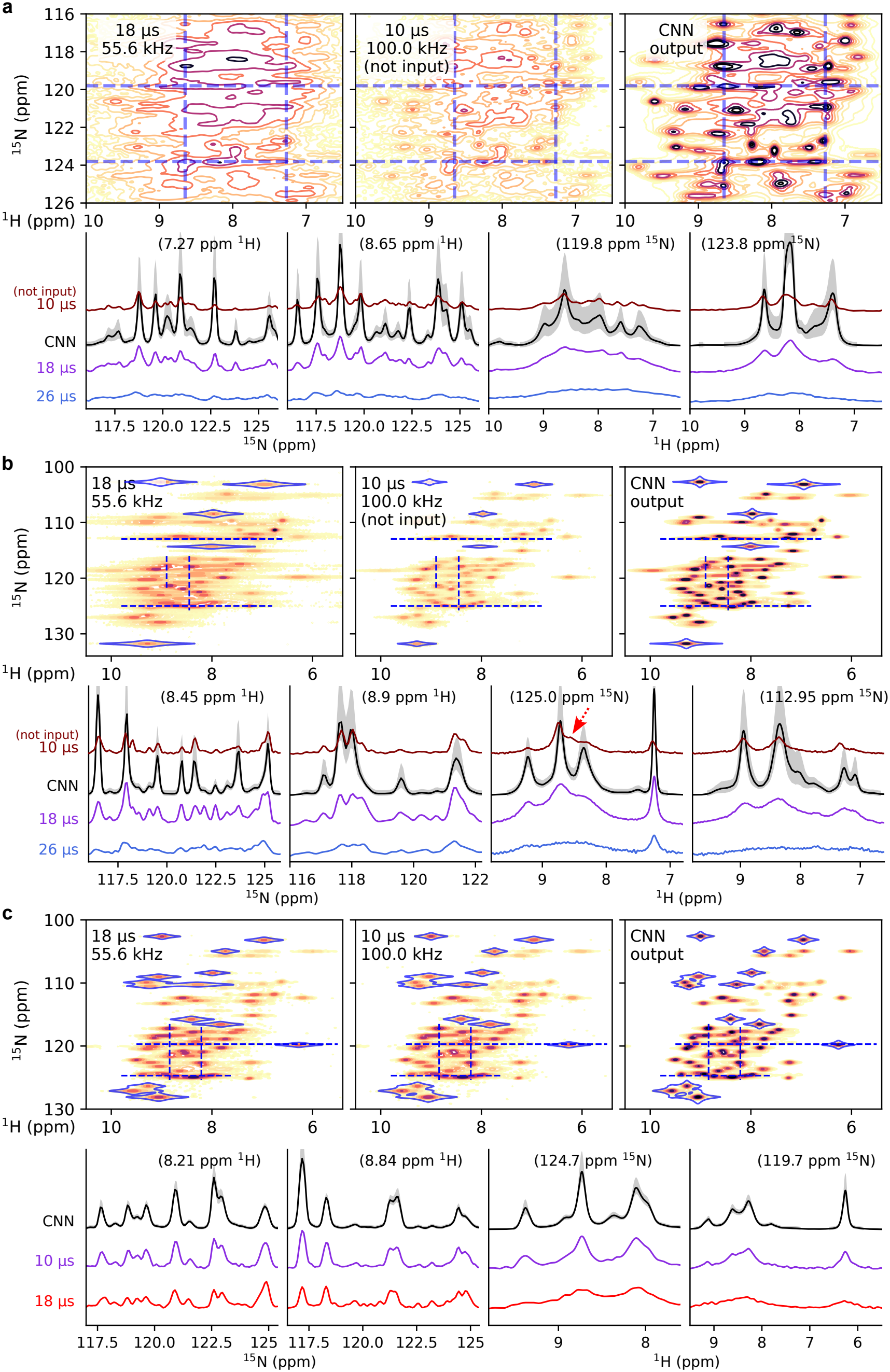
Application to fully protonated proteins. (a,b) Top: ^1^H-^15^N CP spectra at 55.6 kHz (highest MAS input, together with 38.5 kHz)), 100 kHz (provided as a comparison, but not used as an input) and the CNN output. Panel (a) is a highly crowded spectra region for *I. isl*. MalDH (33.5 kDa). Panel (b) is the full spectrum of ubiquitin. Bottom: 1D slices extracted at the frequencies indicated by the blue dashed lines. The red arrow highlights the missing GLN31 peak in the CNN reconstruction. (C) Top: ^1^H-^15^N CP ubiquitin spectra at 55.6 and 100 kHz (MAS inputs), and the CNN output. Bottom: 1D slices extracted at the blue dashed lines.

We evaluated the ability of the network to retrieve and sharpen all the peaks of ubiquitin. As a “ground truth”, we utilized the 61 backbone residue peaks that could be assigned in a 100 kHz spectrum, which was not used as an input to the network (Figure S16). Two peaks, those of GLN31 and ASP32, could not be reconstructed by the network. Interestingly, the two residues are consecutive, suggesting that this region might be broadened by dynamics and relaxation in the inputs to the network. We also observed a limitation in the quality of separation for peaks that are aligned in the ^1^H dimension, and close in the ^15^N dimension. In the reconstructed spectrum they resulted in a single elongated peak, while two separate ones could be identified in the 100 kHz spectrum. This is the case for THR12 and LYS29.

Particularly the case of MalDH (310 residues per monomer), in the most crowded regions highlighted in Figure 5a, also shows the limits of the method: the one-dimensional traces show that in the crowded parts the uncertainty, estimated by our model, is sizable compared to the signal intensity. It is remarkable that the spectrum, by visual comparison to the 100 kHz spectrum, still retrieves the peak positions faithfully; however, the uncertainty estimate indicates that this large protonated protein at MAS frequencies of 38.5 and 55.6 kHz, is a case where the data is not sufficient for a reliable reconstruction.

### Pushing the limits of resolution of protonated proteins using spectra at 55.6 and 100 kHz MAS

To further explore the performance of our approach for protonated proteins, we investigated the use of spectra collected at MAS frequencies of 55.6 and 100 kHz MAS using 0.7 mm rotors.

A separate network, trained with the set of parameters used before, but for *τ*_*r*_=18 and 10 µs, produces excellent spectra of ubiquitin (Figure 5c and S17). Its linewidths – of the order of 85 Hz (^1^H) and 20 Hz (^15^N) – are much sharper than in the experimental 100 kHz spectra (almost 2-fold for ^1^H). The linewidths are similar to those obtained from the independent 38.5 and 55.6 kHz data set of ubiquitin discussed above (Tables S3 and S4). These findings show that while a network using lower-MAS series can effectively sharpen the peaks, its uncertainties are very large; using higher-MAS series largely improves the network’s confidence, also in the most crowded part of the ubiquitin spectrum. This finding reflects the fact that this 55.6 and 100 kHz network uses information closer to the extrapolation limit of “infinite” MAS.

We sought to understand how the CNN performs with spectra in this MAS range (here: 60 and 110 kHz), by comparison to an experimental 160 kHz spectrum, using crystalline GB1 as a test case and the CLARE_H_55+100kHz model; this model was trained with 55.6 and 100 kHz data, sufficiently close to the ones of the input spectra. Figures 6 and S18 show the linewidths of all observed peaks (total 42 peaks). As expected, the ^1^H linewidths obtained from the CNN spectrum are overall significantly narrower than those of the 160 kHz spectrum, while ^15^N linewidths hardly differ across the four spectra. The latter finding reflects that unlike ^1^H, only moderate MAS frequencies are required to suppress higher-order broadening terms for low-*γ* nuclei. This analysis indicates that the spectra obtained by applying the CNN to data obtained at MAS frequencies achievable with 0.7 mm rotors are on par with or better than those obtained at the highest frequencies available to 0.4 mm rotors. Given that the detection sensitivity of 0.7 mm rotors is estimated to be close to three times that of 0.4 mm rotors (Figure S12 of ref. ^7^), a substantial sensitivity advantage can be expected even when accounting for the acquisition of two input spectra (a nominal factor of approximately two for the same total experimental time).

**Fig. 6.**
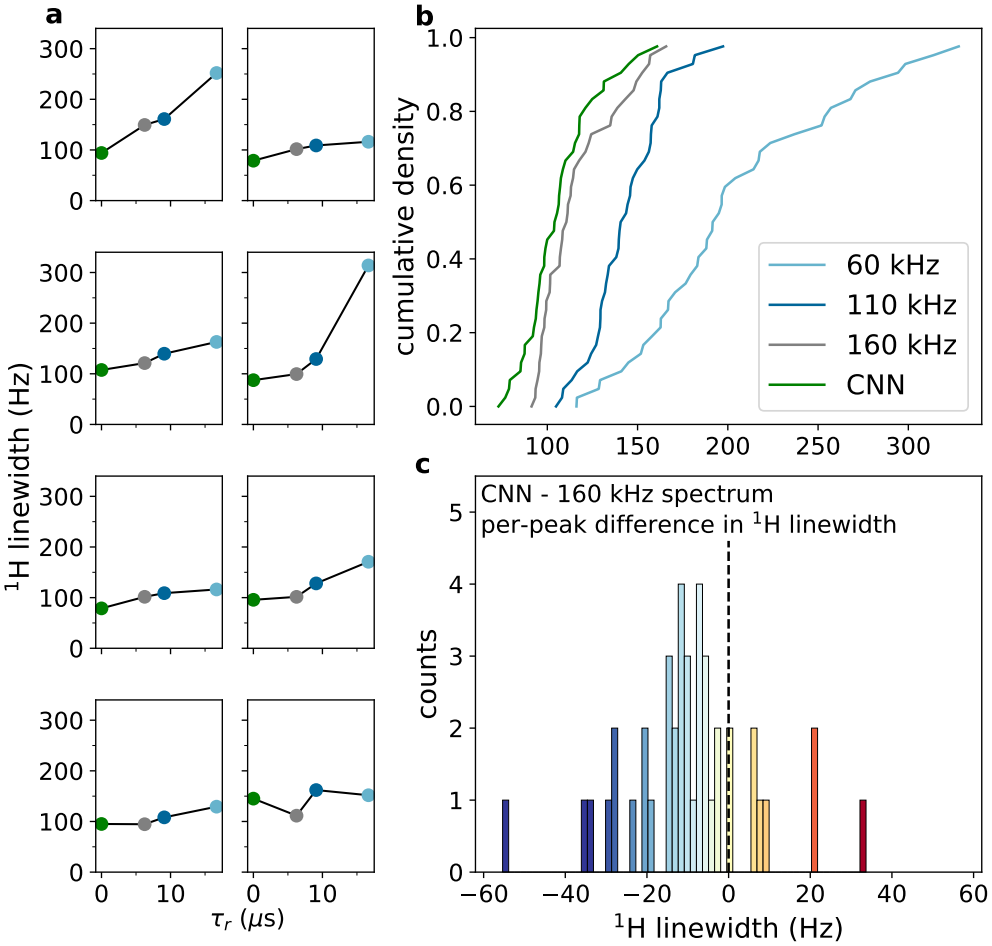
Linewidths in protonated GB1 measured at 60, 110 and 160 kHz, as well as in the CNN-processed spectrum (CLARE_H_55+100kHz) using the 60 and 110 kHz data sets as inputs. (a) Examples of ^1^H linewidths ordered by difference in linewidth between the 160 kHz spectrum and the CNN reconstruction. Curves for all 42 analysed peaks, as well as the 2D spectra, are shown in Figure S18. (b) Linewidths across all analysed peaks from the 4 different spectra, showing that the CNN – using the 60 and 110 kHz data – generates, overall, narrower lines than the 160 kHz spectrum. (c) Histogram of the differences in linewidths between the CNN and the 160 kHz spectra, showing that for most peaks the CNN reduces linewidths more than what is achieved by increasing the MAS frequency to 160 kHz.

### Using more MAS frequencies yields only modest improvements

We also investigated whether the use of five input spectra instead of two would improve the performance of the network. To do so we used synthetic spectra, and compared the fitted linewidths of the target (here corresponding to a “ground truth” value) versus the predicted spectra, when either five or two spectra were provided as inputs. For the two networks utilizing intermediate-MAS inputs (38.5 and 55.6 kHz), we complemented these with three spectra at 20.0, 23.8 and 29.4 kHz (so that the five inputs are equally spaced by 8 µs in their rotor period *τ*_*r*_). For the network using 55.6 and 100 kHz, we added 62.5, 71.4 and 83.3 kHz (forming a 2-µs grid in *τ*_*r*_). We additionally trained a two-spectra network that would take 83.3 and 100 kHz as inputs. Results are presented in Figure S19 and Table S7. We found that the networks utilizing five inputs performed overall better, but the improvement (2.2-11% decrease in target-prediction deviations) was not sufficient to justify the much larger experimental effort required to acquire three additional spectra (indicatively 2.5× longer acquisition, and time needed to reach the extra spinning frequencies and constant temperature).

Similarly, using synthetic spectra we investigated whether it is better to use a pair of spectra that are separated further in MAS frequency – but of which the lower-MAS spectrum is necessarily of lower quality – or rather use spectra that are both at higher MAS frequency, i.e., more similar but both better resolved. We found that the network using 55.6 and 100 kHz (protonated proteins) performed better than the one taking the input spectra at the highest MAS frequencies (83.3 and 100 kHz). This finding suggests that a larger separation in *τ*_*r*_ is beneficial to correctly estimate linewidth behaviour in the “infinite” limit (Figure S19). However, similar analyses with spectra in the low-MAS range (20 to 55.6 kHz, deuterated proteins) show that the wider-spaced set (20 and 55.6 kHz) performs worse than the higher-MAS set (38.5 and 55.6 kHz), reflecting the fact that the information contributed by the poorly resolved 20 kHz spectrum is low (data not shown).

## Discussion

MAS NMR linewidths are inherently independent of molecular weight, making the technique uniquely suited for studying large proteins. However, homogeneous broadening – particularly for ^1^H resonances – often poses a significant challenge, which remains only partially addressed by hardware or advanced isotope labeling. Notably, the sensitivity loss associated with increasingly rapid MAS spinning remains a critical obstacle.

The ML-based approach we propose here goes a different route to boost resolution and sensitivity by exploiting information contained in the MAS dependency. We have shown that linewidths can be largely reduced, generally leading to better separation of signals. Using larger rotors (i.e., lower MAS frequency) brings the sought sensitivity gain, even considering the additional experimental time required for recording two spectra.

Our analysis has also pointed out the limitations of the approach: in highly crowded spectra, and/or when using only spectra collected at moderate MAS frequency (e.g., 20 to 40 kHz for protonated proteins), the reconstructed peaks may not faithfully report the actual peak positions. We interpret that this occurs whenever the input spectra do not contain any information on the presence of separate signals (including no distinct MAS-dependencies of overlapping peaks). Our approach includes an estimation of uncertainty, which may help in these cases as a useful guide when interpreting particularly crowded regions.

Several extensions of our approach can be envisaged. A first obvious route is to apply it to other types of correlation spectra, such as ^1^H-^13^C spectra of aliphatic or aromatic sites. Such spectra also suffer from the presence of homonuclear ^13^C-^13^C *J*-couplings which lead to splittings in the ^13^C dimension. Although not done in this study, our networks may be trained for “virtual homonuclear decoupling” with input spectra containing homonuclear couplings, in order to remove these couplings ^24^.

The approach proposed herein could also be extended to three- or four-dimensional correlation experiments, which are crucial for resonance assignment, such as backbone or side chain H-N-C or H-C-C correlation spectra. Just like the ^15^N nucleus investigated here, the heteronuclei monitored in the indirect dimensions of such experiments (e.g. C_*α*_ or C’) have long coherence life times even at slow MAS, and therefore such experiments (e.g. hCANH, hCONH) could be recorded over a large range of MAS frequencies and subjected to the treatment proposed here, either plane by plane (using the approach presented here) or in a single step for the entire 3D spectrum.

Overall, our work leverages deep learning to enhance MAS NMR spectra, by exploiting the dependence of lineshapes on a parameter under the experimentalist’s control, such as the MAS frequency. More generally, other parametric dependencies may also be exploited to this end. For example, the dependence of lineshapes on the spinning angle, or the application of recoupling/partial decoupling sequences may allow encoding the interactions of a spin with its environment, and, therefore, be an alternative way to sharpen lines by effectively removing the effects of spin interactions using machine learning. Approaches like the one here increase the versatility of MAS as the enhanced sensitivity and resolution open new challenging applications.

## Methods

### Protein production

All protein samples were produced by bacterial over-expression in M9 minimal media supplemented with 1 g L^−1 15^NH_4_Cl and 2 g L^−1^ glucose for suitable labeling. For optimal cell growth, the D_2_O content in deuterated culture was increased stepwise (from 0 to 50 to 100%).

#### Ubiquitin

Human ubiquitin (UniProt accession number P0CG48) was expressed, purified, and crystallized using 2-methyl-2,4-pentane-diol (MPD) as previously described ^43,44^. Micro crystals were transferred into 1.3 mm and 0.7 mm rotors (Bruker), using in–house built ultracentrifuge devices (Beckman SW32 rotor, 20000 rpm, overnight).

#### MalDH

*Ignicoccus islandicus* MalDH (UniProt accession number A0A0U3FQH7) and its mutants were expressed and purified as previously described for the wild-type sequence ^44–46^. The wild type and single mutant V168A were expressed in deuterated form, while the triple mutant R92A-H178A-T230A was expressed as fully protonated. (Note that the spectra of these forms differ, which is inconsequential here because we did not merge or jointly use any data from these different samples.) 1.3 mm and 0.7 mm rotors were filled by ultracentrifugation and sedimentation of the protein solutions without any crystallization agent.

#### TET2

*Pyrococcus horikoshii* TET2 (UniProt accession number O59196) was produced in deuterated form, purified and crystallized with MPD as previously described ^40^. Nanocrystalline precipitates were filled in a 1.3 mm rotor by ultracentrifugation.

#### S. aureus SodM

The plasmid for producing *Staphylococcus aureus* SodM (UniProt accession number Q2G261) was a gift from Kevin Waldron, and its expression, purification and crystallisation conditions are described elsewhere ^47^. To exchange the metal from Fe to Mn, the protein was unfolded in urea and refolded, followed by oxidation using KMnO_4_ to generate the Mn^3+^ form.

#### GB1

Uniformly ^13^C,^15^N-labeled GB1 (T2Q mutant) was expressed in 2x M9 minimal medium and purified as previously described ^48^. Following dialysis against 50 mM sodium phosphate buffer, the protein was concentrated to approximately 25 mg/mL and microcrystallized by stepwise addition of a mixture of 2-methyl-2,4-pentanediol (MPD) and isopropanol, following the same reference. The microcrystals were packed into a 0.4 mm MAS rotor using the centrifugal packing tools previously described ^7^.

### NMR spectroscopy

All MAS NMR spectra were recorded on Bruker Avance NEO spectrometers operating at a Larmor frequency of 700 MHz, with two exceptions: (i) the relaxation data of TET2 ^2^H^12^C^15^N (DN, Figure S3) and MalDH ^2^H^13^C^15^N (DCN, 1.3 mm rotor, Figure S4), were recorded on a Bruker Avance 800 MHz spectrometer. (ii) The spectra of GB1 were recorded on a Bruker Avance NEO spectrometer operating at a ^1^H Larmor frequency of 1 GHz.

The probes used in this study were either Bruker 1.3 mm ^1^H, ^13^C, ^15^N probes (700 and 800 MHz) or a 0.7 mm ^1^H, ^13^C, ^15^N probe (700 MHz), or a 0.4 mm ^1^H, ^13^C, ^15^N MAS probe (1 GHz Larmor frequency). Typical 90° pulses had a duration of 2.3-2.5 µs (^1^H), 2.4 µs (^13^C), and 5.5-6.5 µs (^15^N). All other acquisition parameters are listed in Table S6.

#### Magic-angle setting

Prior to the measurements, the angle was optimized. Under conditions where coherence decay was sufficiently slow (high MAS and/or deuteration), we found it convenient to use a refocused INEPT transfer, which allows determining the residual dipolar H-N coupling that would result from a mis-setting of the angle (see pulse sequence in Figure S20a). In brief, at the magic angle, the dipolar H-N coupling is averaged to zero to first order, and the transfer in an INEPT experiment is solely due to the *J* coupling, resulting in a modulation of the transfer with sin *πJt*, where *J* is the value of the *J* coupling (92 Hz). Because the *J* coupling strength of amide moieties is quite uniform (*J*≈ 92 Hz), this results in a well-defined zero-crossing at Δ_2_=5.4 ms. Off the magic angle, the dipolar coupling is only scaled down but not averaged entirely, and the residual dipolar coupling shifts the zero crossing from this value. We adjusted the angle such that the zero crossing was found at Δ_2_=5.4 ms. This approach typically was successful for deuterated samples at MAS frequencies of 29 kHz and above, or protonated samples at 100 kHz, while for other conditions rapid coherence decay lead to low sensitivity. We used KBr for adjusting the angle in these cases. For the measurements of GB1, the angle was optimized by maximizing the T_2_’ of the bulk amide proton signal, as previously described ^4^.

#### ^1^H decoupling

Heteronuclear decoupling in solid-state NMR is challenging because both magic-angle spinning (MAS) and radio-frequency (RF) irradiation are time-dependent processes. The interplay between these time dependencies can inadvertently recouple anisotropic interactions, necessitating careful optimization of decoupling conditions for each MAS frequency ^49^. We systematically evaluated two decoupling schemes, SW_*f*_-TPPM ^50^ and SPINAL-64, across a range of MAS frequencies. Our findings align with expectations ^51,52^: low-power SW_*f*_-TPPM (*ν*_*RF*_ ≤ 15 kHz) yielded best results at higher MAS frequencies (38-100 kHz), while high-power SPINAL-64 or SW_*f*_-TPPM decoupling (*ν*_*RF*_ ≤ 120 kHz) proved most effective at lower MAS frequencies (*ν*_*r*_ ≤ 25 kHz). In the intermediate MAS regime neither low-power nor high-power decoupling achieved optimal efficiency, which we ascribe to resonance conditions of *ν*_*RF*_ and *ν*_*r*_. Exceeding the *ν*_*RF*_ = 3*ν*_*r*_ resonance condition would require prohibitively high power, which would likely cause probe damage for the extended ^15^N evolution times used here. As a result, the reduced decoupling efficiency in this intermediate regime led to detectably broader ^15^N linewidths, observed mostly at approximately 30-35 kHz in some of the data sets shown in Figures S3 to S8.

### Evaluation of experimental MAS dependencies

All the analysis and plotting of NMR data through this work were carried out in Python3^53^, using the nmrglue ^54^, Matplotlib ^55^ and SciPy ^56^ packages.

#### Relaxation-based measurement of homogeneous linewidths

The homogeneous contribution to the linewidth, Δ^*hom*^ was determined with experiments that quantify the decay time constant 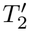 of the bulk amide signal as a function of a delay. The pulse sequences are shown in Figure S20c,d. The amide region of 1D hnH spectra (Figure S3-S8) was integrated and plotted against increasing relaxation delays. Noise was estimated as the standard deviation of signal in regions without any peak, and the uncertainty of the integrals was calculated from the intensity-based noise level times the number of points in the integrated region (note that a more appropriate estimate would be obtained by multiplying by the square root of the number of points instead). Mono-exponential decays were fitted to determine 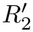 relaxation rates. Homogeneous linewidths were determined as 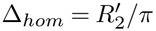.

#### Linewidths extraction

For the experimental determination of Δ^*tot*^, we recorded a two-dimensional cross-polarization-based out-and-back hNH experiment (Figure S20b). The 2D hNH spectra were Fourier-transformed without applying any further processing (window functions, etc). Initial peak-picking was performed in CcpNmrAnalysis Version 3^57^. Peaks were then fitted using the Python package nmrglue ^54^ choosing Lorentzian lineshapes, to determine linewidths and volumes (*nmrglue*.*linesh*.*fit_spectrum* function). When appropriate, on-the-fly clustering and deconvolution was performed (*nmrglue*.*analysis*.*peakpick*.*clusters* function). Noise was estimated as the standard deviation of signal in regions without any peak. Peak fits were visually inspected in 2D and 1D slices. MAS-dependencies of ^1^H and ^15^N linewidths were determined by fitting Equation 1 to the linewidths extracted, for a defined peak, in a series of 5 spectra recorded at different MAS frequencies (*scipy*.*optimize*.*curve_fit* function ^56^). To partially overcome the limitations of peak-fitting due to broadness or crowdedness we used a leave-one-out approach to identify and remove outliers: first, Equation 1 was fitted using all 5 points, then, it was fitted five additional times removing one point at a time. If the coefficient of determination 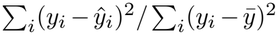 improved by at least 0.1, the point was discarded. A maximum of one point, the worst, was discarded.

### Determining the slopes of

Δ^*tot*^(*τ*_*r*_). The experimentally determined linewidths at 5 MAS frequencies were determined as described in the previous section and used to determine the underlying parameter distributions, as described in detail in Section S3 and Figure S9 and S10; the parameters of the distribution, shown in Table S1, were used for generating spectra described in the following section.

### Synthetic training data generation

Synthetic spectra at different MAS frequencies were generated in time domain mimicking quadrature detection as described by Levitt ^58^. Direct and indirect FIDs were generated separately for every peak, with randomly sampled intensities, MAS-dependent linewidths from the aforementioned distributions (see Section S3 for details), and ^1^H and ^15^N chemical shifts based on BMRB amino acid statistics. While the chemical shifts and intensities were sampled only once for a MAS-series, a normally distributed *N* (0, 1) Hz “jitter” of the chemical shift (a larger jitter may be beneficial, but this was not explored systematically in this study), and normally distributed intensity variations *N* (1, 0.1) were applied throughout the series to reflect realistic variations in experimental data collections. *T*_1_-noise was implemented as very small phase fluctuations in the indirect dimension, as described by Mehlkopf *et al*. ^59^. To avoid baseline offsets, the first point of the indirect and direct FIDs was halved. The real and imaginary parts of the sin- and cos-modulated FIDs were then recombined in a States-TPPI-like manner as described by Levitt ^58^, before the individual per-peak FIDs were summed to give one total indirect and direct FID. Random complex Gaussian noise (*N* (0, 1) scaled by *U* _[0.5*−*1.5]_ ·10^*−*9^) was added to all FIDs. Subsequently, Fourier transformation along *t*_2_ was carried out, and the real part of the resulting two Fourier transformed arrays was recombined in quadrature mode as described by Levitt ^58^. Water artifacts were created as random phase changes along the indirect dimension, at a randomly picked chemical shift between 4.6 and 4.9 ppm ^1^H-frequency, and added before final Fourier-transformation along *t*_1_.

#### Target spectra

The target spectra were generated directly in frequency domain by using the Voigt lineshape approximation function provided by the python *scipy* library ^56^, adjusted to exclude intensity normalization. The resulting individual per-peak signal arrays for the indirect and direct dimensions were normalized by their integral before being combined to result in one final 2D frequency domain spectrum.

### Network architecture, uncertainty quantification, and training

#### Network architecture

Spectral reconstruction was performed using a two-dimensional U-Net ^39^, a convolutional neural network architecture originally developed for image segmentation and widely used for image-to-image prediction tasks. A separate network was trained for different numbers of input spectra, different ranges of spinning speeds, and protonation states (Table 1). Each network takes two or five MAS-frequency-dependent spectra as inputs (Figure 2c), treating them as a stack of images, and produces three output images (see the following section on uncertainty quantification).The network first progressively compresses the input through five downsampling stages, each halving the spatial resolution while doubling the number of feature channels, starting from a base width of 24; this allows the network to capture patterns over increasingly large regions of the spectrum. A mirrored decoder path then progressively restores the original resolution. At each decoder step, the corresponding encoder feature map (at the same resolution) is directly reused via a skip connection, which helps the network preserve fine spatial detail, such as sharp peak edges, that would otherwise be lost during compression. At every resolution level, the data passes through a convolutional block consisting of two 3× 3 convolutions, each followed by a layer normalization step (a standard technique that rescales the activations at each spatial location, over the channel dimension, to stabilize training) and a GELU nonlinearity (a smooth activation function that determines how strongly each feature contributes to the next layer). A final 1× 1 convolution maps the last decoder feature map onto the three output channels described below.

#### Uncertainty quantification via quantile regression

The network predicts three intensity maps, denoted 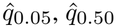, and 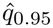. The central map provides the reconstruction. After calibration, the lower and upper maps define a nominal 90% pixelwise prediction interval. To achieve this, our network is trained using a huberized pinball loss function with quantile calibration after training.

Ordinary pinball loss penalizes underestimation and overestimation with weights *α* and 1− *α*, respectively. Its expected loss is minimized by a conditional *α*-quantile. At *α* = 0.50, it is proportional to the absolute error and targets a conditional median.

To reduce overcompensation of the network during training, especially towards the end, we apply a smoothed form of the pinball loss ^60^: for a quantile level *α* (e.g., *α* = 0.05, 0.5, or 0.95), the huberized pinball loss for a prediction 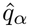 against the true intensity *Y* is defined as follows, with 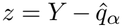 and smoothing constant *γ* (*γ* = 1 in our case):

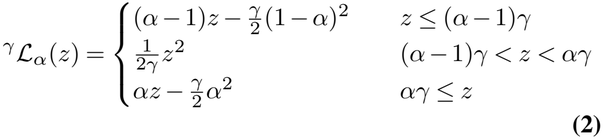

We use the Huberized loss to train preliminary lower, central, and upper intensity predictions. At finite smoothing, its population minimizers can differ from the corresponding conditional quantiles. We calibrate the predictions empirically as described below.

Because the three quantiles are predicted independently, nothing in principle prevents the network from producing a nonsensical result in which, for instance, the predicted 5th percentile exceeds the predicted 50th percentile. To rule this out by construction, the three raw outputs of the network, denoted *a, b*, and *c*, are combined as

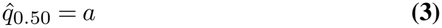

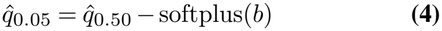

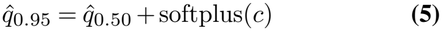

where softplus(*x*) = ln(1 + *e*^*x*^) is a smooth function that is always strictly positive for any real-valued input *x*. Because each quantile is obtained by adding a strictly positive quantity to the previous one, this guarantees 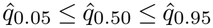 at every pixel, regardless of the raw network output. The resulting interval width, 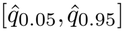, is used as a pixel-wise uncertainty estimate throughout this work.

#### Training loss function

The total training loss ^1^ ℒ combines the three huberized pinball losses above and is scaled by a normalized weight factor ***w***^***′***^, proportional to the average input intensity for each pixel:

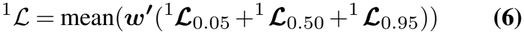

with the normalized weight factor for each pixel

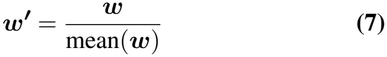

and the weight factor

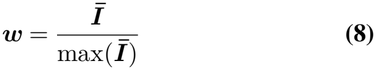

proportional to the averaged input intensity 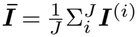 for each pixel over all *J* input spectra.

#### Data normalization

Before training, the intensity of each set of input and target spectra was scaled by its own 99.5th percentile of absolute intensity, *s* = percentile_99.5_(|*x*|), so that *x*^*′*^ = *x/s*. This puts spectra with very different absolute intensities on a comparable scale for training. During inference, the same scale factor, calculated from the input spectra, is used to rescale the predictions to physical intensity units.

#### Training procedure

The network was trained using the Adam optimizer ^61^, a standard gradient-based optimization method for neural networks, with an initial learning rate of 10^−4^, a weight decay of 10^−3^, and a batch size of 24, for 50 epochs. The learning rate was halved if the loss improves by less than 10^−4^ for more than two epochs, with a minimum learning rate of 10^−6^. Training was automatically stopped early if the change in loss stayed below 10^−4^ for more than 20 epochs. The synthetic dataset of 20,000 spectra series was split into training and test sets in a ratio of 95/05. Checkpoints of the model weights were saved after each epoch.

#### Intensity-dependent empirical calibration inspired by Conformalized Quantile Regression (CQR)

The 90% interval produced directly by the network 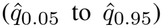 is only approximate because it is learned from a finite amount of training data. The fraction of cases in which it contains the true intensity may therefore be higher or lower than 90% and the predicted values of 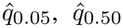, and 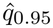 might not directly represent the corresponding percentiles. A coverage below 90%, for example, indicates that the network is overconfident and predicts intervals that are too narrow. A coverage above 90% indicates that the intervals are conservative and wider than necessary.

To improve the reliability of the predictions, the network was calibrated after training. Calibration and subsequent evaluation was carried out on 1000 synthetic datasets not previously seen by the network, split equally into calibration and evaluation datasets (500 each). Throughout the process, the *coverage*

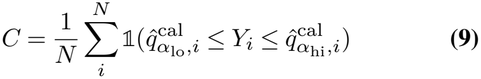

(i.e. the fraction of pixels for which the known target intensity *Y* lies between the two predicted quantiles) was monitored, where 1(…) is the indicator function which returns 1 if the expression within is true. Additionally, the *conformity* of the predicted quantiles to the corresponding percentiles, expressed as

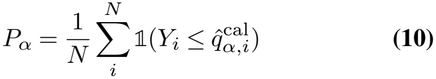

(i.e. the fraction of pixels for which the known target intensity *Y* is below the predicted quantile) was validated. In case of a well calibrated prediction, *P*_*α*_ ≈ *α* (0.05, 0.50 and 0.95), and *C* ≈ *α*_hi_ − *α*_lo_ (0.9) is expected.

Conformity scores are usually computed as described in ^62^:

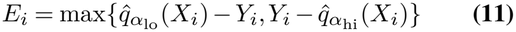

to ensure a nominal coverage *C*(*X*) = *c* = *α*_hi_ −*α*_lo_. Corrections are then calculated as the *c*-th empirical percentile of *E*_*i*_:

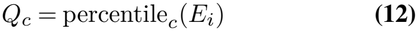

and thus the calibrated prediction interval is:

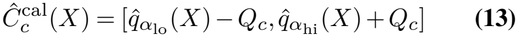

In our case, we independently calibrate the lower and upper prediction boundaries, to account for non-symmetric biases in the predictions. Thus, we instead compute separate conformity scores for the two tails:

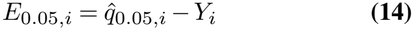

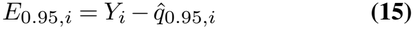

The lower- and upper-tail scores quantify how far the target falls outside the corresponding predicted boundary. Positive values indicate that the target is outside the predicted boundary, non-positive values indicate that it lies within.

The corrections *Q*_*α*_ are calculated using the 95th percentiles of the respective score distributions:

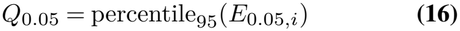

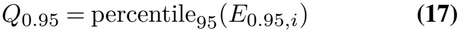

which allocates a nominal 95% coverage rate to each side of the interval. The resulting calibrated prediction boundaries for the uncertainties are then given as:

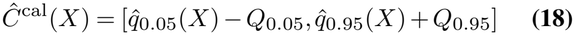

Similarly, we separately calculate a conformity score and correction factor for the median:

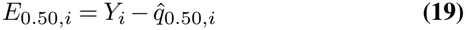

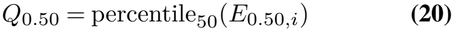

which yields a calibrated predicted median:

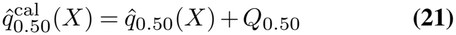

This calibration is performed separately for five predicted intensity ranges to account for differences in prediction accuracy between background and peak-containing regions. We assign each pixel to a bin using its uncalibrated predicted median intensity divided by the maximum of the same predicted median map, with a lower bound of 10^*−*12^ on the denominator. The bin boundaries are 10^*−*5^, 10^*−*4^, 10^*−*3^, and 10^*−*2^. The same prediction-based bins are used during calibration, evaluation, and application to experimental spectra.

For each spectrum, intensity bin, and calibration score, we retain up to 4096 scores, sampling uniformly without replacement when the cap is exceeded. If a bin contains *N* pixels and *m* scores are retained, each retained score receives weight *N/m*. We pool the weighted scores across calibration spectra within each bin. For a nominal percentile level *p*, we use the weighted empirical quantile at level min {1, ⌈ (*n*_*g*_ + 1)*p*⌉ */n*_*g*_}, where *n*_*g*_ is the number of calibration spectra containing that bin. In the runs reported in Table S5, each bin contained pixels from all 500 calibration spectra, giving levels of 0.952 for each tail and 0.502 for the median. After calibration, the calibrated predictions are evaluated on the independent test dataset. The empirical pixel-wise coverage *C* for the whole dataset is calculated. For a nominal 90% interval, the desired empirical coverage for all pixels, but also for each group separately, is approximately 90%. The mean interval width was also evaluated for all pixels, and for every intensity group separately:

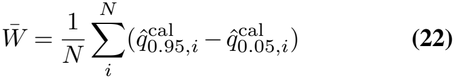

In addition to the coverage, conformity of the predicted quantiles to the corresponding percentiles, *P*_*α*_ was monitored per spectrum as well as for the whole test dataset. For the checkpoints listed in Table S5, pooled pixel coverage after calibration was approximately 90% on independent synthetic evaluation spectra from the same simulator.

#### Application

For a set of experimental input spectra, the same normalization procedure based on the 99.5th percentile as for training data, and the previously determined intensity-dependent calibration were applied. The network produced 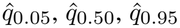 and the result was rescaled back to physical intensity units using the input scale factor. The reported outputs are the calibrated median reconstructed spectrum and the calibrated 5th/95th quantile spectra, which give the interval width at each pixel. This map is used as the uncertainty estimate.

## Data availability

Data used in this article are available upon request. The data set comprises: the experimental data and scripts used to determine the MAS-dependency of linewidths and relaxation rate constants; scripts for the hierarchical MCMC fit of the joint 1 H and 15 N MAS-dependency parameters; all the 2D spectra used for reconstruction and the CNN outputs as well as scripts for the presented analyses; calculation of the effective-dipolar coupling strength (Figure S2); scripts for file conversion and spectrum preparation; all scripts for generating the synthetic spectra and training the networks; all trained CLARE models and setup scripts for preparing inputs and running CLARE.

## Acknowledgments

This research was supported by the Scientific Service Units (SSU) of Institute of Science and Technology Austria (ISTA) through resources provided by the Nuclear Magnetic Resonance and the Lab Support Facilities. We thank Petra Rovó and Margarita Valhondo Falcón for excellent support of the NMR facility. We thank Tanguy Le Marchand for help with the recording of the GB1 spectra. We thank Anna Kapitonova and Rajkumar Singh (ISTA) for excellent support with protein production and purification, and Dominique Madern (IBS Grenoble) for the plasmid of *Ii*MalDH. We thank Matthias Ernst, Luca Wenchel and Meital Bojan for discussions about this work. F.N. used ChatGPT (OpenAI) to assist in Python programming, including to write code used to produce figures across the manuscript. P.S. and A.M.B. used Claude (Anthropic) for developing the script used for fitting and sampling from the parameter distribution (described in section S3, Figure S9); this code and the parameter-sampler were verified by A.M.B. and N.B.S., and tested for the agreement with experimental linewidth slopes by P.S. Mistral Vibe (Mistral AI) was used for reformulating some expressions of the manuscript by P.S. No AI assistance was used for the development of the Python code for synthetic spectra generation by A.E. This work has been funded in part by the Austrian Science Fund (project “AlloSpace. The emergence and mechanisms of allostery”, grant number 10.55776/I5812).

