## Supporting Information for "Deep learning enables resolution-enhanced protein MAS NMR"




| | | |
|---|---|---|
| **S1** | **Theoretical considerations** | **S2** |
| **S2** | **The dipolar-coupling network and slow dynamics contribute to linewidth-slopes** | **S3** |
| **S3** | **Sampling of parameters of MAS-dependencies** | **S3** |
| **S4** | **Supplementary tables** | **S5** |
| S1 | Population parameters of the six-dimensional sampler | S5 |
| S2 | Fit parameters of experimental homogeneous linewidths MAS dependencies. | S5 |
| S3 | Aggregated linewidths from experimental and reconstructed spectra. | S6 |
| S4 | Aggregated linewidths from experimental and reconstructed spectra (range 10 to 18 µs). | S6 |
| S5 | Calibration and validation parameters for the trained networks. | S7 |
| S6 | Acquisition parameters of 2D MAS NMR spectra. | S9 |
| S7 | Linewidths deviations between target and prediction as a function of the number and nature of input spectra. | S12 |
| **S5** | **Supplementary figures** | **S13** |
| S1 | Dynamics contribution to $R_2$ and its MAS dependence. | S13 |
| S2 | MAS dependencies of $^1H$ linewidths in deuterated ubiquitin. | S14 |
| S3 | Relaxation-based measurement of homogeneous linewidths in deuterated TET2. | S15 |
| S4 | Relaxation-based measurement of homogeneous linewidths in deuterated MalDH. | S16 |
| S5 | Relaxation-based measurement of homogeneous linewidths in deuterated MalDH:V168A. | S17 |
| S6 | Relaxation-based measurement of homogeneous linewidths in deuterated ubiquitin. | S18 |
| S7 | Relaxation-based measurement of homogeneous linewidths in protonated MalDH:R92A-H178A-T230A. | S19 |
| S8 | Relaxation-based measurement of homogeneous linewidths in protonated ubiquitin. | S20 |
| S9 | Sampling of parameters describing the MAS dependency of linewidths. | S21 |
| S10 | Curves $\Delta^{tot}(\tau_r)$ from joint and independent sampling of parameters. | S22 |
| S11 | Application to deuterated ubiquitin. | S23 |
| S12 | Application to deuterated MalDH:V168A. | S24 |
| S13 | Application to deuterated SodM. | S25 |
| S14 | Application to protonated MalDH:R92A-H178A-T230A. | S26 |
| S15 | Application to protonated ubiquitin. | S27 |
| S16 | Single peak-level evaluation of protonated ubiquitin at 20-55.6 kHz MAS. | S28 |
| S17 | Application to protonated ubiquitin at 55.6-100 kHz MAS. | S29 |
| S18 | Application to protonated GB1 at 60-160 kHz MAS. | S30 |
| S19 | Linewidth prediction error as a function of the number of input spectra. | S31 |
| S20 | Pulse sequences used in this study. | S31 |
| **S6** | **Supplementary References** | **32** |

### S1 Theoretical considerations

This section briefly introduces key concepts underlying the treatment of the MAS dependency of linewidths; we refer to excellent reviews on the subject.[1–5]. Given the difficulty of predicting lineshapes from first principles, any ML-based model must be grounded in a robust empirical relationship between the MAS frequency and lineshape. To implement the generation of MAS-dependent spectra, we therefore need to make assumptions as to the functional dependency of these lineshapes. We assume that the lineshapes are dominated by contributions from three sources, which each possess their own functional dependence.

Firstly, inhomogeneous broadening. This arises due to experimental factors, such as sample heterogeneity, bulk magnetic susceptibility anisotropy, field inhomogeneity, and temperature gradients. These factors lead to chemical shift distributions across the sample, but notably one which is not related to MAS frequency. This contribution is therefore expected to be MAS-independent, and give rise to a distribution of chemical shifts; it is often assumed that this distribution can be approximated by a normal distribution, and the inhomogeneous broadening, thus, leads to a Gaussian lineshape.

Secondly, even with the fastest MAS frequencies accessible to date, the lineshapes are dominated by unaveraged anisotropic interactions such as dipolar couplings and chemical shift anisotropies, giving rise to coherent homogeneous broadening. In the framework of Average Hamiltonian Theory, the system Hamiltonian may be decomposed by a Magnus expansion to give components of different orders, $\overline{H} = \overline{H}^{(1)} + \overline{H}^{(2)} + \overline{H}^{(3)} + ....$ Under MAS rotation, these different components will be averaged to different extents; for example, the isotropic component, $\overline{H}^{(1)}$, is independent of MAS, while the higher order terms $\overline{H}^{(n)}$ with $n > 1$ are scaled by approximately $1/\nu_r^{n-1}$. For the purposes of this analysis, we assume that the Hamiltonian is well approximated by the expansion to third order, and thus we expect a coherent homogeneous broadening comprising a MAS independent term (e.g., J-couplings), and terms dependent on the inverse and inverse square of the MAS frequency. As these terms are propagated, they lead to a decay that is (phenomenologically) generally treated as an exponential one. Consequently, this part leads to a Lorentzian lineshape.

Thirdly and finally, there is an incoherent contribution to lineshape arising due to molecular dynamics. Stochastic fluctuations of the Hamiltonian lead to spin-relaxation, which leads to decay of the magnetisation in the transverse plane, and thus line-broadening. Though in the solid-state this is inherently multi-exponential, here we assume that this is well approximated as a monoexponential decay, $e^{-R_2 t}$, where $R_2 \approx \int_{-\infty}^{+\infty} \frac{\theta(\tau)\tau}{1+(\omega_r\tau)^2} d\ln\tau$. In the limit that the correlation time of a contribution to the motion, $\tau \ll \omega_r^{-1}$, this will become MAS-independent; while slower molecular motions with $\tau \gg \omega_r^{-1}$ will give rise to linebroadening with an inverse square dependence on MAS frequency. This effect is shown in Figure S1. Note that this implies a limit on the realism of our modelling: in the true limit of ‘infinite MAS’, all correlation times will give rise to inverse square dependencies as $\omega_r^{-1}$ tends to $0$. As these incoherent contributions give rise to an exponential decay, they contribute to the Lorentzian part of the lineshape.

The total lineshape is therefore a Voigt lineshape, comprising the Lorentzian (homogeneous) and Gaussian (inhomogeneous, MAS-independent) parts. We parametrize the Lorentzian part as:

$$\Delta^{\mathrm{L}} = \Delta_0^{\mathrm{L}} + \frac{1}{\frac{1}{a\tau_r} + \frac{1}{b\tau_r^2}}, \tag{S1}$$

where $\Delta_0^{\mathrm{L}}$ is the MAS-independent contribution (arising primarily due to fast dynamics), and $a$ and $b$ are scaling factors for the linear and quadratic dependencies on MAS rate ($a$ arising due to the second-order terms in the Average Hamiltonian expansion, and $b$ arising due to MAS-dependent slow dynamics and third-order terms in the Average Hamiltonian).

The Gaussian contribution lineshape is taken as $\Delta^{\mathrm{G}}$, and as discussed above is MAS-independent. Our combined Voigt lineshape is therefore[6]:

$$\Delta^{\mathrm{V}} = \frac{\Delta^{\mathrm{L}}}{2} + \sqrt{\left(\frac{\Delta^{\mathrm{L}}}{2}\right)^2 + \left(\Delta^{\mathrm{G}}\right)^2}. \tag{S2}$$

It should be noted that while fitting our experimental data it is not possible to parsimoniously separate the Lorentzian and Gaussian MAS-independent contributions to the lineshape. Purely for the analysis of these datasets, we make the assumption that $\Delta = \Delta_0^{\mathrm{G}} \gg \Delta_0^{\mathrm{L}}$. With this assumption, substituting Equation S1 into Equation S2, and making the substitutions $\lambda = a/b$, $\gamma = a/2$, we obtain the form:

$$\Delta^{\mathrm{tot}} = \frac{\gamma\tau_r^2 + \sqrt{\gamma^2\tau_r^4 + \Delta^2(\tau_r + \lambda)^2}}{\tau_r + \lambda}. \tag{S3}$$

The parameter $\lambda$ determines the point at which the switch from the quadratic to the linear region occurs (that is, $\tau_r < \lambda$ leads to a quadratic dependence, $\tau_r > \lambda$ a linear one), and $\gamma$ approximately relates to the intensity of the increase. Example cases of the MAS dependencies derived with this equation are shown in Figure 2A for different settings of $\gamma$, $\lambda$ and $\Delta^{\mathrm{inhom}}$. To illustrate that Eq. 1 reproduces the experimentally observed linewidths ($\Delta^{tot}$) well, Figure 2B shows fits for all the peaks in deuterated ubiquitin. Section S3 describes how we built a distribution of parameters, according to Eq. S3, to generate synthetic spectra.

### S2 The dipolar-coupling network and slow dynamics contribute to linewidth-slopes

The bulk amide measurements presented in Figure 1h-j show that, overall, proteins of different size and sample states have similar MAS dependencies of linewidths. Nonetheless, there is also a significant distribution, particularly in the total linewidths $\Delta^{tot}$. Here, we explore how the variability of linewidths is rooted in structural and dynamical parameters. To this end, we characterized how much variability there is between the different amide sites of a given sample, by measuring the MAS dependency of linewidths in a site-resolved manner in deuterated ubiquitin.

Figure 1c shows the MAS dependency of linewidths of 15 peaks in deuterated ubiquitin in the series of spectra. Interestingly, linear fits of the MAS-dependencies of $\Delta^{tot}$ reveal a large variability of the slope ($\Delta^{tot}$ vs $\tau_r$) among different amide sites (1d-e). Previous attempts to predict $^1H$ linewidths from structure had only partial success[2,3,7]; we reasoned that perhaps the *slopes* would be easier to relate to structure. Interestingly, the residues with the steepest slopes cluster along the structure, and are found in the α-helix (residues 22-34), and in loop 1 (residues 9-11) and in the $3_{10}$ helix (residue 59). The data are in good agreement with previously reported values of $^1H$ $R_2$'[8], which also reported highest values in the α-helix (Figure S2a-c).

To relate these data to structural and dynamical features, we analyzed (i) the dipolar-coupling network or and (ii) relaxation parameters. The slope of $\Delta^{tot}$ vs $\tau_r$ agrees well with this dipolar-coupling network strength, approximated here by the square root of the sum of squared dipolar couplings ($d_i^{RSS}$)[3,9] (Figure S2d). Larger values of $d_i^{RSS}$ are found in the α-helix, the $3_{10}$ helix and loop 1. This parameter considers only a rigid structure, though, and therefore ignores that in flexible regions the actual dipolar-coupling strengths are lower.

Dynamics that leads to line broadening is best investigated with spin-lock relaxation rate constants, $R_{1\rho}$ (Figure S2e-f). Large $^{15}N$ $R_{1\rho}$ rate constants, if measured at sufficiently high MAS frequency[10], are expected for residues undergoing motions on the hundreds-of-ns to hundreds-of-µs time scale[11]. $^1H$ $R_{1\rho}$ at ca. 55 kHz MAS (the conditions of these data) may contain also contributions from dipolar dephasing, but they have been shown to serve at least as a proxy of dynamics[12]. Residues in the α-helix are among those with lowest $R_{1\rho}$ rate constants, showing that the large MAS dependencies of linewidths are not due to dynamics. However, the high $^{15}N$ and $^1H$ $R_{1\rho}$ relaxation data in loop 1, known to undergo motion on the hundreds-of-ns time scale[13], suggest that the large MAS-dependency of $\Delta^{tot}$ in this loop is likely caused by this dynamics.

The y-axis intercepts of the linear fit of linewidths as a function of the rotor period (Figure S2g) are largely correlated to the slopes: large slopes extrapolate to negative intercepts in most cases; however, there are interesting exceptions with large slopes and positive intercepts, particularly for residues at the C-terminal half of the α-helix. This finding possibly points to a larger inhomogeneous contribution to linewidths in this part of the structure.

Collectively, we find that the dipolar-coupling strength network and dynamics parameters contribute to the MAS dependencies of linewidths. The complexity of this relationship suggests that the use of structural data for generating synthetic spectra is not practically useful, implying that an approach that is agnostic of structure is most suitable for describing MAS-dependent spectra.

### S3 Sampling of parameters of MAS-dependencies

To obtain a realistic representation of the MAS dependency of linewidths, we used experimentally determined linewidths $\Delta^{tot}$ as a function of the MAS frequency, and determined the distribution of parameters, as described in this section. The set of experimentally determined linewidths (252 peaks from deuterated and 61 peaks from protonated proteins) used herein are part of the data repository that accompanies this article.

**Per-peak fits.** We first attempted to fit the parameters $\lambda$, $\gamma$ and $\Delta$ separately to each observed peak (with its up to five determined line widths), and then fit the distribution of these parameters. This approach is not ideal for several reasons. First, per-peak fits of Equation 1 showed in many cases that the fitted values are at the (arbitrarily chosen) boundaries for many peaks (see Figure S9). When we attempted to fit distributions to these per-peak determined parameters (log-normal for $\gamma$, gamma distribution for $\Delta$, symmetric beta distribution for $\lambda$) and drew $\lambda$, $\gamma$ and $\Delta$ independently, for $^1H$ and $^{15}N$ separately, directly from the fitted distributions, a second problem became apparent: the parameters are correlated. Drawing parameters from these independent distributions to generate curves of $\Delta^{tot}(\tau_r)$ showed that a significant fraction of curves (of the order of 20%) lie outside the experimentally observed range (Figure S10a). These non-realistic MAS dependencies are due to the fact that independent draws combine values ($\lambda$, $\gamma$, $\Delta$) that do not occur together in reality

We, thus, considered the correlated nature of the parameters; not only are the three parameters of each nucleus ($^1H$ or $^{15}N$) correlated, but parameters of $^1H$ and $^{15}N$ for a given amide site may also be expected to be correlated to some extent, given that both nuclei of a given site may see similar dynamics and similar dipolar-coupling networks. The parameters of each peak ($\gamma$, $\lambda$ and $\Delta$ for $^1H$ and $^{15}N$) can be pictured as a point $\mathbf{z}_i$ in a six-dimensional space. All peaks of one sample type form a cloud, a Gaussian, with its centre $\boldsymbol{\mu}$ and its spread and tilt $\Sigma$, and this is what we want to know. The complication is that there are two draws: $\mathbf{z}_i$ is drawn from the cloud, and the line widths are drawn, with noise, from $\mathbf{z}_i$. We only see the line widths. Fitting each peak first, and then a Gaussian to the results, is problematic, because the fitting errors of all peaks accumulate, and the distribution comes out too wide. Fitting $\boldsymbol{\mu}$ and $\Sigma$ directly to the line widths is doable, but it needs an integral over the six parameters of every peak, which is expensive and inaccurate.

**Joint parameter distributions.** Instead, we fit $\boldsymbol{\mu}$, $\Sigma$ and all the $\mathbf{z}_i$ at the same time, with MCMC. This way we never need the integral. We only need to ask how likely the line widths are given $\mathbf{z}_i$, and how likely $\mathbf{z}_i$ is given $\boldsymbol{\mu}$ and $\Sigma$, and both are easy. Each $\mathbf{z}_i$ is pulled in two directions, towards a curve that passes through its measured line widths, and towards the cloud formed by all the other peaks. Peaks with clean, complete data are placed mainly by their own line widths, and poorly measured peaks lean more on the cloud. The MCMC gives many plausible clouds, and we merge them into one distribution, which we draw new peaks from. This procedure is described in the following, and scripts are available in the data repository.

We reformulated the probability distribution of the model parameters for sampling it, as follows. Instead of using $\gamma$, $\Delta$ and $\lambda$ (for each nucleus) directly, we described each peak $i$ by a vector $\mathbf{z}_i$ of six latent parameters:

$$\mathbf{z}_i = \left(\ln a_0(^{1}\mathrm{H}),\ \ln \Delta(^{1}\mathrm{H}),\ \mathrm{logit}(\lambda(^{1}\mathrm{H})/200\,\mathrm{\mu s}), \ln a_0(^{15}\mathrm{N}),\ \ln \Delta(^{15}\mathrm{N}),\ \mathrm{logit}(\lambda(^{15}\mathrm{N})/200\,\mathrm{\mu s})\right)_i \sim \mathcal{N}(\boldsymbol{\mu}, \Sigma), \tag{S4}$$

where $\mathrm{logit}(x) = \ln[x/(1-x)]$, and, for each nucleus, $a_0 = \frac{\gamma\, 34^2}{34+\lambda}$ ($\lambda$ in µs; see below).

The vector $\mathbf{z}_i$ is drawn from a six-dimensional normal distribution with mean vector $\boldsymbol{\mu}$ and a full $6 \times 6$ covariance matrix $\Sigma$. $\boldsymbol{\mu}$ and $\Sigma$ describe the population of peaks of a sample type, and they are what the model estimates. For readability, Table S1 lists $\Sigma$ in the form $\Sigma = \mathrm{diag}(\mathbf{s})\, \rho\, \mathrm{diag}(\mathbf{s})$: the mean $\mu_j$ and the standard deviation $s_j = \sqrt{\Sigma_{jj}}$ of each latent parameter $z_j$ (its spread over the population of peaks), and the lower triangle of the correlation matrix $\rho_{jk} = \Sigma_{jk}/(s_j s_k)$, so that $\Sigma_{jk} = \rho_{jk}\, s_j s_k$. The logarithm keeps $a_0$ and $\Delta$ positive, and the logit maps $\lambda$ from the range 0–200 µs onto the whole real axis; $a_0$ and $\Delta$ are therefore log-normally and $\lambda$ logit-normally distributed, and all draws lie within the allowed ranges.

With these definitions, equation 1 can be written as $\Delta^{tot} = A(\tau_r) + \sqrt{A(\tau_r)^2 + \Delta^2}$ with $A(\tau_r) = \gamma \tau_r^2/(\tau_r + \lambda)$ ($\tau_r$ and $\lambda$ in µs). Thus $\Delta$ is the linewidth at $\tau_r \rightarrow 0$, and $A$ is the MAS-dependent contribution; $a_0 = A(34\,\mathrm{\mu s})$ is its value at the central $\tau_r$ point of the measurements. We use $a_0$ instead of $\gamma$ because $\gamma$ and $\lambda$ are strongly correlated in the fit of a single peak (a similar curve is obtained with a larger $\gamma$ and a larger $\lambda$). $\gamma$ can be calculated as $\gamma = a_0(34+\lambda)/34^2$. For each peak's measurement ($\Delta^{tot}(\tau_r)$), the model calculates the five values of $\Delta^{tot}$ from $\mathbf{z}_i$ and compares them with the measured linewidths. The measurement error is relative, i.e., its standard deviation is proportional to the linewidth, with a separate relative error for each nucleus and $\tau_r$; missing linewidths (see section "Linewidths extraction" in the Methods) are skipped.

**Fitting.** The model has three kinds of unknowns: the population parameters $\boldsymbol{\mu}$ and $\Sigma$, the latent vectors $\mathbf{z}_1, \ldots, \mathbf{z}_N$ of all $N$ peaks, and the relative measurement errors. A complete set of these values predicts the five linewidths of every peak. How well this set explains the whole data set follows from the probability of the measured linewidths given these predictions, the probability of the $\mathbf{z}_i$ under $\mathcal{N}(\boldsymbol{\mu}, \Sigma)$, and weakly informative priors. We sampled the resulting posterior distribution $p(\boldsymbol{\mu}, \Sigma, \mathbf{z}_1, \ldots, \mathbf{z}_N, \text{errors} \mid \text{measured linewidths})$ by Markov-chain Monte Carlo with the No-U-Turn sampler (NUTS), implemented in NumPyro. Each draw of the sampler is thus one complete guess for the entire data set, not for a single curve; the sampler visits guesses in proportion to how well they explain all measured linewidths, so that all draws carry equal weight afterwards. The scatter of $\boldsymbol{\mu}$ and $\Sigma$ over the draws shows how well the data determine the population. The posterior of $\boldsymbol{\mu}$ and $\Sigma$ (four chains, $\hat{R} \leq 1.02$) is condensed into one normal distribution: its mean vector is the posterior mean of $\boldsymbol{\mu}$, and its covariance matrix is the posterior mean of $\Sigma$ plus the covariance matrix of the posterior draws of $\boldsymbol{\mu}$ (law of total variance), so that the remaining uncertainty of the mean is included in the spread. $\mu_j$, $s_j$ and $\rho_{jk}$ in Table S1 refer to this distribution. The python code as well as a line-by-line explanation are given in the data repository.

The correlation coefficients $\rho$ given in Table S1 are the entries of the correlation matrix calculated from $\Sigma$ (see above), using the data that we used for training, which leave out some proteins, as stated in the table caption. Each $\rho$ is the Pearson correlation between two latent variables over the population of peaks, e.g., between $\ln a_0$ of $^{1}\mathrm{H}$ and $\ln a_0$ of $^{15}\mathrm{N}$ of the same amide; a positive value means that a peak with a large value for $^{1}\mathrm{H}$ tends to have a large value for $^{15}\mathrm{N}$. The model accounts for linewidth measurement error, and $\rho$ describes correlations among latent peak parameters under the fitted population model.

**Drawing linewidths for synthetic spectra generation.** To draw the parameters of one peak, six independent standard-normal random numbers $\boldsymbol{\varepsilon} \sim \mathcal{N}(\mathbf{0}, \mathbf{I})$ are converted into correlated latent values $\mathbf{z} = \boldsymbol{\mu} + k\, L\boldsymbol{\varepsilon}$, where $\Sigma = LL^T$ ($L$ is the Cholesky factor of $\Sigma$) and $k$ is a scale factor, i.e., $\mathbf{z} \sim \mathcal{N}(\boldsymbol{\mu}, k^2\Sigma)$. The goal of the widening factor is to sample wider than what was seen in the experimental data, as the distribution was determined from only two or three proteins, and a new protein can differ from those values; for $k = 1$, $\mathbf{z}$ follows the fitted distribution. We use $k = 1.2$, which widens all standard deviations of $\mathbf{z}$ by 20% without changing the correlations. The components of $\mathbf{z}$ of each nucleus are then converted back, $\Delta = e^{z_\Delta}$, $\lambda = 200\,\mathrm{\mu s}/(1+e^{-z_\lambda})$ and $\gamma = e^{z_{a_0}}(34+\lambda)/34^2$. Draws with $\Delta < 5$ Hz for either nucleus are discarded and redrawn, because $\Delta = 5$ Hz was the lower limit in the fits of the individual peaks; $\Delta$ is therefore log-normally distributed above this limit only.

In the “infinite” limit, the Gaussian and Lorentzian contributions to the linewidth cannot reliably be separated from fitting experimental data. Therefore, for the generation of synthetic spectra, we randomly split $\Delta$ into gaussian and Lorentzian contributions: a split-factor $s$ is randomly sampled from a uniform distribution between 0 and $1 - (\frac{5\,\mathrm{Hz}}{\Delta})^2$. The Lorentzian contribution at $\tau_\mathrm{r} = 0$ is then determined by $\Delta_0^\mathrm{L} = s \cdot \Delta$ and the MAS-independent Gaussian contribution follows from the general equation S2 as

$$\Delta^\mathrm{G} = \sqrt{(\Delta - \frac{\Delta_0^\mathrm{L}}{2})^2 - (\frac{\Delta_0^\mathrm{L}}{2})^2}.$$

This treatment sets the linewidth contributions in the limit of $\tau_\mathrm{r} = 0$ such that $\Delta^\mathrm{G}$ is at least 5 Hz and everything above this limit is randomly distributed between $\Delta^\mathrm{L}$ and $\Delta^\mathrm{G}$. This limit on $\Delta^\mathrm{L}$ is set as such because we assume that in the “infinite” spinning limit, sample inhomogeneities and dynamics will dominate and thus linewidths below 5 Hz are unrealistic.

### S4 Supplementary tables

**Table S1.** Population parameters of the six-dimensional sampler, fitted without the held-out proteins (TET2 for the deuterated and MalDH for the protonated sample type): 172 deuterated peaks (ubiquitin, MalDH:V168A) and 36 protonated peaks (ubiquitin). The two sample types were fitted separately; within each, $^{1}$H and $^{15}$N of the same peak are described together. The latent vector is $\mathbf{z} = (z_1, \ldots, z_6) = (\ln a_0^\mathrm{H}, \ln \Delta^\mathrm{H}, \mathrm{logit}(\lambda^\mathrm{H}/200\,\mathrm{µs}), \ln a_0^\mathrm{N}, \ln \Delta^\mathrm{N}, \mathrm{logit}(\lambda^\mathrm{N}/200\,\mathrm{µs}))$, with $a_0$ and $\Delta$ in Hz and $\lambda$ in µs. $\mu_j$ are the means, $s_j = \sqrt{\Sigma_{jj}}$ the standard deviations and $\rho_{jl}$ the correlation coefficients of the latent parameters over the population of peaks, so that $\Sigma_{jl} = s_j s_l \rho_{jl}$ (with $\rho_{jj} = 1$); only the lower triangle of the symmetric matrix $\rho$ is shown. The values describe the single normal distribution that summarizes the posterior (posterior mean of $\Sigma$ plus the covariance of the posterior draws of $\boldsymbol{\mu}$). These populations were used for the networks that are shown in this paper; for drawing peaks, all $s_j$ were multiplied by $k = 1.2$ in order to generate a distribution of slopes that is slightly wider than what was seen in the experimental data set. (The parameter correlations were unchanged).

| | | | correlation matrix $R$ (lower triangle) | | | | | |
|---|---|---|---|---|---|---|---|---|
| coordinate | $\mu_j$ | $s_j$ | $z_1$ | $z_2$ | $z_3$ | $z_4$ | $z_5$ | $z_6$ |
| **Deuterated**, 172 peaks: ubiquitin, MalDH:V168A | | | | | | | | |
| $z_1 = \ln a_0^\mathrm{H}$ | 3.664 | 0.730 | 1 | | | | | |
| $z_2 = \ln \Delta^\mathrm{H}$ | 3.929 | 0.296 | +0.23 | 1 | | | | |
| $z_3 = \mathrm{logit}(\lambda^\mathrm{H}/200)$ | 0.308 | 6.356 | −0.40 | −0.39 | 1 | | | |
| $z_4 = \ln a_0^\mathrm{N}$ | 0.846 | 1.208 | +0.09 | +0.26 | −0.01 | 1 | | |
| $z_5 = \ln \Delta^\mathrm{N}$ | 3.138 | 0.376 | −0.20 | +0.34 | −0.09 | +0.27 | 1 | |
| $z_6 = \mathrm{logit}(\lambda^\mathrm{N}/200)$ | 0.431 | 4.766 | +0.04 | +0.05 | +0.02 | +0.09 | +0.06 | 1 |
| **Protonated**, 36 peaks: ubiquitin | | | | | | | | |
| $z_1 = \ln a_0^\mathrm{H}$ | 5.400 | 0.404 | 1 | | | | | |
| $z_2 = \ln \Delta^\mathrm{H}$ | 5.285 | 0.546 | +0.18 | 1 | | | | |
| $z_3 = \mathrm{logit}(\lambda^\mathrm{H}/200)$ | 1.717 | 3.473 | −0.07 | +0.09 | 1 | | | |
| $z_4 = \ln a_0^\mathrm{N}$ | −0.120 | 1.859 | +0.34 | +0.11 | −0.01 | 1 | | |
| $z_5 = \ln \Delta^\mathrm{N}$ | 3.090 | 0.319 | −0.05 | +0.16 | −0.09 | −0.12 | 1 | |
| $z_6 = \mathrm{logit}(\lambda^\mathrm{N}/200)$ | −0.161 | 4.522 | +0.01 | −0.02 | 0.00 | −0.01 | +0.02 | 1 |

**Table S2.** Fit parameters of experimental homogeneous linewidths MAS dependencies. Data shown in Figure 1j.

| Dataset | literature | | this work | |
|---|---|---|---|---|
| Equation | 1, $\Delta^{inhom}$ = 0 | | 1, $\Delta^{inhom}$ = 0 | |
| $\gamma$ | 1.2 | 6.7 | 1.5 | 7.1 |
| $\lambda$ | 0 | 0.3 | 0 | 5.7 |
| Labeling | deuterated | protonated | deuterated | protonated |

**Table S3.** Aggregated linewidths from experimental and reconstructed spectra. Rotor periods highlighted in bold correspond to the inputs of the CNNs (CLARE_D_38+55kHz and CLARE_H_38+55kHz). Fitted peaks are highlighted by a single blue contour levels in Figures throughout the manuscript.

| | | rotor period | | | | | | |
|---|---|---|---|---|---|---|---|---|
| labeling | protein | 50 µs | 42 µs | 34 µs | **26 µs** | **18 µs** | 10 µs | *CNN* |
| | | $^1H$ linewidths (Hz) | | | | | | |
| $^2H$ | TET2 | 125.4 ± 70.1 | 97.5 ± 45.9 | 80.1 ± 31.5 | 63.8 ± 22.2 | 50.7 ± 16.7 | | 34.1 ± 9.8 |
| $^2H$ | ubiquitin | 188.3 ± 63.0 | 144.9 ± 47.3 | 117.5 ± 35.7 | 87.3 ± 27.1 | 59.6 ± 17.2 | 55.4 ± 7.7 | 36.3 ± 8.6 |
| $^2H$ | MalDH | 174.9 ± 113.0 | 141.0 ± 57.7 | 123.5 ± 47.1 | 87.1 ± 35.0 | 76.7 ± 25.3 | | 46.1 ± 9.5 |
| $^1H$ | ubiquitin | 882.6 ± 212.9 | 733.0 ± 178.1 | 526.5 ± 87.8 | 367.0 ± 73.8 | 236.7 ± 53.5 | 121.1 ± 38.6 | 92.1 ± 18.4 |
| $^1H$ | MalDH | 702.8 ± 479.2 | 395.2 ± 119.8 | 400.2 ± 124.0 | 335.3 ± 107.1 | 186.4 ± 37.2 | 104.4 ± 19.6 | 59.6 ± 13.3 |
| | | $^{15}N$ linewidths (Hz) | | | | | | |
| $^2H$ | TET2 | 23.0 ± 3.3 | 18.1 ± 4.3 | 18.3 ± 3.1 | 19.7 ± 3.0 | 16.7 ± 3.7 | | 14.0 ± 3.5 |
| $^2H$ | ubiquitin | 31.3 ± 4.1 | 19.1 ± 3.7 | 19.1 ± 3.5 | 21.2 ± 3.9 | 16.8 ± 3.2 | 11.7 ± 2.7 | 11.0 ± 3.1 |
| $^2H$ | MalDH | 32.2 ± 7.0 | 33.6 ± 5.9 | 32.4 ± 6.6 | 28.7 ± 5.7 | 30.2 ± 4.7 | | 24.8 ± 4.1 |
| $^1H$ | ubiquitin | 14.0 ± 2.3 | 36.2 ± 11.7 | 30.6 ± 8.3 | 29.0 ± 8.0 | 18.2 ± 2.8 | 14.4 ± 1.0 | 12.6 ± 0.3 |
| $^1H$ | MalDH | 22.6 ± 5.3 | 21.3 ± 5.0 | 21.2 ± 4.4 | 40.9 ± 14.3 | 22.2 ± 3.8 | 17.7 ± 2.5 | 14.7 ± 3.5 |

**Table S4.** Aggregated linewidths from experimental and reconstructed spectra. Rotor periods highlighted in bold correspond to the inputs of the CNN (CLARE_H_55+100kHz). Note that these spectra are different experiments than those in table S3 (in particular, they were measured at different temperatures). Fitted peaks are highlighted by a single blue contour levels in Figures throughout the manuscript.

| | | | rotor period | | | | | |
|---|---|---|---|---|---|---|---|---|
| labeling | protein | nucleus | **18 µs** | 16 µs | 14 µs | 12 µs | **10 µs** | *CNN* |
| $^1H$ | ubiquitin | $^1H$ | 296.7 ± 92.2 | 274.1 ± 93.4 | 261.2 ± 72.7 | 195.0 ± 58.0 | 159.6 ± 26.3 | 85.6 ± 12.4 |
| $^1H$ | ubiquitin | $^{15}N$ | 21.2 ± 2.1 | 18.6 ± 2.6 | 25.7 ± 2.7 | 19.1 ± 2.2 | 21.8 ± 2.4 | 20.2 ± 2.7 |

**Table S5.** Calibration and validation parameters for the trained networks. Every pixel in a predicted spectrum ($\hat{q}_{0.05}$,$\hat{q}_{0.50}$, and $\hat{q}_{0.95}$) is categorized by its intensity. For every intensity group a calibration constant $Q$ is determined (see Methods), such that the fraction of predicted pixels $P_\alpha$ that are below the target $Y$ is roughly $\alpha$. Additionally, the coverage $C$ for $\alpha_{\text{lo}} = 0.05$ $\alpha_{\text{hi}} = 0.95$ and should be circa 90%. The table shows raw and calibrated values for $P_\alpha$, $C$ and the mean interval width $\bar{W}$.

| Intensity group | pixel fraction | $Q_{0.05}$<br>$Q_{0.50}$<br>$Q_{0.95}$ | $P_{0.05}^{\text{raw}}$<br>$P_{0.50}^{\text{raw}}$<br>$P_{0.95}^{\text{raw}}$ | $P_{0.05}^{\text{cal}}$<br>$P_{0.50}^{\text{cal}}$<br>$P_{0.95}^{\text{cal}}$ | $C^{\text{raw}}$ | $C^{\text{cal}}$ | $\bar{W}^{\text{raw}}$ | $\bar{W}^{\text{cal}}$ |
|---|---|---|---|---|---|---|---|---|
| **CLARE_D_20-55kHz** | | | | | | | | |
| all | 100% | | 0.0345<br>0.4395<br>0.9589 | 0.0481<br>0.5029<br>0.9524 | 0.9244 | 0.9044 | 0.0470 | 0.0456 |
| $\mathrm{I}(-\infty, 10^{-5})$ | 37.63% | -0.01889<br>0.002507<br>-0.008885 | 0.000<br>0.009<br>0.995 | 0.049<br>0.504<br>0.953 | 0.995 | 0.904 | 0.03608 | 0.008301 |
| $\mathrm{I}[10^{-5}, 10^{-4})$ | 11.80% | -0.01753<br>-0.0002338<br>-0.01338 | 0.000<br>0.644<br>0.997 | 0.049<br>0.504<br>0.952 | 0.997 | 0.903 | 0.03593 | 0.005021 |
| $\mathrm{I}[10^{-4}, 10^{-3})$ | 32.90% | -0.01221<br>-0.001906<br>-0.00997 | 0.000<br>0.798<br>0.988 | 0.048<br>0.502<br>0.952 | 0.988 | 0.904 | 0.03595 | 0.01378 |
| $\mathrm{I}[10^{-3}, 10^{-2})$ | 11.96% | 0.01148<br>-0.002078<br>0.02754 | 0.119<br>0.552<br>0.829 | 0.047<br>0.500<br>0.952 | 0.710 | 0.905 | 0.03742 | 0.07643 |
| $\mathrm{I}[10^{-2}, \infty)$ | 5.72% | 0.1235<br>-0.01141<br>0.145 | 0.355<br>0.556<br>0.751 | 0.048<br>0.502<br>0.953 | 0.397 | 0.905 | 0.2246 | 0.4931 |
| **CLARE_D_38+55kHz** | | | | | | | | |
| all | 100% | | 0.0339<br>0.4564<br>0.9642 | 0.0477<br>0.5019<br>0.9522 | 0.9302 | 0.9045 | 0.0451 | 0.0418 |
| $\mathrm{I}(-\infty, 10^{-5})$ | 37.35% | -0.01848<br>0.002276<br>-0.009901 | 0.000<br>0.010<br>0.997 | 0.048<br>0.501<br>0.952 | 0.997 | 0.904 | 0.03564 | 0.007252 |
| $\mathrm{I}[10^{-5}, 10^{-4})$ | 11.63% | -0.0172<br>-0.0002619<br>-0.01442 | 0.000<br>0.679<br>0.999 | 0.048<br>0.502<br>0.952 | 0.999 | 0.903 | 0.0355 | 0.00388 |
| $\mathrm{I}[10^{-4}, 10^{-3})$ | 33.00% | -0.01227<br>-0.001833<br>-0.01167 | 0.000<br>0.821<br>0.992 | 0.048<br>0.504<br>0.952 | 0.992 | 0.904 | 0.03552 | 0.01157 |
| $\mathrm{I}[10^{-3}, 10^{-2})$ | 12.52% | 0.0108<br>-0.002821<br>0.02277 | 0.111<br>0.575<br>0.851 | 0.046<br>0.498<br>0.952 | 0.741 | 0.906 | 0.03701 | 0.07059 |
| $\mathrm{I}[10^{-2}, \infty)$ | 5.50% | 0.1263<br>-0.0122<br>0.1396 | 0.365<br>0.562<br>0.756 | 0.047<br>0.502<br>0.953 | 0.391 | 0.906 | 0.2061 | 0.472 |
| **CLARE_H_20-55kHz** | | | | | | | | |
| all | 100% | | 0.0646<br>0.4612<br>0.9189 | 0.0491<br>0.5036<br>0.9521 | 0.8543 | 0.9030 | 0.0486 | 0.0772 |
| $\mathrm{I}(-\infty, 10^{-5})$ | 20.42% | -0.01674<br>0.002341<br>-0.008184 | 0.000<br>0.003<br>0.993 | 0.048<br>0.503<br>0.952 | 0.993 | 0.903 | 0.03272 | 0.007797 |
| $\mathrm{I}[10^{-5}, 10^{-4})$ | 5.30% | -0.01593<br>0.0003657<br>-0.009697 | 0.000<br>0.361<br>0.993 | 0.051<br>0.506<br>0.952 | 0.993 | 0.901 | 0.03259 | 0.006964 |
| $\mathrm{I}[10^{-4}, 10^{-3})$ | 36.97% | -0.01237<br>-0.0007866<br>-0.008074 | 0.000<br>0.643<br>0.986 | 0.050<br>0.505<br>0.952 | 0.986 | 0.902 | 0.03257 | 0.01213 |
| $\mathrm{I}[10^{-3}, 10^{-2})$ | 21.80% | 0.00186<br>-0.001479<br>0.01934 | 0.062<br>0.563<br>0.871 | 0.049<br>0.502<br>0.952 | 0.809 | 0.903 | 0.0329 | 0.0541 |
| $\mathrm{I}[10^{-2}, \infty)$ | 15.49% | 0.09594<br>-0.003019 | 0.330<br>0.522 | 0.048<br>0.502 | 0.374 | 0.905 | 0.1352 | 0.3808 |

| Intensity group | pixel fraction | $Q_{0.05}$<br>$Q_{0.50}$<br>$Q_{0.95}$ | $P_{0.05}^{\text{raw}}$<br>$P_{0.50}^{\text{raw}}$<br>$P_{0.95}^{\text{raw}}$ | $P_{0.05}^{\text{cal}}$<br>$P_{0.50}^{\text{cal}}$<br>$P_{0.95}^{\text{cal}}$ | $C^{\text{raw}}$ | $C^{\text{cal}}$ | $\bar{W}^{\text{raw}}$ | $\bar{W}^{\text{cal}}$ |
| --- | --- | --- | --- | --- | --- | --- | --- | --- |
| | | 0.1497 | 0.704 | 0.953 | | | | |
| **CLARE_H_38+55kHz** | | | | | | | | |
| all | 100% | | 0.0647<br>0.4317<br>0.9320 | 0.0487<br>0.5044<br>0.9528 | 0.8673 | 0.9041 | 0.0499 | 0.0727 |
| $\text{I}(-\infty, 10^{-5})$ | 28.46% | -0.01844<br>0.002645<br>-0.009465 | 0.000<br>0.002<br>0.995 | 0.048<br>0.502<br>0.952 | 0.995 | 0.904 | 0.03589 | 0.007984 |
| $\text{I}[10^{-5}, 10^{-4})$ | 4.35% | -0.01759<br>0.0003743<br>-0.01139 | 0.000<br>0.348<br>0.995 | 0.050<br>0.506<br>0.953 | 0.995 | 0.902 | 0.03582 | 0.006839 |
| $\text{I}[10^{-4}, 10^{-3})$ | 27.06% | -0.0142<br>-0.0007123<br>-0.0101 | 0.000<br>0.645<br>0.990 | 0.050<br>0.508<br>0.953 | 0.990 | 0.903 | 0.03585 | 0.01155 |
| $\text{I}[10^{-3}, 10^{-2})$ | 24.09% | 0.0006585<br>-0.0032<br>0.009637 | 0.053<br>0.648<br>0.918 | 0.048<br>0.505<br>0.953 | 0.865 | 0.905 | 0.03637 | 0.04667 |
| $\text{I}[10^{-2}, \infty)$ | 16.04% | 0.08398<br>-0.004365<br>0.1408 | 0.324<br>0.534<br>0.727 | 0.047<br>0.503<br>0.953 | 0.403 | 0.906 | 0.1228 | 0.3477 |
| **CLARE_H_55-100kHz** | | | | | | | | |
| all | 100% | | 0.0836<br>0.8373<br>0.9533 | 0.0485<br>0.5033<br>0.9527 | 0.8697 | 0.9042 | 0.0385 | 0.0478 |
| $\text{I}(-\infty, 10^{-5})$ | 1.42% | -0.01811<br>0.002951<br>-0.006743 | 0.000<br>0.004<br>0.991 | 0.048<br>0.505<br>0.955 | 0.991 | 0.906 | 0.03547 | 0.01062 |
| $\text{I}[10^{-5}, 10^{-4})$ | 0.40% | -0.01721<br>0.0001566<br>-0.01232 | 0.000<br>0.433<br>0.997 | 0.049<br>0.502<br>0.952 | 0.997 | 0.903 | 0.03514 | 0.005608 |
| $\text{I}[10^{-4}, 10^{-3})$ | 25.80% | -0.01119<br>-0.00386<br>-0.0155 | 0.000<br>0.910<br>0.998 | 0.050<br>0.506<br>0.952 | 0.998 | 0.902 | 0.03491 | 0.008216 |
| $\text{I}[10^{-3}, 10^{-2})$ | 57.77% | -0.0005647<br>-0.007293<br>-0.009424 | 0.044<br>0.887<br>0.979 | 0.048<br>0.502<br>0.953 | 0.935 | 0.905 | 0.03475 | 0.02476 |
| $\text{I}[10^{-2}, \infty)$ | 14.61% | 0.0761<br>-0.01027<br>0.07743 | 0.399<br>0.605<br>0.768 | 0.047<br>0.503<br>0.953 | 0.369 | 0.905 | 0.05991 | 0.2134 |
| **CLARE_H_55+100kHz** | | | | | | | | |
| all | 100% | | 0.0838<br>0.7890<br>0.9430 | 0.0492<br>0.5051<br>0.9528 | 0.8592 | 0.9036 | 0.0362 | 0.0514 |
| $\text{I}(-\infty, 10^{-5})$ | 1.94% | -0.01522<br>0.001959<br>-0.007426 | 0.000<br>0.007<br>0.988 | 0.048<br>0.504<br>0.953 | 0.988 | 0.905 | 0.03123 | 0.008593 |
| $\text{I}[10^{-5}, 10^{-4})$ | 0.93% | -0.01446<br>0.0000862<br>-0.01083 | 0.000<br>0.462<br>0.996 | 0.050<br>0.503<br>0.952 | 0.996 | 0.902 | 0.03059 | 0.005306 |
| $\text{I}[10^{-4}, 10^{-3})$ | 43.58% | -0.008996<br>-0.003169<br>-0.01316 | 0.000<br>0.891<br>0.996 | 0.051<br>0.509<br>0.952 | 0.996 | 0.902 | 0.03051 | 0.008349 |
| $\text{I}[10^{-3}, 10^{-2})$ | 39.21% | 0.002501<br>-0.005618<br>0.000142 | 0.068<br>0.797<br>0.952 | 0.048<br>0.502<br>0.953 | 0.884 | 0.904 | 0.03068 | 0.03332 |
| $\text{I}[10^{-2}, \infty)$ | 14.34% | 0.08004<br>-0.00961<br>0.09125 | 0.398<br>0.586<br>0.745 | 0.047<br>0.502<br>0.953 | 0.347 | 0.906 | 0.06939 | 0.2407 |

| Intensity<br>group | pixel<br>fraction | $Q_{0.05}$<br>$Q_{0.50}$<br>$Q_{0.95}$ | $P^{\mathrm{raw}}_{0.05}$<br>$P^{\mathrm{raw}}_{0.50}$<br>$P^{\mathrm{raw}}_{0.95}$ | $P^{\mathrm{cal}}_{0.05}$<br>$P^{\mathrm{cal}}_{0.50}$<br>$P^{\mathrm{cal}}_{0.95}$ | $C^{\mathrm{raw}}$ | $C^{\mathrm{cal}}$ | $\bar{W}^{\mathrm{raw}}$ | $\bar{W}^{\mathrm{cal}}$ |
|---|---|---|---|---|---|---|---|---|
| **CLARE_H_83+100kHz** | | | | | | | | |
| all | 100% | | 0.0584<br>0.3806<br>0.9234 | 0.0480<br>0.5046<br>0.9535 | 0.8651 | 0.9054 | 0.0344 | 0.0483 |
| $\mathrm{I}(-\infty, 10^{-5})$ | 32.51% | -0.01517<br>0.003104<br>-0.004696 | 0.000<br>0.002<br>0.987 | 0.049<br>0.508<br>0.953 | 0.987 | 0.904 | 0.02915 | 0.009285 |
| $\mathrm{I}[10^{-5}, 10^{-4})$ | 5.00% | -0.01421<br>0.0004735<br>-0.007066 | 0.000<br>0.338<br>0.989 | 0.049<br>0.509<br>0.954 | 0.989 | 0.904 | 0.02913 | 0.007859 |
| $\mathrm{I}[10^{-4}, 10^{-3})$ | 29.40% | -0.01061<br>-0.0007155<br>-0.005483 | 0.000<br>0.627<br>0.981 | 0.048<br>0.504<br>0.953 | 0.981 | 0.906 | 0.02918 | 0.01309 |
| $\mathrm{I}[10^{-3}, 10^{-2})$ | 19.41% | 0.002242<br>-0.00133<br>0.01471 | 0.064<br>0.555<br>0.870 | 0.047<br>0.501<br>0.954 | 0.806 | 0.907 | 0.02978 | 0.04673 |
| $\mathrm{I}[10^{-2}, \infty)$ | 13.69% | 0.07483<br>-0.002232<br>0.09223 | 0.336<br>0.521<br>0.701 | 0.046<br>0.501<br>0.953 | 0.365 | 0.907 | 0.06666 | 0.2337 |

**Table S6.** Acquisition parameters of 2D MAS NMR spectra.

| Exp. no.<br>MAS [Hz] | HN CP: duration<br>$^{15}N$ RF [kHz]<br>$^{1}H$ RF [kHz], rampH | NH CP: duration<br>$^{15}N$ RF [kHz]<br>$^{1}H$ RF [kHz], rampH | SW($^{15}N$) ppm, Hz<br>points (TD1)<br>$t_{1\mathrm{max}}$ [ms] | SW($^{1}H$) ppm, Hz<br>points (TD2)<br>$t_{2\mathrm{max}}$ [ms] | Dec $^{1}H$<br>$B_1$ [kHz]<br>pcpd [µs] | Dec $^{15}N$<br>$B_1$ [kHz]<br>pcpd [µs] | NS<br>D1<br>expt |
|---|---|---|---|---|---|---|---|
| ***Ii*MalDH, mutant R92A,H178A,T230A, protonated, 1.3 mm.** (Data directory 250122_IiMDH_178A92A230A_1.3_MASdep) | | | | | | | |
| 24<br>55555 | 1.0<br>44<br>95, ramp90100 | 1.0<br>44<br>93, ramp10090 | 40.0, 2838.4<br>320<br>56.4 | 29.8, 20833.3<br>624<br>15.0 | swftppm<br>8<br>55 | waltz16<br>5<br>50 | 88<br>0.89<br>8:35 |
| 253<br>38461 | 1.0<br>45<br>86, ramp90100 | 1.0<br>45<br>82, ramp10090 | 40.0, 2838.4<br>320<br>56.4 | 29.8, 20833.3<br>624<br>15.0 | swftppm<br>10<br>51 | waltz16<br>5<br>50 | 88<br>0.89<br>8:35 |
| 413<br>29412 | 1.0<br>45<br>75, ramp90100 | 1.0<br>45<br>72, ramp10090 | 40.0, 2838.4<br>320<br>56.4 | 29.8, 20833.3<br>624<br>15.0 | swftppm<br>110<br>4.7 | waltz16<br>5<br>50 | 56<br>1.8<br>10:00 |
| 513<br>23809 | 1.0<br>40<br>64, ramp90100 | 1.0<br>40<br>61, ramp10090 | 40.0, 2838.4<br>320<br>56.4 | 29.8, 20833.3<br>624<br>15.0 | swftppm<br>100<br>5.05 | waltz16<br>5<br>50 | 56<br>1.6<br>9:00 |
| 613<br>20000 | 1.0<br>46<br>66, ramp90100 | 1.0<br>46<br>64, ramp10090 | 40.0, 2838.4<br>320<br>56.4 | 29.8, 20833.3<br>624<br>15.0 | swftppm<br>110<br>4.6 | waltz16<br>5<br>50 | 56<br>1.5<br>8:30 |
| ***Ii*MalDH, mutant R92A,H178A,T230A, protonated, 0.7 mm.** (Data directory 250128_IiMalDH_178A92A230A_0.7_MASdep) | | | | | | | |
| 53<br>100000 | 1.83<br>26<br>122.545, ramp90100 | 0.8<br>27<br>119, ramp90100 | 40.0, 2838.4<br>320<br>56.4 | 29.8, 20833.3<br>624<br>15.0 | swftppm<br>10<br>50 | waltz16<br>5<br>50 | 128<br>0.89<br>12:30 |
| 152+153<br>71428 | 1.83<br>30<br>93, ramp90100 | 0.8<br>30<br>87, ramp90100 | 40.0, 2838.4<br>320<br>56.4 | 29.8, 20833.3<br>624<br>15.0 | swftppm<br>10<br>45 | waltz16<br>5<br>50 | 16<br>0.89<br>10:09 |
| 253<br>55555 | 1.83<br>40<br>92, ramp90100 | 0.8<br>40<br>88, ramp90100 | 40.0, 2838.4<br>320<br>56.4 | 29.8, 20833.3<br>624<br>15.0 | swftppm<br>10<br>49 | waltz16<br>5<br>50 | 96<br>0.87<br>9:12 |
| ***Ii*MalDH, mutant V168A, deuterated, 1.3 mm.** (Data directory 20250517_IiMalDHV168A_DCNref_MASdep) | | | | | | | |
| 19<br>38461 | 1.0<br>47<br>86, ramp90100 | 1.0<br>47<br>83, ramp10090 | 40.0, 2838.5<br>288<br>50.7 | 29.8, 20833.3<br>1458<br>35.0 | swftppm<br>7<br>68 | waltz16<br>5<br>50 | 32<br>1.8<br>5:03 |
| 221<br>55555 | 1.0<br>38 | 1.0<br>38 | 40.0, 2838.5<br>288 | 29.8, 20833.3<br>1458 | swftppm<br>7 | waltz16<br>5 | 32<br>1.8 |

| Exp. no.<br>MAS [Hz] | HN CP: duration<br>$^{15}N$ RF [kHz]<br>$^{1}H$ RF [kHz], rampH | NH CP: duration<br>$^{15}N$ RF [kHz]<br>$^{1}H$ RF [kHz], rampH | SW($^{15}N$) ppm, Hz<br>points (TD1)<br>$t_{1max}$ [ms] | SW($^{1}H$) ppm, Hz<br>points (TD2)<br>$t_{2max}$ [ms] | Dec $^{1}H$<br>$B_1$ [kHz]<br>pcpd [µs] | Dec $^{15}N$<br>$B_1$ [kHz]<br>pcpd [µs] | NS<br>D1<br>expt |
|---|---|---|---|---|---|---|---|
| | 93.5, ramp90100 | 89.5, ramp10090 | 50.7 | 35.0 | 67 | 50 | 5:03 |
| 359<br>29412 | 1.0<br>48<br>78, ramp90100 | 1.0<br>48<br>75, ramp10090 | 40.0, 2838.5<br>288<br>50.7 | 29.8, 20833.3<br>1458<br>35.0 | swftppm<br>105<br>4.7 | waltz16<br>5<br>50 | 32<br>1.8<br>5:03 |
| 419<br>23809 | 1.0<br>40<br>63, ramp90100 | 1.0<br>40<br>61, ramp10090 | 40.0, 2838.5<br>288<br>50.7 | 29.8, 20833.3<br>1458<br>35.0 | swftppm<br>105<br>4.8 | waltz16<br>5<br>50 | 32<br>1.8<br>5:03 |
| 519<br>20000 | 1.0<br>47<br>66, ramp90100 | 1.0<br>47<br>64, ramp10090 | 40.0, 2838.5<br>288<br>50.7 | 29.8, 20833.3<br>1458<br>35.0 | swftppm<br>105<br>4.7 | waltz16<br>5<br>50 | 32<br>1.8<br>5:03 |
| **Ubiquitin, protonated, 1.3 mm.** (Data directory 241125_ubi_15N_argCd_1.3_MASdep) | | | | | | | |
| 22<br>54054 | 1.0<br>40<br>91.6, ramp90100 | 1.0<br>40<br>91.6, ramp90100 | 40.0, 2838.5<br>288<br>50.7 | 29.8, 20833.3<br>1458<br>35.0 | swftppm<br>10<br>49.5 | waltz16<br>5<br>50 | 112<br>0.89<br>10:00 |
| 70<br>45454 | 1.0<br>34<br>77, ramp90100 | 1.0<br>34<br>77, ramp90100 | 40.0, 2838.5<br>288<br>50.7 | 29.8, 20833.3<br>1458<br>35.0 | swftppm<br>10<br>49.9 | waltz16<br>5<br>50 | 48<br>0.89<br>4:17 |
| 120<br>38461 | 1.0<br>45<br>80, ramp90100 | 1.0<br>45<br>80, ramp90100 | 40.0, 2838.5<br>288<br>50.7 | 29.8, 20833.3<br>1458<br>35.0 | swftppm<br>10<br>47.5 | waltz16<br>5<br>50 | 32<br>0.89<br>2:51 |
| 171<br>33333 | 1.0<br>45<br>75.9, ramp90100 | 1.0<br>45<br>75.9, ramp90100 | 40.0, 2838.5<br>288<br>50.7 | 29.8, 20833.3<br>1458<br>35.0 | swftppm<br>90<br>5.4 | waltz16<br>5<br>50 | 56<br>1.8<br>9:04 |
| 220<br>29411 | 1.0<br>45<br>72.6, ramp90100 | 1.0<br>45<br>72.6, ramp90100 | 40.0, 2838.5<br>288<br>50.7 | 29.8, 20833.3<br>1458<br>35.0 | swftppm<br>108<br>4.7 | waltz16<br>5<br>50 | 40<br>1.8<br>6:29 |
| 260<br>23809 | 1.0<br>39<br>62, ramp90100 | 1.0<br>39<br>62, ramp90100 | 40.0, 2838.5<br>288<br>50.7 | 29.8, 20833.3<br>1458<br>35.0 | swftppm<br>105<br>5.1 | waltz16<br>5<br>50 | 72<br>1.75<br>11:23 |
| 363<br>20000 | 1.0<br>46<br>66, ramp90100 | 1.0<br>46<br>64, ramp10090 | 40.0, 2838.4<br>288<br>50.7 | 29.8, 20833.3<br>624<br>15.0 | swftppm<br>110<br>4.6 | waltz16<br>5<br>50 | 80<br>1.5<br>10:55 |
| **Ubiquitin, protonated, 0.7 mm.** (Data directory 241118_ubi_15N_argCd_0.7) | | | | | | | |
| 50<br>100000 | 1.0<br>34<br>129, ramp90100 | 1.0<br>34<br>129, ramp90100 | 40.0, 2838.5<br>288<br>50.7 | 29.8, 20833.3<br>1458<br>35.0 | swftppm<br>10<br>50 | waltz16<br>5<br>50 | 128<br>0.89<br>11:25 |
| 314<br>71428 | 1.0<br>44<br>111, ramp90100 | 1.0<br>44<br>111, ramp90100 | 40.0, 2838.5<br>288<br>50.7 | 29.8, 20833.3<br>1458<br>35.0 | swftppm<br>10<br>50 | waltz16<br>5<br>50 | 128<br>0.89<br>11:25 |
| 420<br>55555 | 1.0<br>35<br>87.4, ramp90100 | 1.0<br>35<br>87.4, ramp90100 | 40.0, 2838.5<br>288<br>50.7 | 29.8, 20833.3<br>1458<br>35.0 | swftppm<br>10<br>46 | waltz16<br>5<br>50 | 72<br>0.89<br>6:25 |
| **Ubiquitin, deuterated, 1.3 mm.** (Data directory 20240916_ubi_DNArgd1_MASdep) | | | | | | | |
| 11<br>55555 | 1.0<br>40<br>93, ramp70100 | 1.0<br>40<br>93, ramp70100 | 40.0, 2838.4<br>288<br>50.7 | 29.8, 20833.3<br>1458<br>35.0 | swftppm<br>10<br>47 | waltz16<br>5<br>50 | 64<br>0.89<br>5:43 |
| 151<br>38461 | 1.0<br>48<br>85.5, ramp70100 | 1.0<br>48<br>85.5, ramp70100 | 40.0, 2838.4<br>288<br>50.7 | 29.8, 20833.3<br>1458<br>35.0 | swftppm<br>10<br>46 | waltz16<br>5<br>50 | 64<br>0.89<br>5:43 |
| 251<br>29412 | 1.0<br>40<br>68, ramp70100 | 1.0<br>40<br>68, ramp70100 | 40.0, 2838.4<br>288<br>50.7 | 29.8, 20833.3<br>1458<br>35.0 | swftppm<br>105<br>4.7 | waltz16<br>5<br>50 | 64<br>1.3<br>7:49 |
| 351<br>23809 | 1.0<br>37<br>59.5, ramp70100 | 1.0<br>37<br>59.5, ramp70100 | 40.0, 2838.4<br>288<br>50.7 | 29.8, 20833.3<br>1458<br>35.0 | swftppm<br>95<br>5.1 | waltz16<br>5<br>50 | 64<br>1.1<br>6:47 |
| 451<br>20000 | 1.0<br>49.5<br>67.4, ramp70100 | 1.0<br>49.5<br>67.4, ramp70100 | 40.0, 2838.4<br>288<br>50.7 | 29.8, 20833.3<br>1458<br>35.0 | swftppm<br>95<br>5.1 | waltz16<br>5<br>50 | 64<br>1.1<br>6:47 |
| **Ubiquitin, deuterated, 0.7 mm.** (Data directory 241112_ubi_DCNarg_0.7) | | | | | | | |

| Exp. no.<br>MAS [Hz] | HN CP: duration<br>$^{15}N$ RF [kHz]<br>$^{1}H$ RF [kHz], rampH | NH CP: duration<br>$^{15}N$ RF [kHz]<br>$^{1}H$ RF [kHz], rampH | SW($^{15}N$) ppm, Hz<br>points (TD1)<br>$t_{1max}$ [ms] | SW($^{1}H$) ppm, Hz<br>points (TD2)<br>$t_{2max}$ [ms] | Dec $^{1}H$<br>$B_1$ [kHz]<br>pcpd [µs] | Dec $^{15}N$<br>$B_1$ [kHz]<br>pcpd [µs] | NS<br>D1<br>expt |
|---|---|---|---|---|---|---|---|
| 50<br>55555 | 1.0<br>32<br>78, ramp90100 | 1.0<br>32<br>78, ramp90100 | 40.0, 2838.5<br>288<br>50.7 | 29.8, 20833.3<br>1458<br>35.0 | swftppm<br>7<br>52 | waltz16<br>5<br>50 | 128<br>0.89<br>11:25 |
| 150<br>100000 | 1.0<br>35<br>132, ramp90100 | 1.0<br>35<br>132, ramp90100 | 40.0, 2838.5<br>288<br>50.7 | 29.8, 20833.3<br>1458<br>35.0 | swftppm<br>10<br>50 | waltz16<br>5<br>50 | 128<br>0.89<br>11:25 |
| **TET2, deuterated, 1.3 mm.** (Data directory 20240513_TET2DCN_1.3mm) | | | | | | | |
| 213<br>20000 | 1.47<br>32<br>50,ramp90100 | 1.47<br>1<br>50,ramp90100 | 40.0, 2838.4<br>360<br>63.4 | 29.8, 20833.3<br>1408<br>33.8 | swftppm<br>105<br>4.6 | waltz16<br>5<br>50 | 16<br>0.89<br>1:47 |
| 216<br>20000 | 1.47<br>32<br>50,ramp90100 | 1.47<br>1<br>50,ramp90100 | 40.0, 2838.4<br>360<br>63.4 | 29.8, 20833.3<br>1408<br>33.8 | swftppm<br>105<br>4.6 | waltz16<br>5<br>50 | 32<br>0.89<br>3:35 |
| 174<br>23810 | 1.03<br>37<br>59.1,ramp90100 | 1.03<br>1<br>59.1,ramp90100 | 40.0, 2838.4<br>360<br>63.4 | 29.8, 20833.3<br>1408<br>33.8 | swftppm<br>105<br>4.6 | waltz16<br>5<br>50 | 16<br>0.89<br>1:47 |
| 129<br>29412 | 1.7<br>42<br>68.9,ramp90100 | 1.7<br>1<br>68.9,ramp90100 | 40.0, 2838.4<br>360<br>63.4 | 29.8, 20833.3<br>1408<br>33.8 | swftppm<br>105<br>4.7 | waltz16<br>5<br>50 | 16<br>0.89<br>1:47 |
| 74<br>38461 | 1.0<br>26<br>61,ramp90100 | 1.0<br>1<br>61,ramp90100 | 40.0, 2838.4<br>360<br>63.4 | 29.8, 20833.3<br>1408<br>33.8 | swftppm<br>10<br>46 | waltz16<br>5<br>50 | 16<br>0.89<br>1:47 |
| 26<br>55555 | 1.0<br>35.5<br>86.6,ramp90100 | 1.0<br>1<br>86.6,ramp90100 | 40.0, 2838.4<br>360<br>63.4 | 29.8, 20833.3<br>624<br>15.0 | swftppm<br>10<br>47.5 | waltz16<br>5<br>50 | 8<br>0.89<br>0:53 |
| 264<br>55555 | 1.2<br>34.27273<br>85.4,ramp90100 | 1.2<br>1<br>85.4,ramp90100 | 40.0, 2838.4<br>360<br>63.4 | 29.8, 20833.3<br>1408<br>33.8 | swftppm<br>10<br>46 | waltz16<br>5<br>50 | 16<br>0.89<br>1:47 |
| 266<br>55555 | 1.2<br>34.27273<br>85.4,ramp90100 | 1.2<br>1<br>85.4,ramp90100 | 40.0, 2838.4<br>360<br>63.4 | 29.8, 20833.3<br>1408<br>33.8 | swftppm<br>10<br>46 | waltz16<br>5<br>50 | 64<br>0.89<br>7:10 |
| 35<br>55555 | 1.23<br>35.5<br>87.1,ramp90100 | 1.23<br>1<br>87.1,ramp90100 | 40.0, 2838.4<br>360<br>63.4 | 29.8, 20833.3<br>1408<br>33.8 | swftppm<br>10<br>46 | waltz16<br>5<br>50 | 16<br>0.89<br>1:47 |
| **ubiquitin, $^{13}C$,$^{15}N$, 0.7 mm.** (Data directory 20251113_13C15Nubi_0.7mm_MASdep)<br>Tangential CP shapes were used, with parameters $\beta$ (describing the tangential shape) and $\delta$ (describing the RF field difference).<br>A positive (negative) value of $\delta$ indicates a ramp where the first point has lower (higher) power than the last point. See Fig 3 of ref[14].<br>All CP transfers in these experiments were optimized automatically with OPTO, allow for 20 minutes maximum optimisation time. | | | | | | | |
| 5<br>100000 | 1.0<br>29<br>126, $\beta$=40, $\delta$=92 | 1.0<br>26<br>121, $\beta$=66, $\delta$=-98 | 40.0, 2838.5<br>320<br>56.4 | 29.8, 20833.3<br>624<br>15.0 | swftppm<br>10<br>52 | waltz16<br>5<br>50 | 24<br>0.89<br>2:20 |
| 105<br>83333 | 1.0<br>24<br>106, $\beta$=51, $\delta$=108 | 1.0<br>24<br>102, $\beta$=66, $\delta$=-98 | 40.0, 2838.4<br>320<br>56.4 | 29.8, 20833.3<br>624<br>15.0 | swftppm<br>10<br>47 | waltz16<br>5<br>50 | 24<br>0.89<br>2:20 |
| 205<br>71445 | 1.0<br>18<br>88, $\beta$=40, $\delta$=96 | 1.0<br>18<br>84, $\beta$=54, $\delta$=-97 | 40.0, 2838.4<br>320<br>56.4 | 29.8, 20833.3<br>624<br>15.0 | swftppm<br>10<br>46 | waltz16<br>5<br>50 | 24<br>0.89<br>2:20 |
| 305<br>62500 | 1.0<br>16<br>79, $\beta$=52, $\delta$=110 | 1.0<br>17<br>77, $\beta$=104, $\delta$=-94 | 40.0, 2838.4<br>320<br>56.4 | 29.8, 20833.3<br>624<br>15.0 | swftppm<br>10<br>46 | waltz16<br>5<br>50 | 24<br>0.89<br>2:20 |
| 405<br>55555 | 1.0<br>36<br>93.4, $\beta$=42, $\delta$=120 | 1.0<br>36<br>91, $\beta$=78, $\delta$=-105 | 40.0, 2838.4<br>320<br>56.4 | 29.8, 20833.3<br>624<br>15.0 | swftppm<br>10<br>46 | waltz16<br>5<br>50 | 24<br>0.89<br>2:20 |
| **$Mn^{3+}$SodM, $^{2}H^{13}C$,$^{15}N$, 1.3 mm.** (Data directory 20261105_SODm_Mn3) | | | | | | | |
| 24<br>55555 | 1.0<br>38<br>89, $\beta$=40, $\delta$=92 | 1.0<br>38<br>89, $\beta$=40, $\delta$=-98 | 40.0, 2838.5<br>288<br>50.7 | 29.8, 20833.3<br>624<br>15.0 | swftppm<br>10<br>46.5 | waltz16<br>5<br>50 | 24<br>0.89<br>2:06 |
| 29<br>38462 | 1.0<br>28 | 1.0<br>28 | 40.0, 2838.5<br>288 | 29.8, 20833.3<br>624 | swftppm<br>10 | waltz16<br>5 | 24<br>0.89 |

| Exp. no.<br>MAS [Hz] | HN CP: duration<br>$^{15}$N RF [kHz]<br>$^{1}$H RF [kHz], rampH | NH CP: duration<br>$^{15}$N RF [kHz]<br>$^{1}$H RF [kHz], rampH | SW($^{15}$N) ppm, Hz<br>points (TD1)<br>$t_{1\mathrm{max}}$ [ms] | SW($^{1}$H) ppm, Hz<br>points (TD2)<br>$t_{2\mathrm{max}}$ [ms] | Dec $^{1}$H<br>$B_1$ [kHz]<br>pcpd [µs] | Dec $^{15}$N<br>$B_1$ [kHz]<br>pcpd [µs] | NS<br>D1<br>expt |
| --- | --- | --- | --- | --- | --- | --- | --- |
| | 62.7, $\beta$=40, $\delta$=92 | 62.7, $\beta$=40, $\delta$=-98 | 50.7 | 15.0 | 46.5 | 50 | 2:06 |
| **Microcrystalline GB1, $^{13}$C,$^{15}$N, 0.4 mm. Recorded at 1 GHz $^{1}$H Larmor frequency.** (Data directory 261116_0.4mm_GB1_HCN) | | | | | | | |
| 1<br>160000 | 2.25<br>40<br>201, ramp85-100 | 2.25<br>40<br>188, ramp100-85 | 40.0, 4054<br>400<br>49.3 | 32.7, 32679.7<br>3266<br>50 | swftppm<br>15<br>33.3 | waltz16<br>10<br>25 | 8<br>1<br>1:03 |
| 2<br>110000 | 2.25<br>27.5<br>136.8, ramp85-100 | 2.25<br>27.5<br>121.3, ramp100-85 | 40.0, 4054<br>400<br>49.3 | 32.7, 32679.7<br>3266<br>50 | swftppm<br>15<br>33.3 | waltz16<br>10<br>25 | 8<br>1<br>1:03 |
| 3<br>60000 | 2.25<br>45<br>108.5, ramp85-100 | 2.25<br>45<br>100.8, ramp100-85 | 40.0, 4054<br>400<br>49.3 | 32.7, 32679.7<br>3266<br>50 | swftppm<br>15<br>33.3 | waltz16<br>10<br>25 | 8<br>1<br>1:03 |

**Table S7.** Linewidths deviations between target and prediction as a function of the number and nature of input spectra.

| | | | | Deviation (Hz) | | | |
| --- | --- | --- | --- | --- | --- | --- | --- |
| Labeling | Nucleus | Inputs | MAS inputs (kHz) | Mean | Q1 | Median | Q3 |
| Deuterated | $^{1}$H | 5 | 20, 23.8, 29.4, 38.5, 55.6 | 8.12 | 1.54 | 4.03 | 10.04 |
| | | 2 | 38.5, 55.6 | 8.37 | 1.72 | 4.47 | 10.51 |
| | $^{15}$N | 5 | 20, 23.8, 29.4, 38.5, 55.6 | 2.10 | 0.34 | 0.90 | 1.98 |
| | | 2 | 38.5, 55.6 | 2.05 | 0.35 | 0.87 | 2.04 |
| Protonated | $^{1}$H | 5 | 20, 23.8, 29.4, 38.5, 55.6 | 38.29 | 10.18 | 23.43 | 49.74 |
| | | 2 | 38.5, 55.6 | 38.17 | 10.37 | 25.07 | 49.02 |
| | $^{15}$N | 5 | 20, 23.8, 29.4, 38.5, 55.6 | 3.90 | 0.66 | 1.72 | 4.07 |
| | | 2 | 38.5, 55.6 | 3.97 | 0.73 | 1.87 | 4.22 |
| | $^{1}$H | 5 | 55.6, 62.5, 71.4, 83.3, 100 | 21.17 | 4.27 | 10.23 | 23.25 |
| | | 2 | 83.3, 100 | 23.14 | 5.19 | 12.37 | 25.31 |
| | $^{15}$N | 5 | 55.6, 62.5, 71.4, 83.3, 100 | 2.58 | 0.44 | 1.08 | 2.51 |
| | | 2 | 83.3, 100 | 2.84 | 0.46 | 1.10 | 2.62 |
| | $^{1}$H | 5 | 55.6, 62.5, 71.4, 83.3, 100 | 21.26 | 4.34 | 10.30 | 23.31 |
| | | 2 | 55.6, 100 | 21.80 | 4.19 | 10.53 | 24.34 |
| | $^{15}$N | 5 | 55.6, 62.5, 71.4, 83.3, 100 | 2.59 | 0.44 | 1.08 | 2.51 |
| | | 2 | 55.6, 100 | 2.74 | 0.49 | 1.20 | 2.57 |

### S5 Supplementary figures

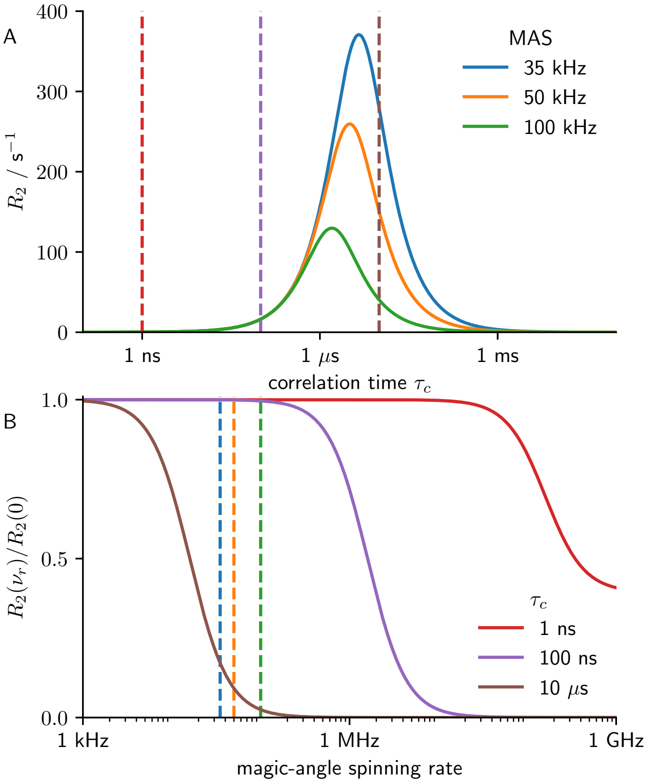


**Fig. S1. Dynamics contribution to $R_2$ and its MAS dependence.** A) The transverse relaxation rate constant depends on the correlation time of the motion and the MAS frequency. Sizable $R_2$ relaxation occurs only when the motional time scale is between hundreds of nanoseconds and hundreds of microseconds. The calculation assumes relaxation due to a dipolar $^{1}H$-$^{15}N$ coupling (1.02 Å distance, as found in a directly bonded N-H pair) and $^{15}N$ CSA with $\sigma_{\parallel} - \sigma_{\perp}$ = 160 ppm at 800 MHz $^{1}H$ Larmor frequency. The amplitude of the motion was assumed to correspond to a squared order parameter of $S^2$=0.9 within a simple model-free model[11]. The details depend on these parameters; the intention of this figure is to demonstrate that incoherent homogeneous broadening is somewhat MAS dependent, not only the coherent homogeneous broadening. B) When the MAS frequency is slower than the inverse of the dominant correlation time of motion, $R_2$ is approximately independent of the MAS rate.

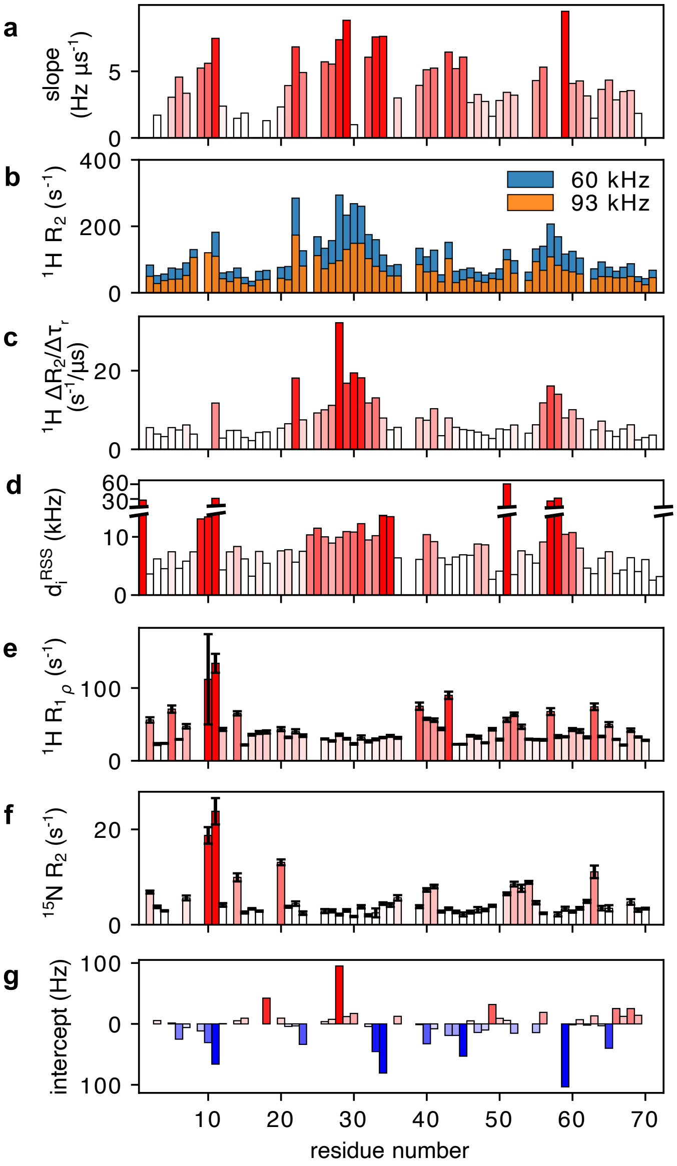


**Fig. S2. MAS dependencies of $^1H$ linewidths in deuterated ubiquitin.** (a) Slopes of linear fits of the total linewidth ($\Delta^{tot}$) as a function of the rotor period (Figure 1c-e) in deuterated ubiquitin crystals (PDB ID: 1UBQ). (b) $^1H$ $R_2$' rate constants at 60 and 93 kHz MAS[8] and their difference divided by the difference in the rotor periods (c). (d) Effective dipolar-coupling network strength parameter for each amide site $i$, calculated as $d_i^{RSS} = \hbar\mu_0/(4\pi)\gamma_H^2\sqrt{\sum_j(1/r_{ij}^6)}$, where all other exchangeable protons $j$ within 15 Ångstrom were taken into account[3,15]. $d_i^{RSS}$ is reported in kHz, and two hydrogens at a 1 Å distance have a value of 120 kHz. The analysis used PDB 3ONS, ignoring crystal mates. (e) $^1H$ $R_{1\rho}$ measured at 950 MHz $^1H$ Larmor frequency and 54 kHz MAS[12]. (f) $^{15}N$ $R_{1\rho}$ measured at 600 MHz $^1H$ Larmor frequency and 39.5 kHz MAS[13]. (The values are reported as on-resonance $R_2$, i.e. corrected for resonance offset with the corresponding $R_1$.) (g) Y-axis intercepts of the linear fits from panel (a) and Figure 1c.

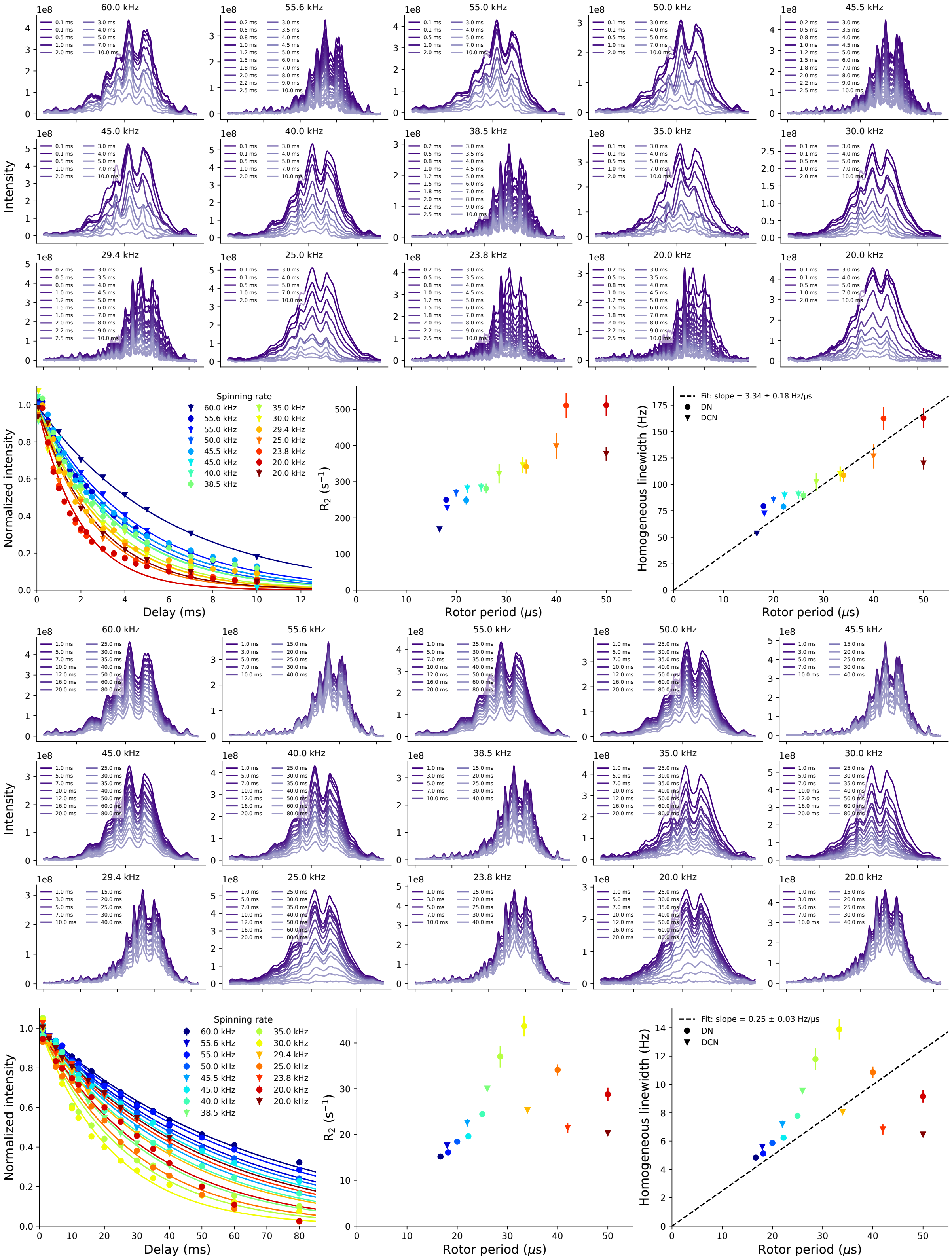



**Fig. S3. Relaxation-based measurement of homogeneous linewidths in deuterated TET2.** 1D hnH $T_2'$ relaxation series at various MAS frequencies. Two samples with $^{12}C$ (DN) and $^{13}C$ (DCN) labeling were measured in $1.3\,\mathrm{mm}$ rotors. The spectra were integrated and relaxation rates were determined by fitting a mono-exponential function to the decay of the integrals. Homogeneous linewidths were calculated as $\Delta_{hom} = R_2'/\pi$. Top panels are $^{1}H$ $T_2'$, bottom are $^{15}N$ $T_2'$.

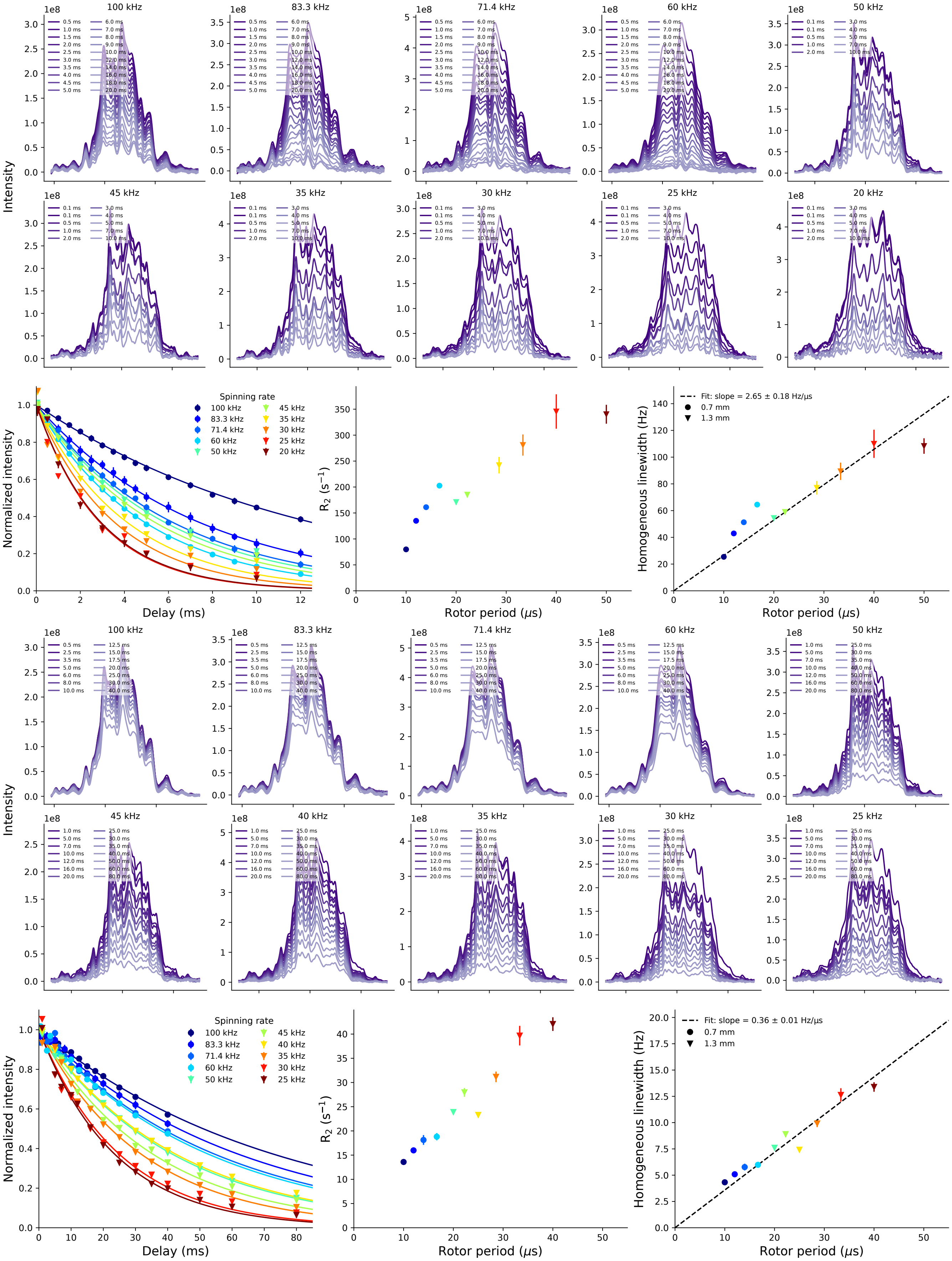


**Fig. S4. Relaxation-based measurement of homogeneous linewidths in deuterated MalDH.** As in Figure S3. Two rotors of 0.7 and $1.3\,\mathrm{mm}$ were measured. Top panels are $^{1}\mathrm{H}$ $T_2'$, bottom are $^{15}\mathrm{N}$ $T_2'$.

.

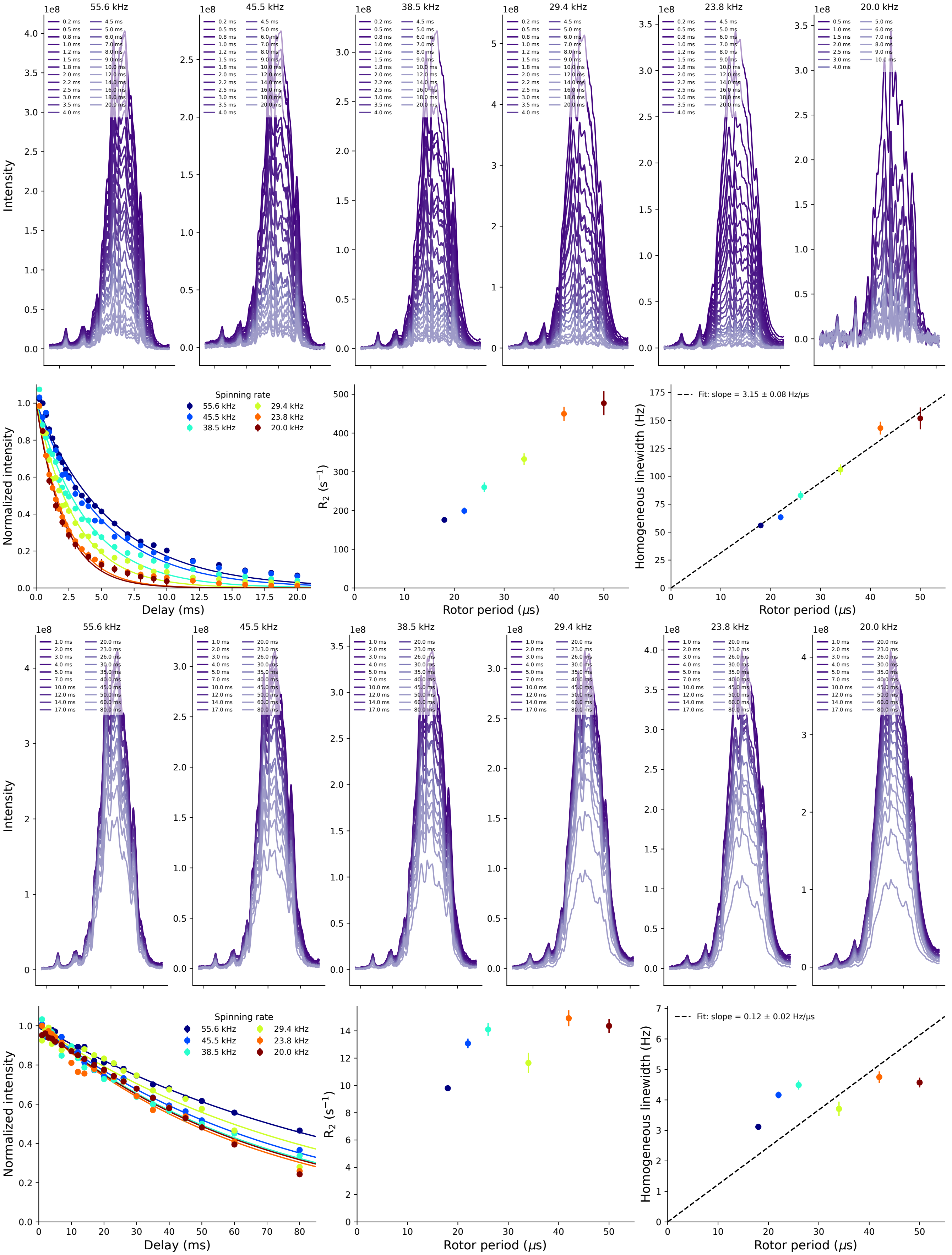


**Fig. S5. Relaxation-based measurement of homogeneous linewidths in deuterated MalDH:V168A.** As in Figure S3. Top panels are $^{1}$H $T_2'$, bottom are $^{15}$N $T_2'$.

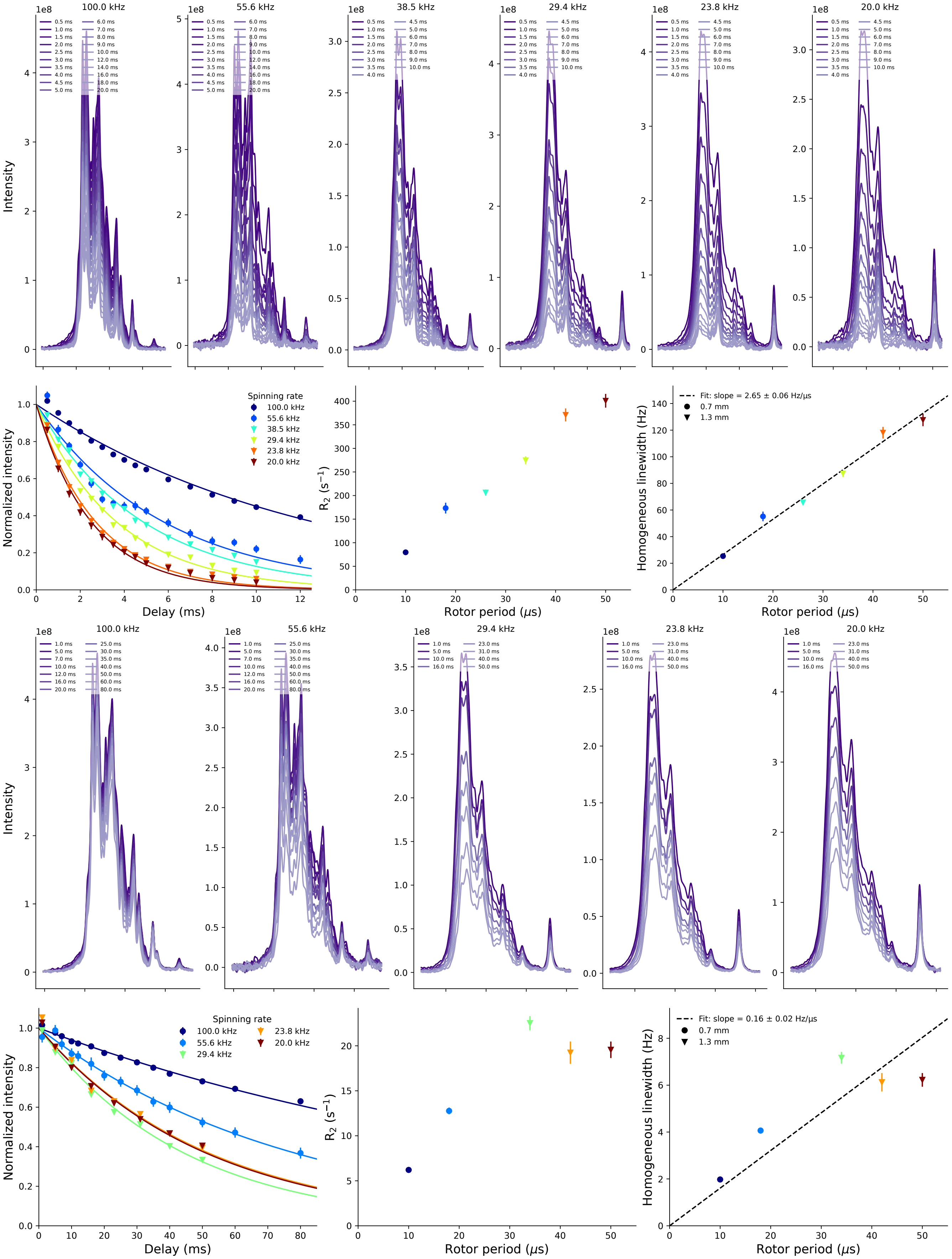



**Fig. S6. Relaxation-based measurement of homogeneous linewidths in deuterated ubiquitin.** As in Figure S3. Two rotors of 0.7 and 1.3 mm were measured. Top panels are $^{1}H$ $T_2'$, bottom are $^{15}N$ $T_2'$.

.

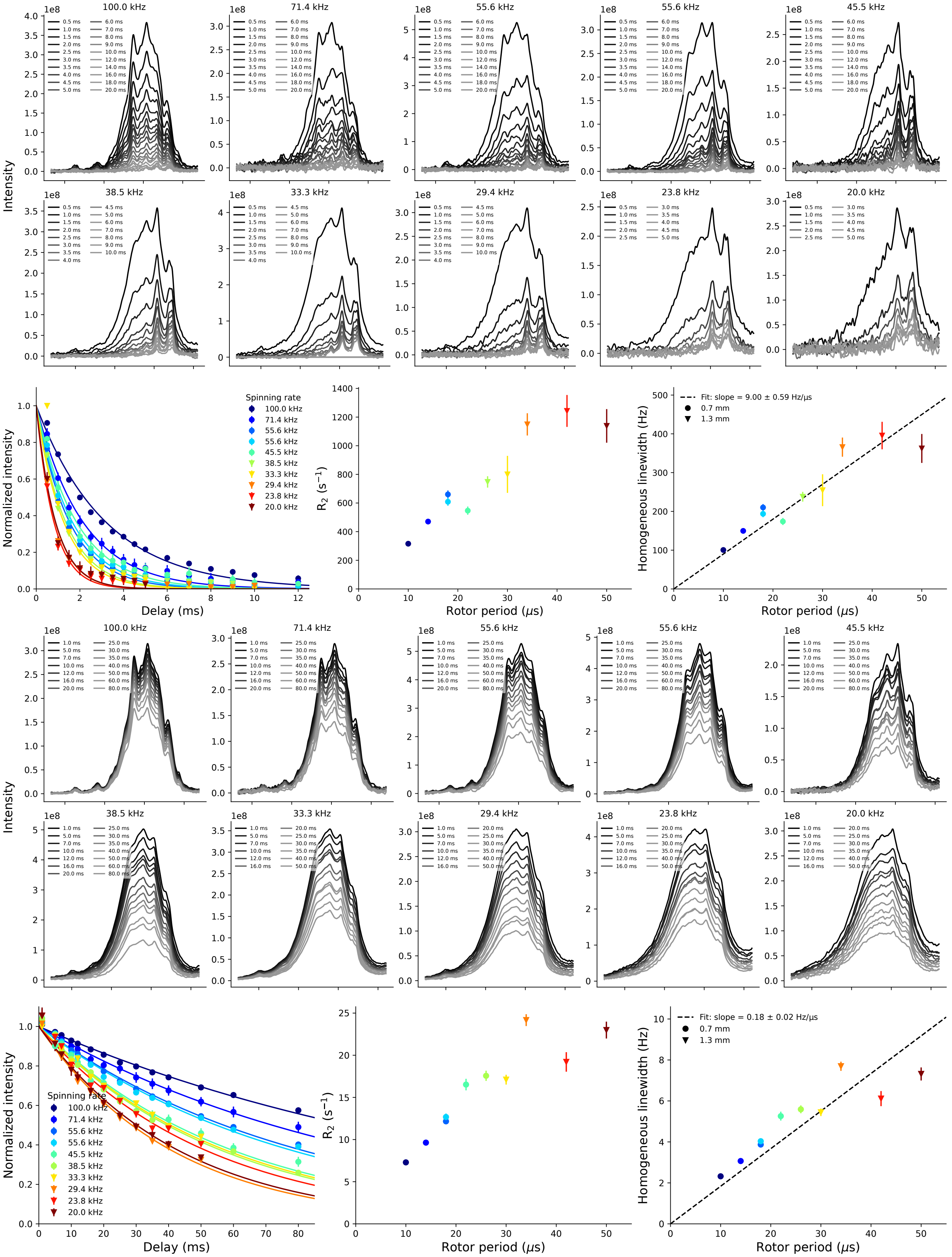



**Fig. S7. Relaxation-based measurement of homogeneous linewidths in protonated MalDH:R92A-H178A-T230A.** As in Figure S3. Two rotors of 0.7 and $1.3\,\mathrm{mm}$ were measured. Top panels are $^{1}$H $T_2'$, bottom are $^{15}$N $T_2'$.

.

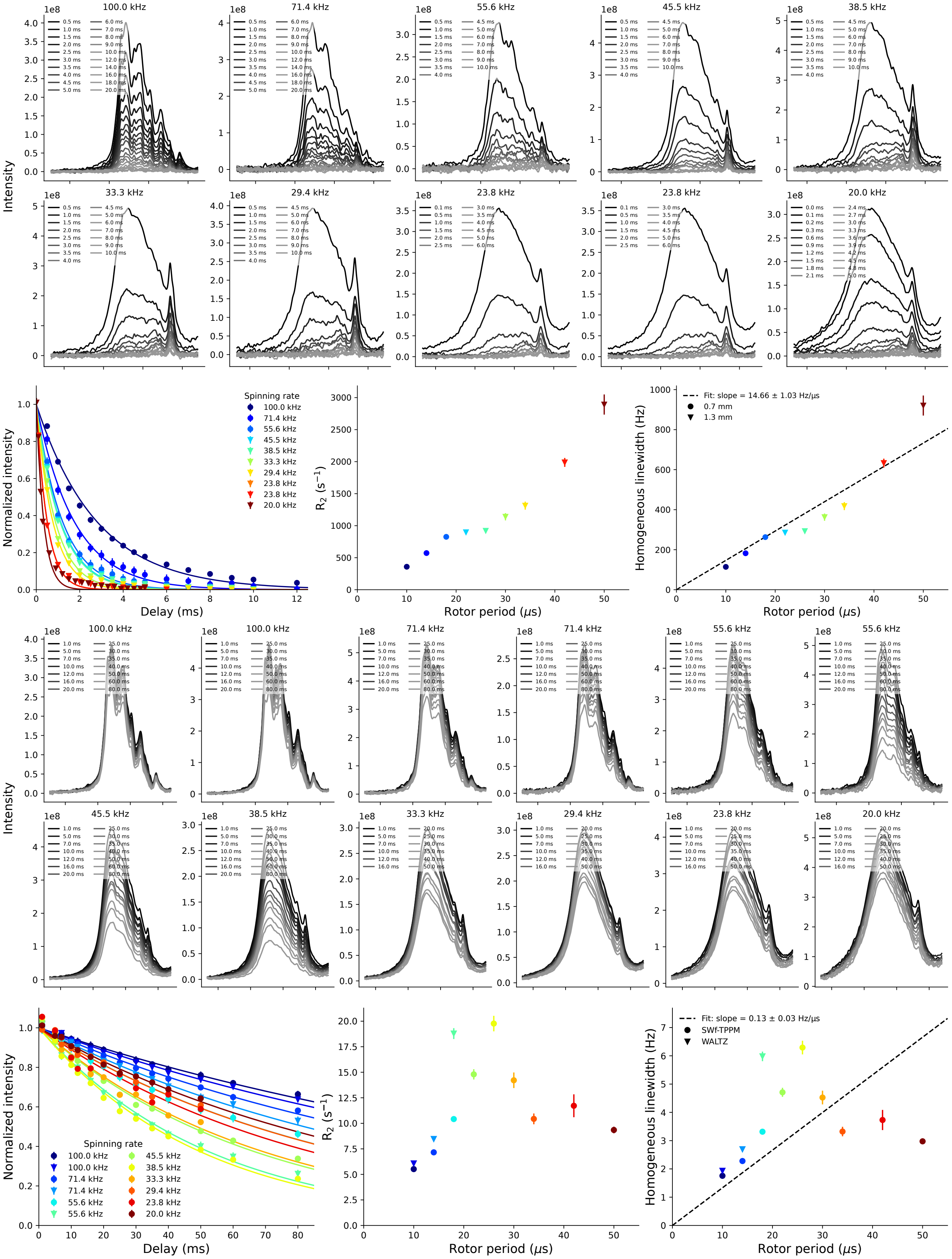


**Fig. S8. Relaxation-based measurement of homogeneous linewidths in protonated ubiquitin.** As in Figure S3. Two rotors of 0.7 and $1.3\,\mathrm{mm}$ were measured. Top panels are $^{1}$H $T_2'$, bottom are $^{15}$N $T_2'$. Effects of different proton decoupling schemes are shown for a few MAS frequencies.

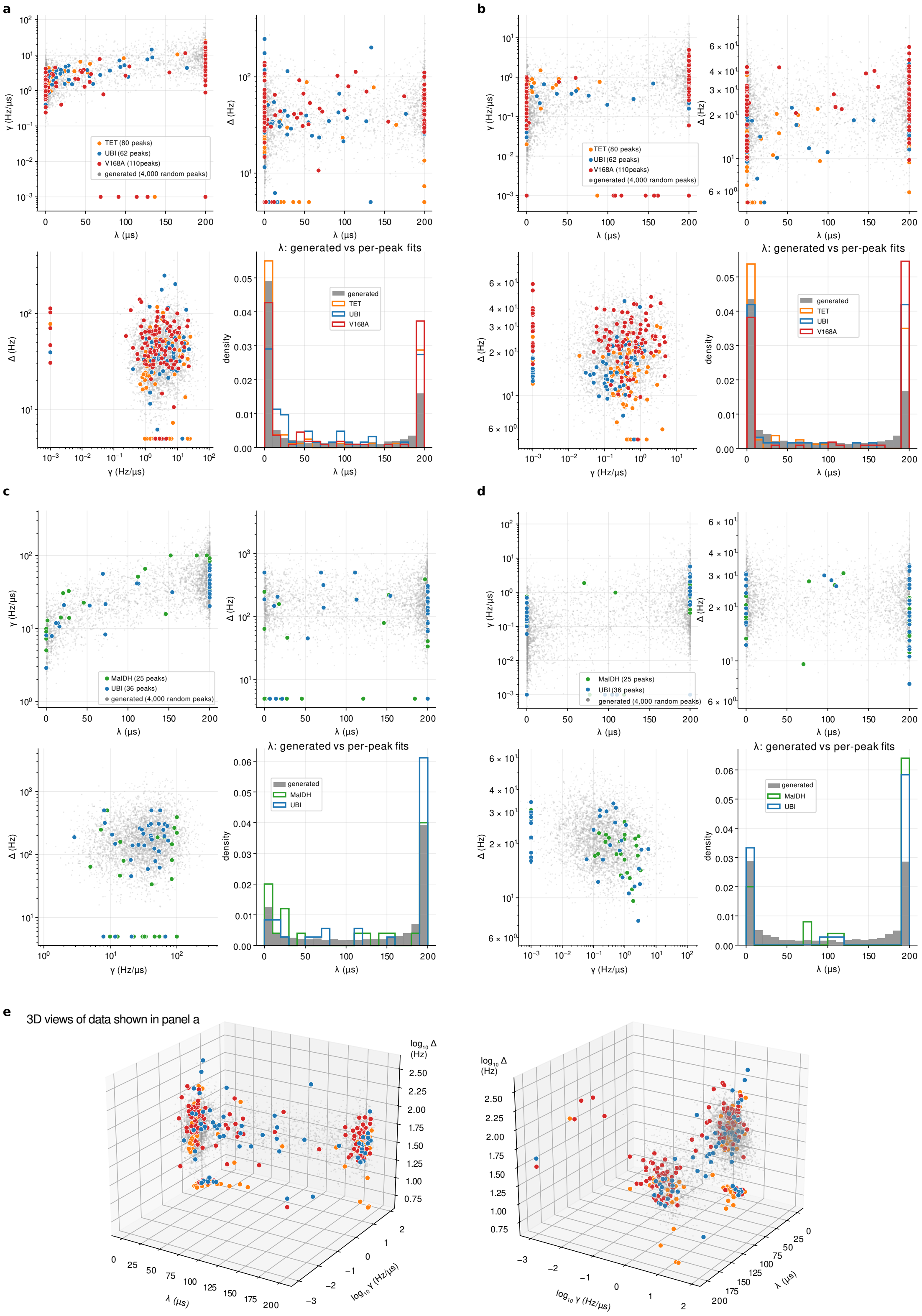


**Fig. S9. Sampling of parameters describing the MAS dependency of linewidths.** Parameters $\lambda$, $\gamma$ and $\Delta$ (Equation 1) obtained by fitting the MAS dependency of $\Delta^{tot}$ ($\tau_r = 18$–$50\,\mu s$) of each peak individually, for (a,b) deuterated (ubiquitin, 62 peaks; $\text{MalDH}_{\text{V168A}}$, 110 peaks; TET2, 80 peaks) and (c,d) protonated proteins (ubiquitin, 36 peaks; MalDH, 25 peaks); parameters for the $^{1}H$ (a,c) and $^{15}N$ (b,d) linewidths are shown. The colored histograms (lower right subpanels in a-d) show the values of $\lambda$ for the fits of individual $\Delta^{tot}(\tau_r)$ measurements for different proteins. The accumulation of $\lambda$ at 0 and $200\,\mu s$ likewise reflects the limits of the fit. Gray dots in all other subpanels show $40\,000$ draws from the six-dimensional joint distribution ($^{1}H$ and $^{15}N$ together; widening factor $k = 1.2$, $\Delta \geq 5$ Hz). (e) Same data as shown in (a), but in a 3D cube representation.

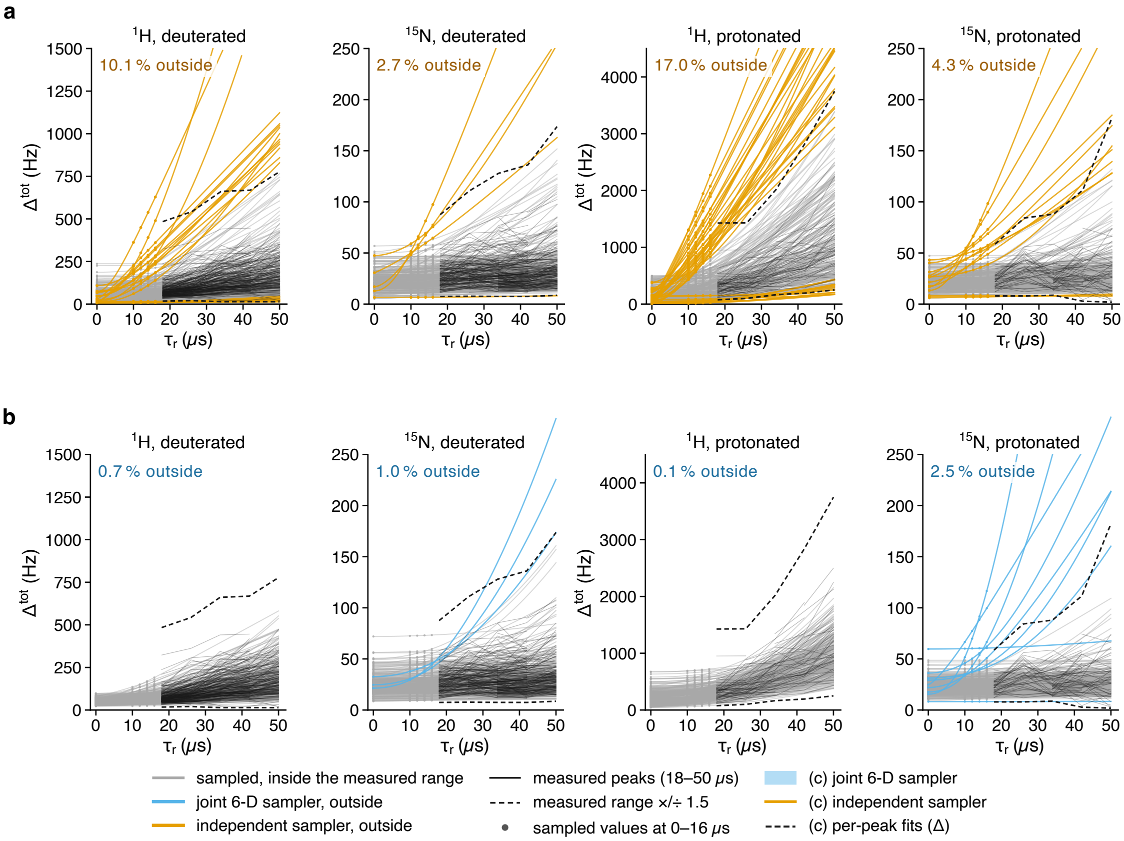


**Fig. S10. MAS-dependent linewidths $\Delta^{tot}(\tau_r)$ calculated from sampled parameters, using either the independent sampler of $\lambda$, $\gamma$ and $\Delta$ or the 6D sampler, both described in section S3.** (a) Curves calculated with Equation 1 with parameters $\lambda$, $\gamma$ and $\Delta$ (250 randomly chosen curves per panel), drawn from the independent sampler. Black thin lines: measured values of all peaks used for the fits at values of $\tau_r = 18$–$50\,\mu s$ (TET2 and MalDH excluded). Dashed lines delimit the experimentally observed range, defined arbitrarily as the smallest and largest measured $\Delta^{tot}$ at each $\tau_r$, divided and multiplied by 1.5. Curves that leave this range are highlighted in orange. The percentage indicated in each panel is the fraction of 40 000 drawn curves that leave this range at one or more of the measured $\tau_r$. The independent sampling produces many curves that are not observed experimentally, in particular for $^{1}H$. (b) Curves calculated from parameters drawn from the six-dimensional joint distribution (250 randomly chosen curves per panel), for $^{1}H$ and $^{15}N$ of deuterated and protonated samples. Curves that leave the observed range are highlighted in blue.

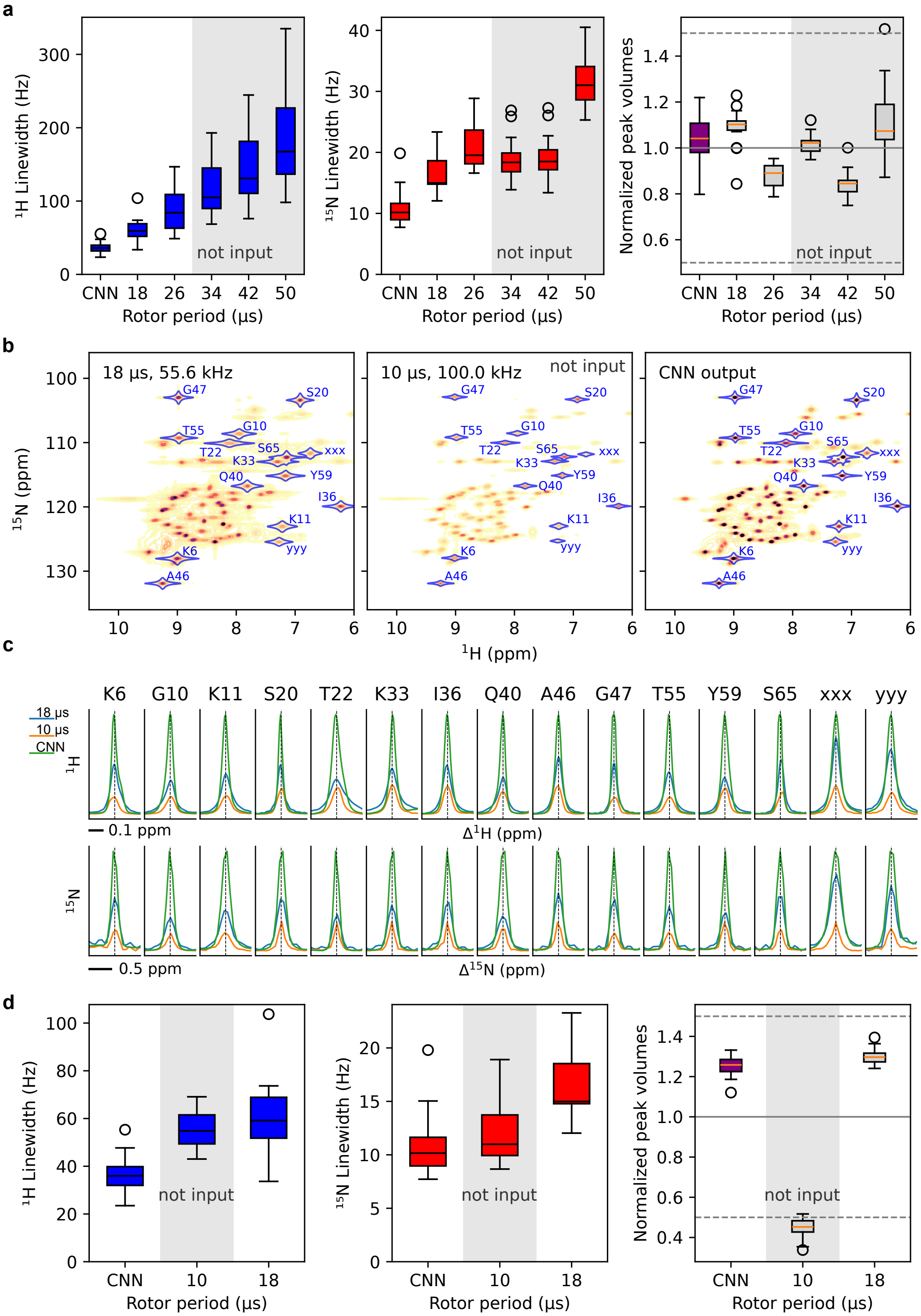



**Fig. S11. Application to deuterated ubiquitin.** (a) Distribution of the $^1H$ (blue, left), $^{15}N$ (red, center) linewidths, and peak volumes (right) through the series, including CNN output. Experimental spectra are shown in Figure 1, while the CNN output spectra is shown in panel b (right). (b) Experimental spectra at 55.6 kHz (fastest MAS input), 100 kHz (used as a reference comparison but not as an input to the network), and CNN output. (c) One dimensional $^1H$ and $^{15}N$ slices for the 15 peaks highlighted in panel b. (a) Distribution of the $^1H$ (blue, left), $^{15}N$ (red, center) linewidths, and peak volumes (right) of spectra from panel b.

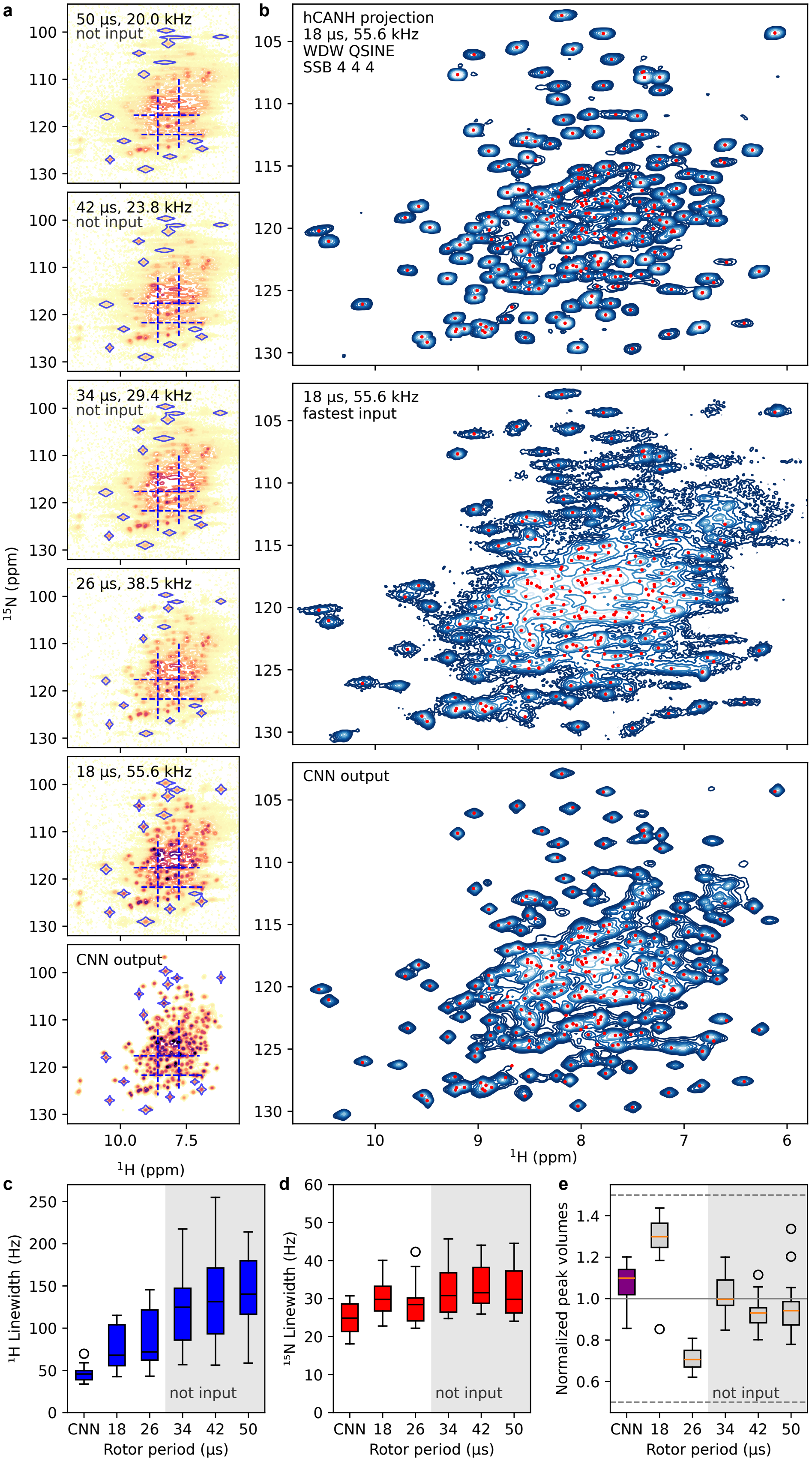


**Fig. S12. Application to deuterated MalDH:V168A.** (a) Experimental spectra, including inputs at 38.5 and 55.6 kHz, and CNN output. (b) Top: $^{1}H$-$^{15}N$ projection of three-dimensional hCANH spectrum with QSINE window function (SSB = 4) in all the dimension and automatic peak detection. Middle: fastest CNN input overlayed with peak locations from the 3D hCANH spectrum. Bottom: CNN output overlayed with peak locations from the 3D hCANH spectrum. Intensity are not comparable and have been internally scaled. Peaks that are only visible in the CNN output are not arising from backbone amides and are therefore missing in the hCANH (e.g. Trp side-chains). Note that the temperature in the 3D hCANH was slightly different than in the 2D spectra, which explains the slight shifts of some peaks, including well-resolved peaks. (c-d) Distribution of the $^{1}H$ (c) and $^{15}N$ (d) linewidths through the series. (e) Distribution of the peak volumes through the series.

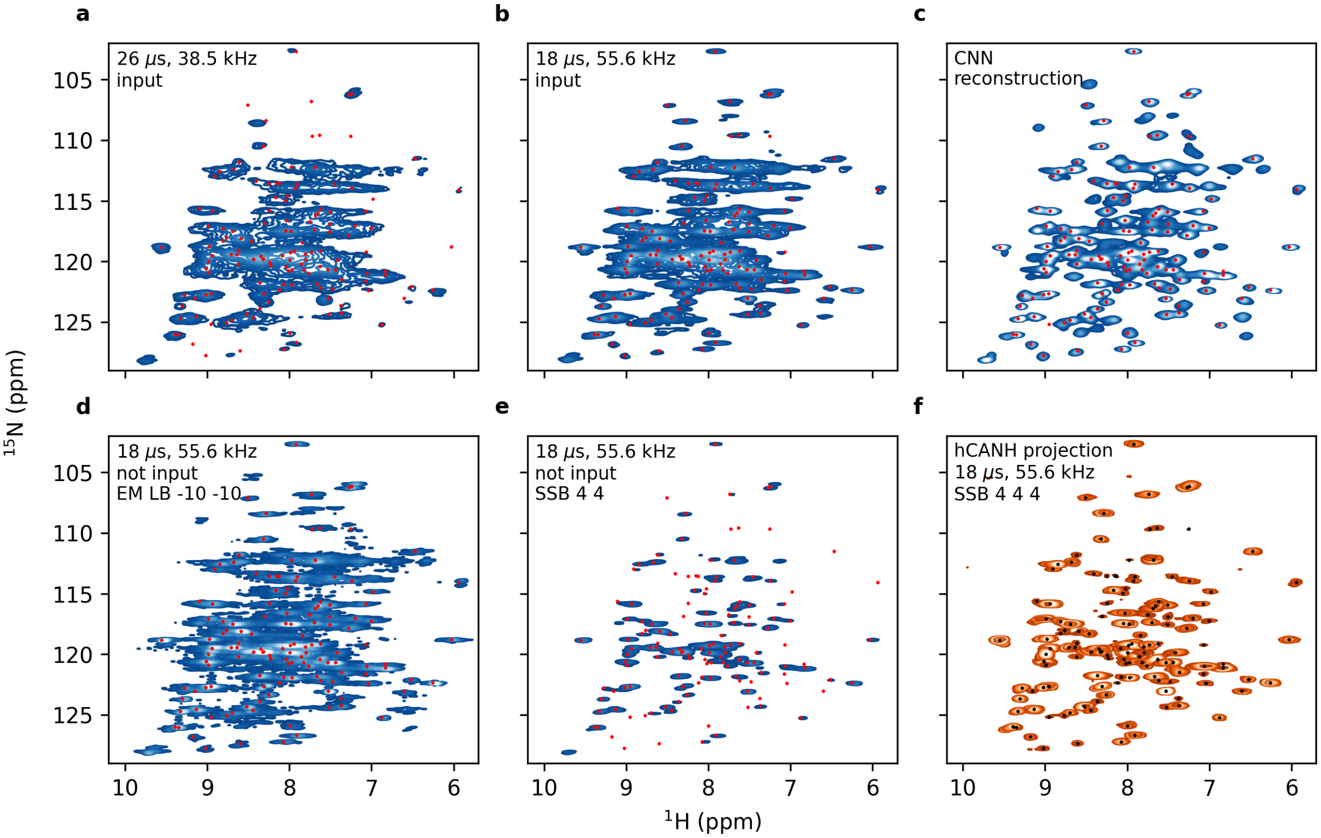



**Fig. S13. Application to deuterated SodM.** (a-b) Experimental input spectra. (c) CNN reconstruction. (d) 55.6 kHz input processed with resolution-enhancing exponential apodization function (EM with $-10$ Hz linebroadening in both dimensions). (e) 55.6 kHz input processed with resolution-enhancing squared sine apodization function (QSINE with SSB 4 in both dimensions). (f) hCANH (at 55.6 kHz) projection processed with resolution-enhancing squared sine apodization function (QSINE with SSB 4 in all dimensions). (a-e) are plotted with the same contour levels. As (f) is a projection of a 3D spectrum, it had to be plotted with different contour levels. Markers (red/black) indicate peaks picked from the 3D hCANH spectrum. Zoomed-in views of (b), (c), and (f) are shown in Figure 4.

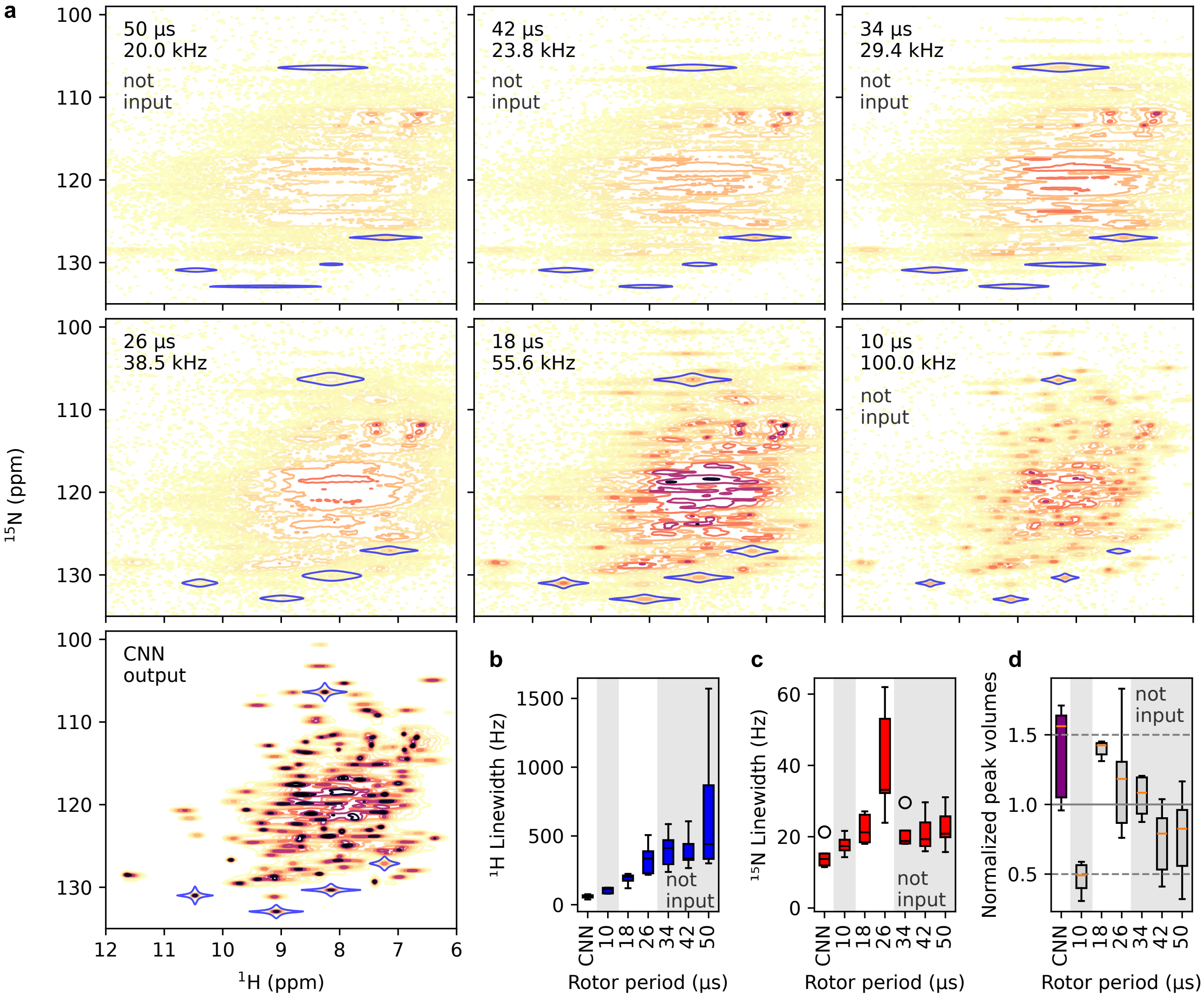


**Fig. S14. Application to protonated MalDH:R92A-H178A-T230A.** (a) Experimental spectra (including inputs used for reconstruction), along with a 100 kHz spectrum (provided as a comparison), and the CNN output. See Figure 5 for the analysis focused on the crowded region. (b-c) Distribution of the $^{1}H$ (b, blue) and $^{15}N$ (c, red) linewidths through the series. (d) Distribution of the peak volumes through the series.

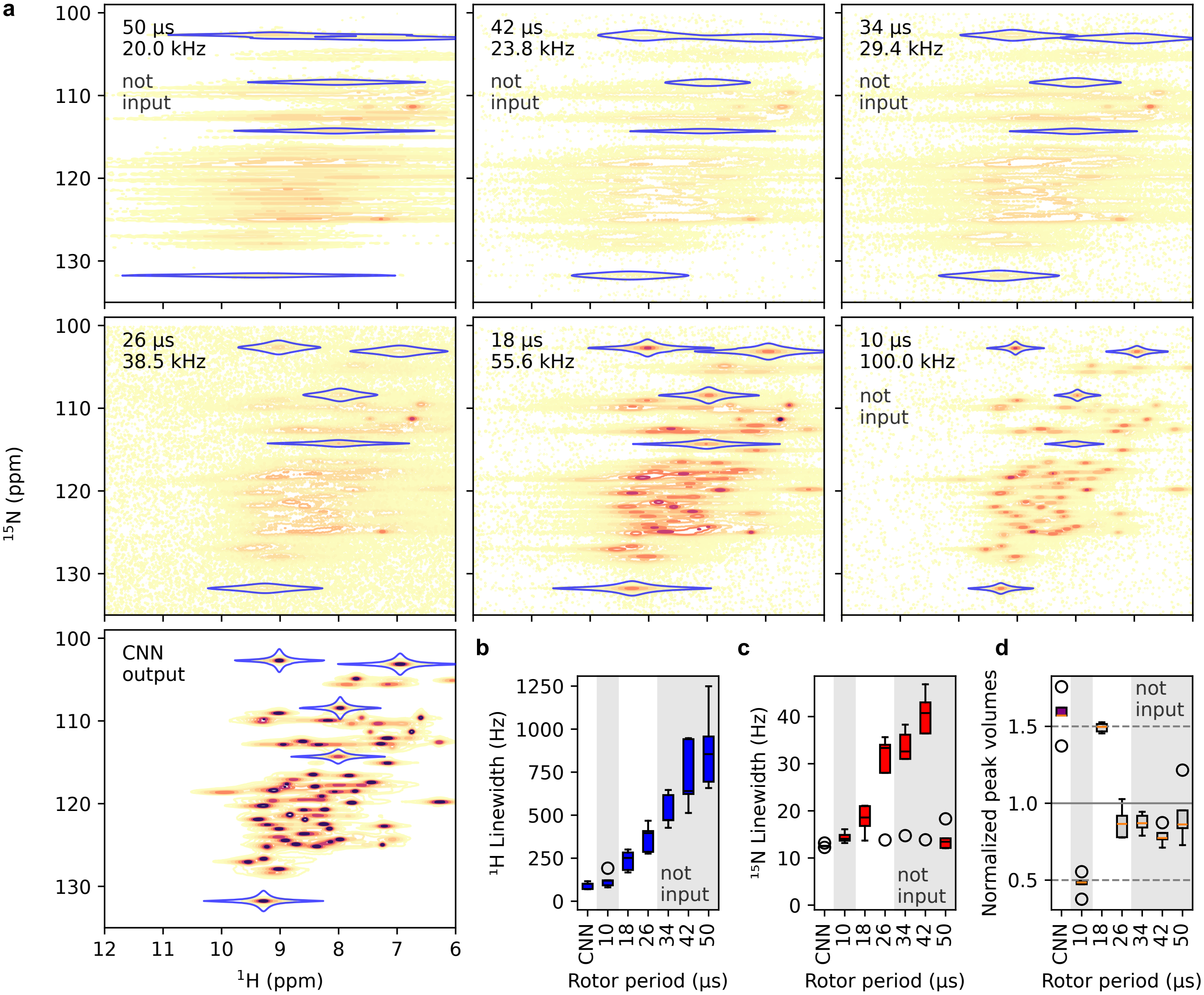



**Fig. S15. Application to protonated ubiquitin.** (a) Experimental spectra (including inputs used for reconstruction), along with a 100 kHz spectrum (provided as a comparison), and the CNN output. See Figure S16 for the 1D slices of all assigned peaks. (b-c) Distribution of the $^{1}H$ (b, blue) and $^{15}N$ (c, red) linewidths through the series. (d) Distribution of the peak volumes through the series.

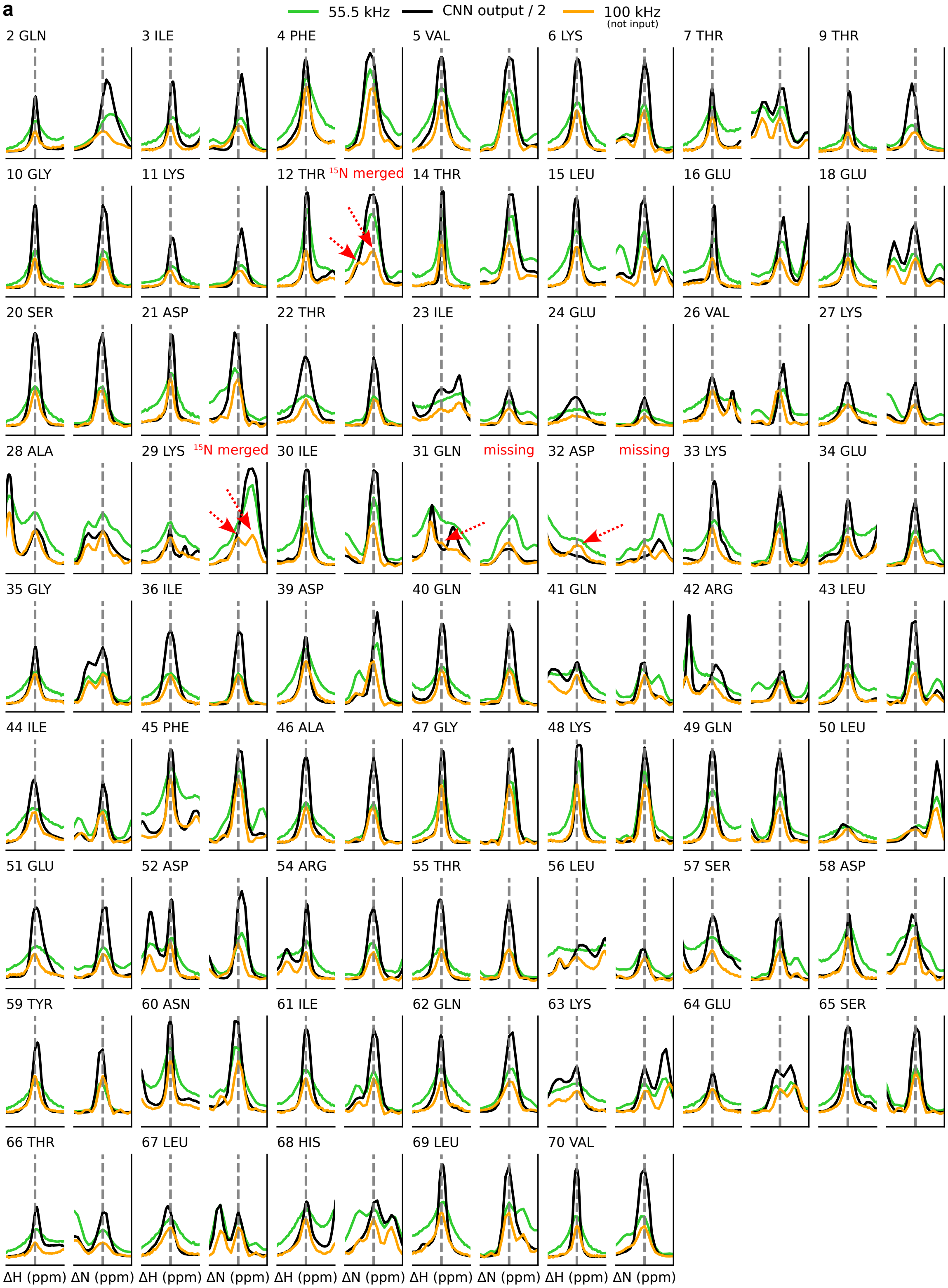


**Fig. S16. Single peak-level evaluation of protonated ubiquitin at 20-55.6 kHz MAS.** (a) 1D slices of all the assigned peaks in protonated spectra of ubiquitin. The fastest MAS input (55.6 kHz, green), 100 kHz comparison (yellow) and CNN output (black, intensities divided by 2) are shown. Missing peaks for GLN31 and ASP32 are highlighted in red, as well as peaks that are merged in the $^{15}N$ dimension.

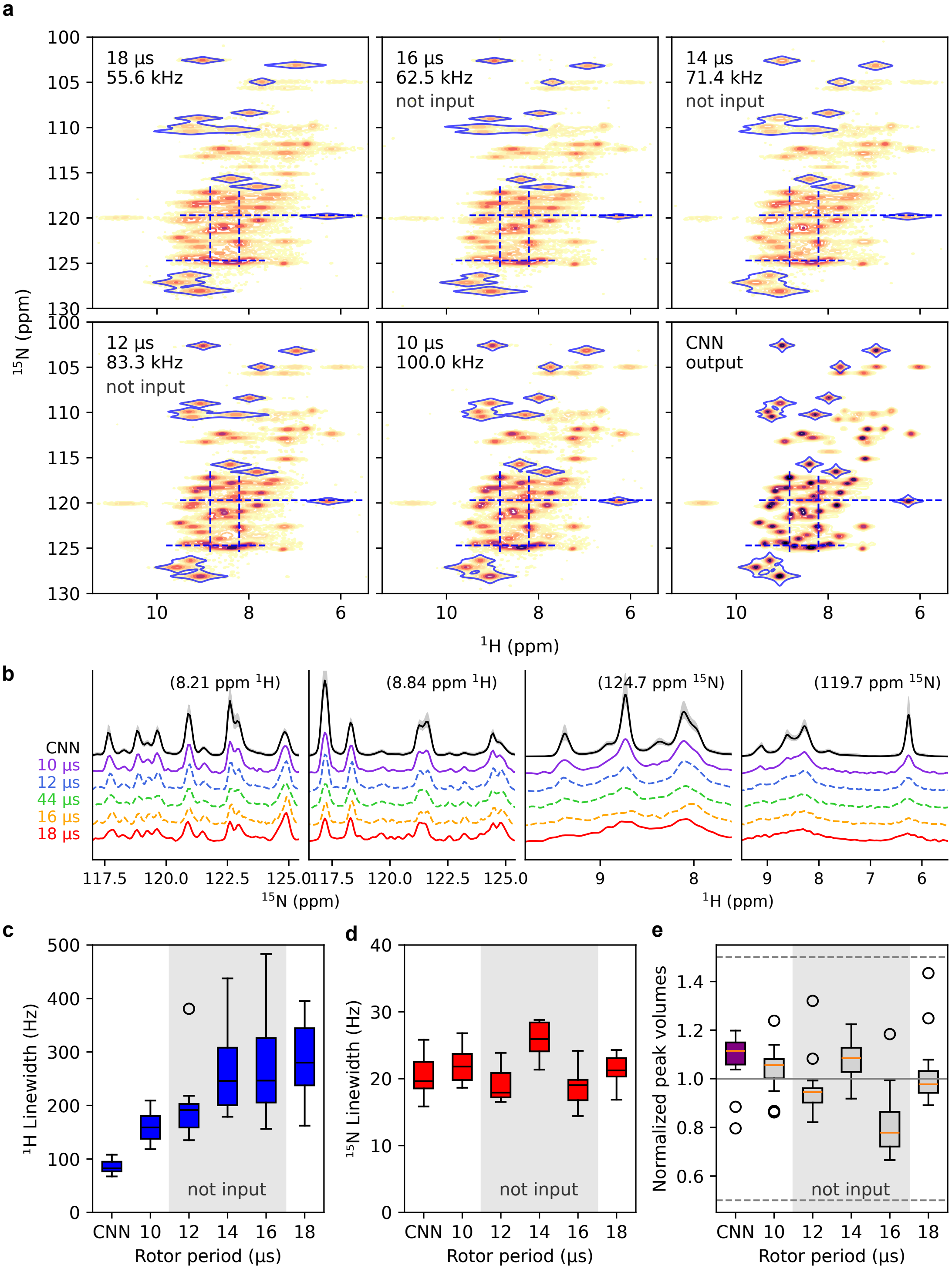


**Fig. S17. Application to protonated ubiquitin at 55.6-100 kHz MAS.** (a) $^{1}H$-$^{15}N$ CP spectra of protonated ubiquitin crystals at 55.6, 62.5, 71.4, 83.3 and 100 kHz MAS (the slowest and fastest spinning spectra were used as inputs) and the CNN output. Spectra intensity are normalized by the experimental time. Intensity of the CNN output is scaled by the longest experimental acquisition time. Contour levels are plotted identically through the series. Volumes and linewidths were extracted for peaks highlighted in blue. (b) $^{1}H$ and $^{15}N$ one-dimensional traces corresponding to the blue dashed slices from panel a. (c,d) Distribution of the $^{1}H$ (c, blue) and $^{15}N$ (d, red) linewidths through the series. (e) Distribution of the peak volumes through the series.

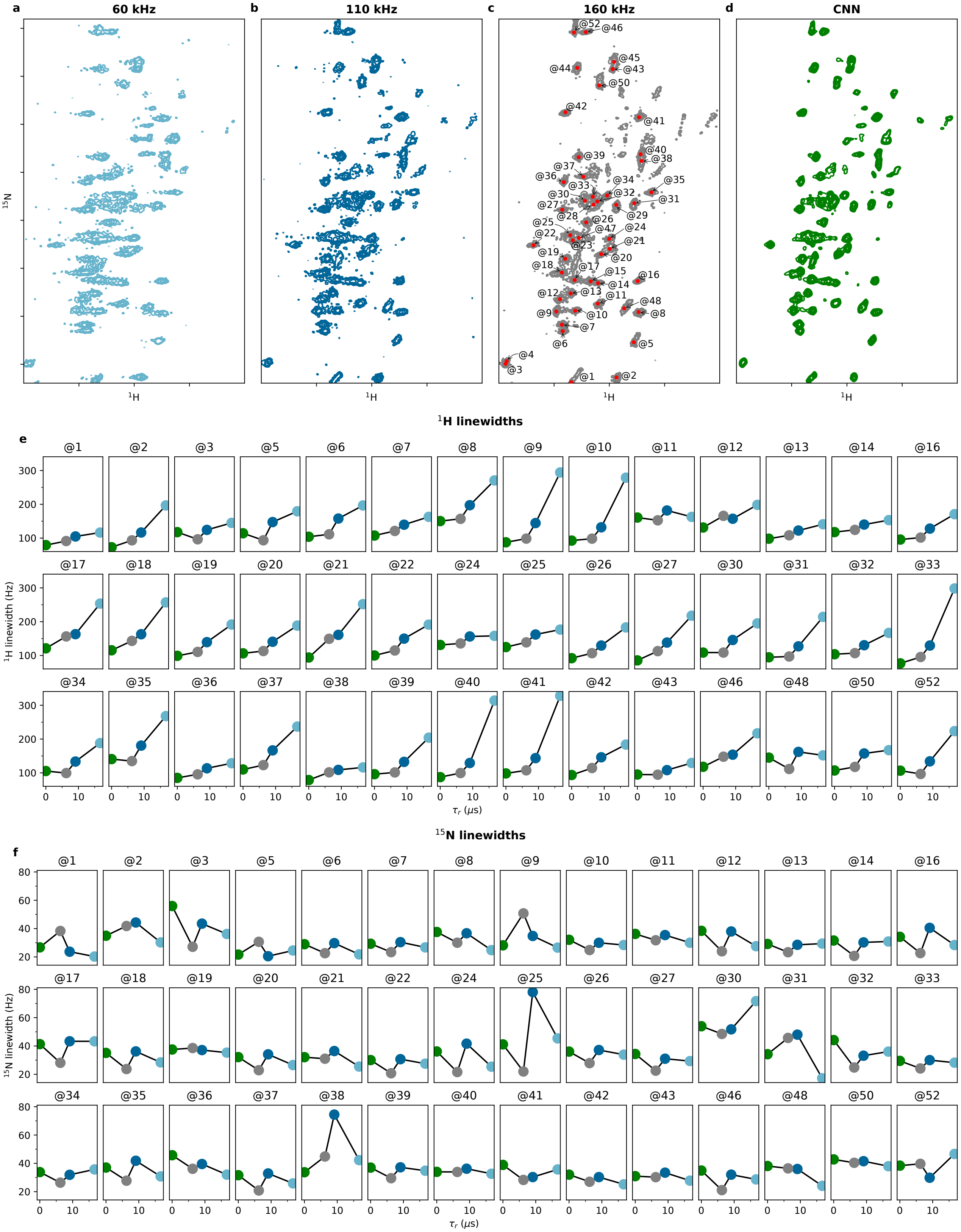



**Fig. S18. Application to protonated GB1 at 60-160 kHz MAS.** (a-d) $^{1}H$-$^{15}N$ CP spectra of protonated GB1 crystals at 60, 110, and 160 kHz MAS and the CNN output (the 60 and 110 kHz spectra were used as inputs). Peaks picked from the 160 kHz spectrum are shown in red with arbitrary peak labels. (e) $^{1}H$ linewidths as a function of rotation period, determined from the four spectra (a-d) above, for all peaks marked in panel c. (f) $^{15}N$ linewidths as a function of rotation period, determined from the four spectra (a-d) above, for all peaks marked in panel c. (f)

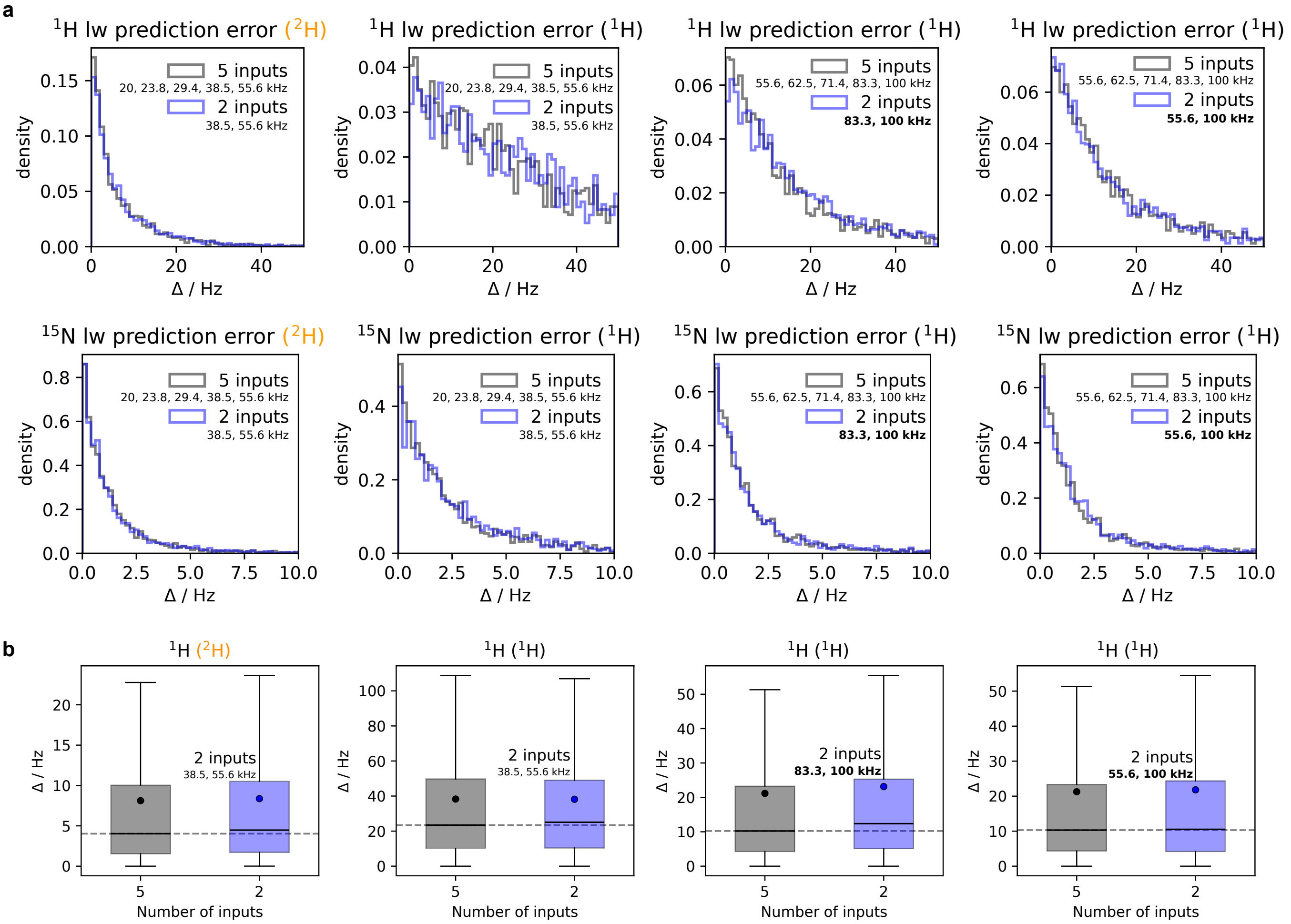


**Fig. S19. Linewidth prediction error as a function of the number of input spectra.** (a) Density histogram of the deviations in fitted $^1H$ and $^{15}N$ linewidths between target and predicted spectra. $^2H$ and $^1H$ in brackets indicate deuterated and protonated proteins, respectively. (b) Boxplot of the deviations from panel a. The box extends from the first to the third quartile. A line is reported for the median. Whiskers extend to the farthest deviations within 1.5 times the inter-quartile range. The mean is reported as a colored circle.

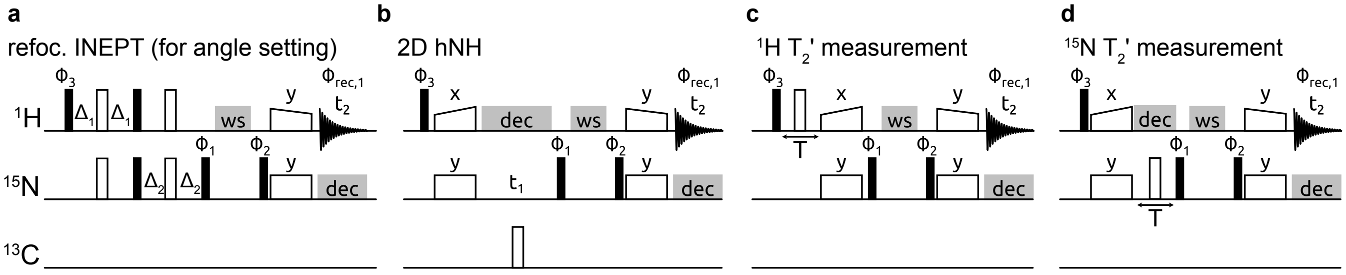


**Fig. S20. Pulse sequences used in this study.** In all cases, filled and open narrow rectangles denote $90^\circ$ and $180^\circ$ pulses, respectively, while wide open symbols denote cross-polarisation elements, applied as a linear or tangential ramp on the $^1H$ channel (see table S6). The water suppression ("ws") element consists of an array of pulses with "pseudo-random" phase settings, applied with a constant field strength of circa 10 to 18 kHz for typically 100 ms. Decoupling and CP settings are reported in table S6. (a) Experiment to set the magic angle. A series of 1D spectra is recorded in which the delay $\Delta_1$ is kept constant at 2.5 ms, while $\Delta_2$ is varied. A zero-crossing is expected at $\Delta_2$=5.4 ms. See Methods section for details. (b) Experiment to record 2D H-N correlation spectra. (c, d) Experiments to measure the $^1H$ $T_2'$ coherence decay (c) and the $^{15}N$ $T_2'$ decay, respectively.
